# An AI Connector for Skyline Using the Model Context Protocol

**DOI:** 10.64898/2026.11.26.769389

**Authors:** Brendan X. MacLean, Nicholas Shulman, Michael J. MacCoss

## Abstract

We present an AI Connector for Skyline that enables large language model (LLM) applications to interact with running Skyline instances through the Model Context Protocol (MCP). Rather than embedding AI functionality directly into the Skyline user interface, which would require managing LLM API costs and locking users into a single provider, the AI Connector exposes Skyline capabilities as MCP tools that users reach through AI client applications they already subscribe to, such as Claude Desktop, OpenAI Codex, VS Code Copilot, and others. The Skyline MCP Server provides 66 tools spanning document queries, report generation with filtering and pivoting, target import, command execution with undo support, graph visualization, a generalized interface for operating Skyline forms and menus, and access to tutorial and command-line documentation. Distributed through the Skyline Tool Store, the AI Connector installs the server and registers it with detected AI clients in a single step. The server connects to Skyline through a JSON-RPC interface on named pipes, supports multiple simultaneous Skyline instances, and remains operational as instances start and stop. The same JSON-RPC interface serves conventional Skyline External Tools and is already used by published Tool Store tools. Skyline and the AI Connector are freely available at https://skyline.ms.

## Introduction

The rapid adoption of large language models (LLMs) has created demand for AI-assisted workflows in scientific software. The prevailing approach for client-side GUI software embeds a chat interface directly into the application, requiring developers to either resell LLM API access or require users to obtain API keys, which adds cost, complexity, and provider lock-in. For academic software projects with limited resources and no licensing fee structure, this approach is particularly challenging. Users who already subscribe to AI providers with capable client applications, such as Claude Code, OpenAI Codex, or VS Code with Copilot, gain little from a second, embedded chat experience inside their scientific tool.

Our solution for providing AI support to Skyline users leverages these existing and rapidly improving AI client applications. Rather than bringing an LLM into Skyline, we bring Skyline to the LLM applications and subscriptions users already have. The Model Context Protocol (MCP)^1^ is an open standard that defines how AI client applications discover and invoke tools provided by external servers. By implementing an MCP server that connects to Skyline, we enable users with an MCP-compatible AI client to work with Skyline data and functionality through natural language, without adding new UI to Skyline, managing API billing, or choosing a single LLM provider. A single MCP implementation serves every compatible client, present and future.

Skyline^2^ is widely used for targeted and quantitative mass spectrometry, with over 25,000 registered users. Its External Tool framework^3^ provides a mechanism for third-party extensions distributed through a web-based Tool Store with 22 tools published and tens of thousands of downloads. The AI Connector uses this established distribution channel, making AI integration accessible to Skyline users through point-and-click UI inside Skyline itself.

### Experimental Procedures

#### Architecture

The running system consists of three processes (Figure 1). Each Skyline instance hosts a JSON-RPC 2.0 server on a Windows named pipe, exposing operations through a 68-method service contract. The Skyline MCP Server, a separate .NET process launched by the AI client application via the standard MCP stdio transport, translates MCP tool calls into JSON-RPC requests on the named pipe and can connect to any number of Skyline instances. A connector UI, implemented as a Skyline External Tool, handles connection lifecycle management, installation, and AI client registration. Together, the server and the connector UI make up the AI Connector package.

**Figure 1.**
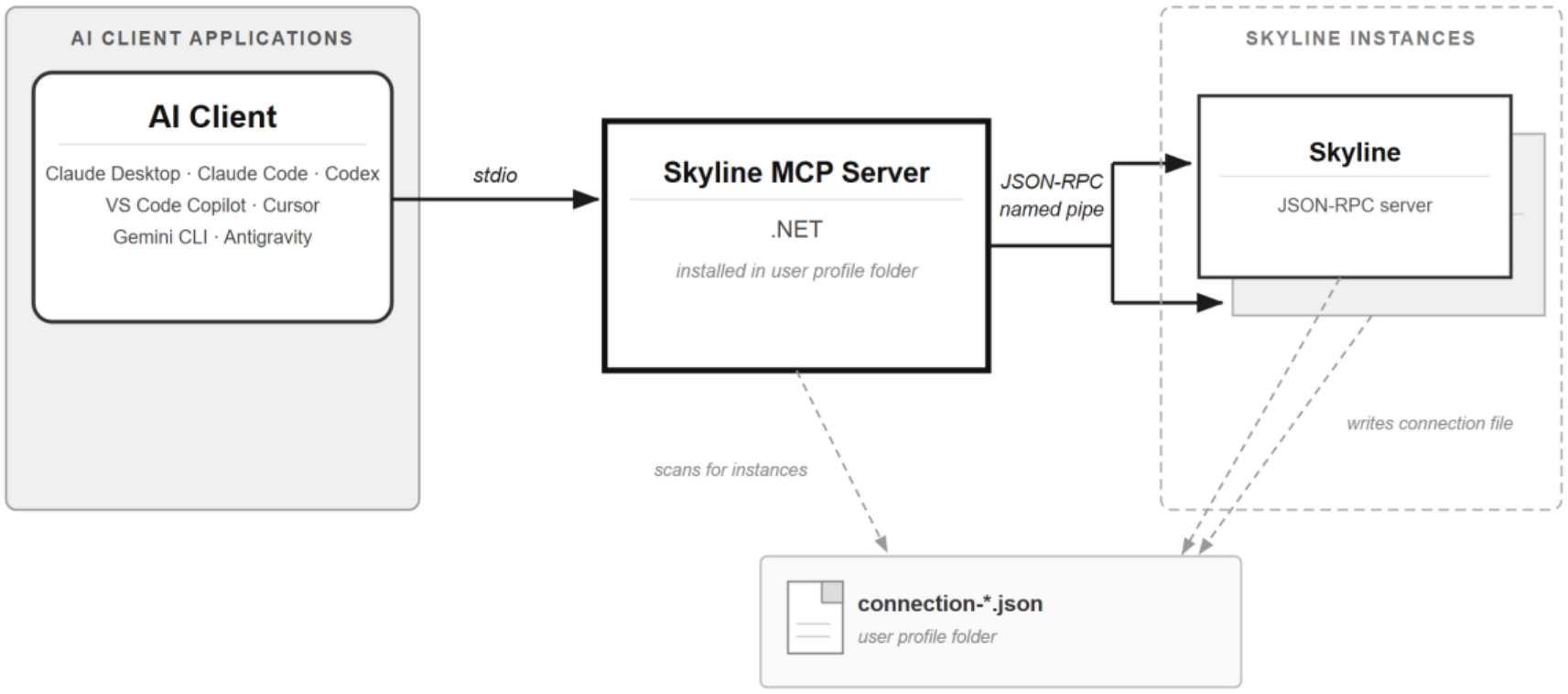
Architecture of the Skyline AI Connector. The AI client application launches the MCP server via the stdio transport. The MCP server discovers running Skyline instances through connection files written to a folder in the user’s profile directory and communicates with each instance over a JSON-RPC 2.0 interface on a Windows named pipe. Skyline sessions may start and stop independently of the MCP server.

Skyline writes a connection file to a dedicated folder in the user’s profile directory, either at Skyline startup or when the connector UI is launched, as the user chooses in the connector UI. The connection file contains the pipe name and Skyline process identifier. The MCP server discovers available Skyline instances by scanning these files, enabling it to connect to multiple instances and to report gracefully when no instances are running. Connection files are cleaned up automatically when Skyline exits or when stale files from dead processes are detected.

This architecture decouples the MCP server lifecycle from Skyline. The AI client launches the MCP server once; Skyline sessions may start and stop independently. The server establishes a fresh pipe connection on each request, making it resilient to Skyline restarts without requiring reconnection logic in the AI client. Because a single Tool Store package serves users of both Skyline and Skyline-daily releases, the MCP server also reads the service contract of the Skyline instance it is connected to and advertises only the tools that instance supports, notifying the AI client when the target instance changes.

#### Capabilities

The MCP server exposes 66 tools, which fall into nine functional groups (Supporting Information, Table S1):

- **Document and navigation**: query document status, path, and version; get and set the selected element and replicate; enumerate document tree locations; create, save, and switch the user-interface mode of documents
- **Settings**: enumerate Skyline settings lists (enzymes, modifications, reports, and others), add items to them, and select which items are active in the document; export document and default settings as XML
- **Reports and data export**: run named reports or construct ad hoc reports from column lists with filtering, sorting, and pivoting; browse available report columns organized by entity type
- **Target import**: import FASTA sequences, transition lists, small molecule targets, and annotations
- **Command execution**: run any Skyline command-line operation with full undo support, with access to command-line documentation organized by section; inspect and navigate the document undo/redo stack
- **User interface**: a generalized accessibility interface allowing the LLM to enumerate open forms and their controls as text and then operate them as a user would: click menu items and buttons, fill form fields, type text and send keystrokes, paste into grids, dismiss dialogs (including native file and message dialogs), and resize windows
- **Visualization**: capture chromatograms, peak area charts, and other graph types as images; retrieve underlying graph data; zoom and click graphs in data coordinates; capture any open form as an image
- **Tutorials**: browse and retrieve Skyline tutorial content and images, enabling AI-guided walkthroughs of Skyline functionality
- **Instance management**: list installed Skyline versions and connected instances, switch between them, and enable diagnostic logging

Ad hoc report construction deserves particular note. An LLM can browse available columns organized by entity type (Protein/List, Peptide/Molecule, Precursor, Transition, and their results), compose a report definition specifying selected columns, filters, sort order, and pivot grouping, and retrieve the results, all through natural language interaction with the user. Such a report is returned directly and need not be saved. When the user wants a persistent report definition, the LLM can save it to the user’s report list in Skyline settings, where it is available for every document on that computer, or, through the Document Settings dialog, add it to the document’s own report list, which is saved and shared with the document. This gives users access to Skyline’s full reporting capabilities without requiring them to learn the report editor interface. Combined with the ability to retrieve raw data from any Skyline graph, this creates a powerful path for constructing informative, publication-ready figures using LLM-assisted R and Python scripting, or interactive web visualizations.

The user-interface group is the largest. Rather than providing a purpose-built tool for each Skyline dialog, the MCP server exposes forms and controls generically. Each control reports the actions it supports, so a new action added in Skyline becomes available to the LLM without a new release of the MCP server. This allows an LLM to carry out any task a Skyline user can perform through the Skyline user interface, including tasks that have no command-line equivalent.

#### Installation and Distribution

The AI Connector is packaged as a Skyline External Tool and distributed through the Skyline Tool Store (Figure 2). When launched from the Skyline Tools menu, the connector UI detects installed AI client applications (currently Claude Desktop, Claude Code, OpenAI Codex, Gemini CLI, Antigravity, VS Code Copilot, and Cursor) and presents checkboxes for registering the MCP server with each. Registration writes the appropriate configuration into each client’s settings file or invokes the client’s own command-line registration where the client provides one. The AI Connector also instructs Skyline to write the connection file the MCP server uses to connect to the named pipe of the current Skyline process. An auto-connect option causes Skyline to write the connection file automatically at startup, eliminating the need to launch the connector UI manually to make future connections.

**Figure 2.**
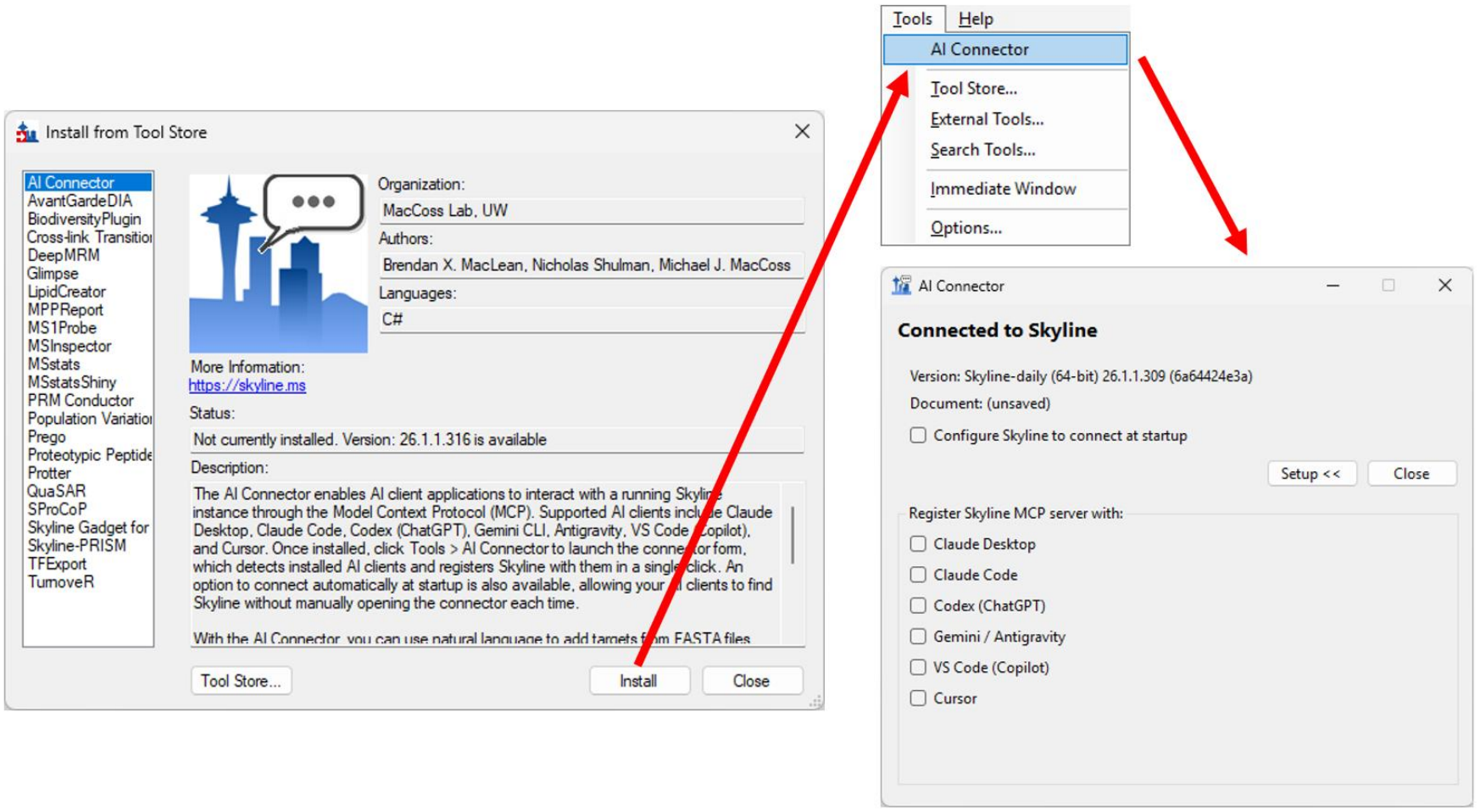
Installing and launching the AI Connector. Left: the AI Connector entry in the Skyline Tool Store install dialog, reached from the Tools menu. Right: the connector form, also launched from the Tools menu, reporting the connected Skyline instance and presenting a checkbox for each detected AI client application.

This distribution model leverages an installation mechanism already familiar to Skyline users and hides the complexity of MCP server installation. Skyline users already install extensions through the Tool Store. The connector UI allows them to choose an AI client they have already installed with a checkbox. They may never have to look at the AI client settings where the connector UI registers the MCP server.

## Results and Discussion

To evaluate whether the tool set is sufficient for real Skyline work, we drove twelve of the published Skyline tutorials end to end through the MCP server with an LLM client. Every step a user would perform with the mouse and keyboard, from importing targets and raw data through adjusting settings, inspecting graphs, and editing peak boundaries, was performed instead through MCP tool calls, and each step the tools could not perform was treated as a gap to be fixed. These walkthroughs covered method editing and refinement, peak picking, collision energy optimization, custom reports, iRT calibration, the spectral library explorer, absolute and existing quantification, small molecule workflows, and the audit log. Two further tutorials, DIA-to-SRM and DIA analysis with FragPipe, run as automated tests driven entirely through the same JSON-RPC interface, and more than twenty functional tests exercise that interface in Skyline’s nightly test suite. We have also begun using the Skyline MCP Server in our own development, both to discuss new features with an LLM coding agent and to leave an agent running unattended to produce a visual presentation of a new feature, with Skyline forms and graphs, and its documentation.

The JSON-RPC interface is not limited to the MCP server. Any External Tool can connect to the running Skyline over the same named pipe, either by referencing the client library distributed with Skyline or by compiling four source files into a tool built on a current .NET runtime. Skyline-PRISM,^4^ a normalization and batch-correction tool in the Tool Store, launches from the Tools menu and drives the open document over this interface, and a protein-sorting tool distributed with Skyline uses the interface to reorder elements in the document. These tools read and modify the open document directly rather than exchanging files with Skyline through exported reports and the command line.

The connector UI registers the MCP server with seven AI client applications from four vendors, and users choose among them based on their existing subscriptions rather than any decision made by the Skyline team. Supporting an additional client requires a change only to the client-registration logic of the connector UI; the MCP server, and the Skyline interface behind it, are unaffected. The AI Connector has already been downloaded 1,743 times from the Skyline Tool Store.

### Use Case 1: Chromatogram Slides for Two Peptides Across Replicates

A common request in a proteomics laboratory is a figure showing the chromatograms of a peptide of interest in every sample. To test this use case, we opened a Skyline document containing the first batch of superior and middle temporal gyrus samples from a quantitative proteomics data set on Alzheimer’s disease^5^ (ProteomeXchange PXD034525) and asked Claude Code for two slides, one for a Tau peptide and one for an amyloid precursor protein (A4) peptide, each showing the chromatograms of all 16 replicates (Box 1).

**Box 1. The complete prompt for Use Case 1**.

*“In the active Skyline document are the processed results from the first batch of data from the superior and middle temporal gyri described in https://doi.org/10.1038/s41597-023-02057-7. The dataset is PXD034525. I would like a set of powerpoint slides that display all of the XIC images from the 16 replicates (4 × 4 on the slide) for the peptide R.SGYSSPGSPGTPGSR.S [512, 526] from Tau and another slide with the peptide XIC images from K.LVFFAEDVGSNK.G [688, 699] from A4.”*

Through the Skyline MCP Server, the LLM found both peptides in the document by requesting reports it composed for the purpose, listing proteins, peptides, and their sequence positions; these reports were returned directly and not saved as reports in Skyline. For each peptide and replicate the LLM then selected the peptide, made the replicate active, and exported the Skyline chromatogram graph as an image. Similar report requests provided the precursor and fragment m/z values and the apex retention time of each peptide in each replicate. The LLM wrote a Python script that arranged the images in a 4 × 4 grid on each slide beside the peptide information and a fragment-ion legend in Skyline’s colors, rendered the slides through PowerPoint, and inspected the result (Figure 3). The session made 120 calls to the Skyline MCP tools, 65 of them graph image exports. The LLM’s summary noted that the A4 signal in replicate TZR14 was about 1,000-fold weaker than in the other replicates, and that each panel has its own intensity scale. The complete session and the slide file are available in Supporting Note S1.

**Figure 3.**
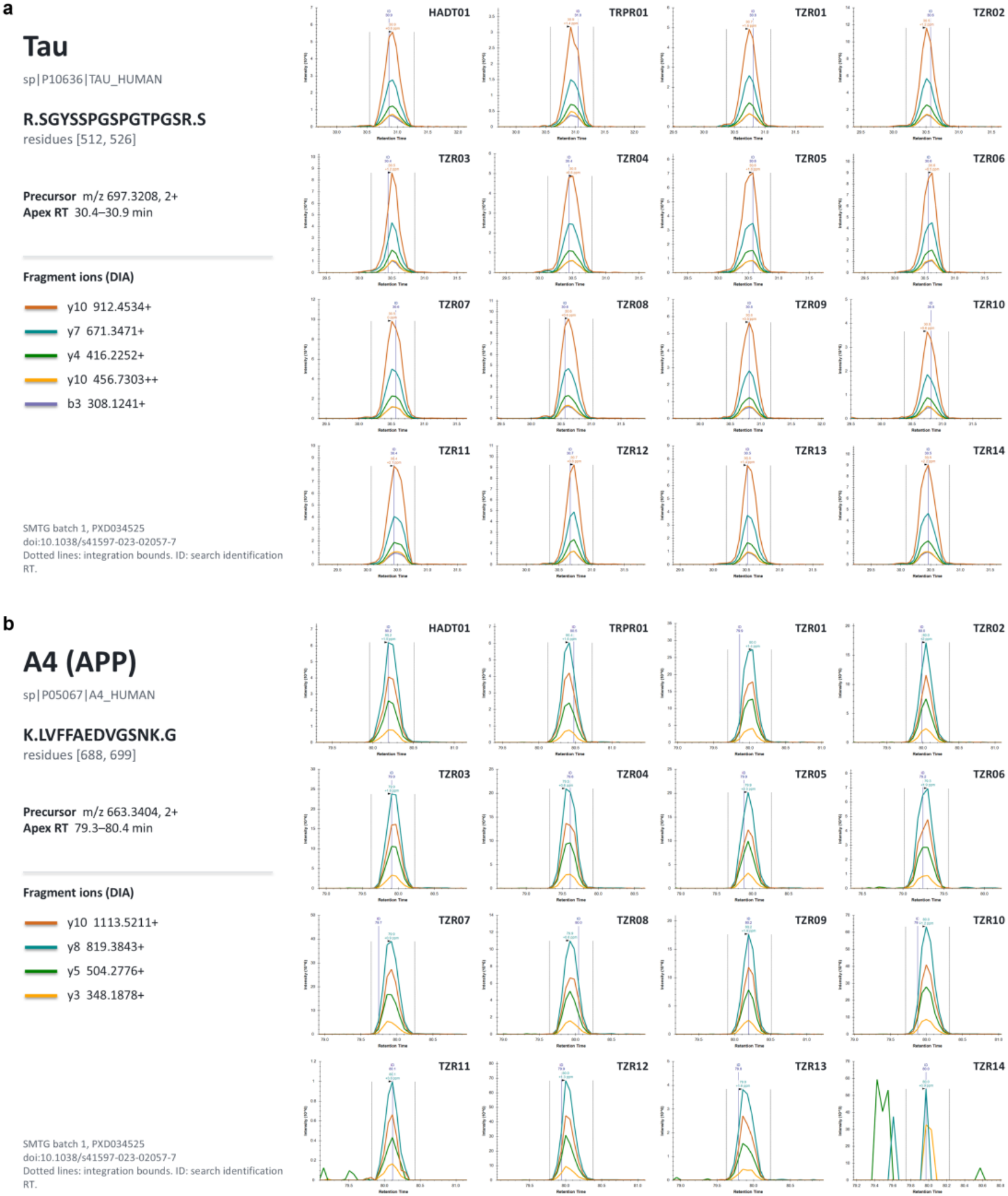
Use Case 1 slides, as produced by the LLM from the single prompt in Box 1. Chromatograms of (a) the Tau peptide SGYSSPGSPGTPGSR and (b) the amyloid precursor protein (A4) peptide LVFFAEDVGSNK in each of 16 replicates, exported from Skyline, with the peptide, precursor, and fragment-ion legend the LLM placed beside each grid. Each panel has its own intensity scale. The two slides are shown unedited; only the panel letters were added.

### Use Case 2: Mag-Net-Enriched Extracellular Vesicles Versus Unfractionated Plasma

The second use case is a complete analysis rather than the assembly of Skyline output. We opened a Skyline document from the Mag-Net study, which enriches extracellular vesicles (EVs) from plasma on magnetic beads^6^ (ProteomeXchange PXD042947), and gave Claude Code a single instruction (Box 2). The document contains data-independent acquisition results for 4,685 proteins, 41,755 peptides, and 369,236 transitions in 15 replicates, among them three replicates of the Mag-Net-enriched EV fraction (EV-SAXN) and three of unfractionated plasma (Total-SAXN).

**Box 2. The complete prompt for Use Case 2**.

*“I would like to perform a differential analysis of the data in the active skyline document. Please generate a report in Skyline that contains each of the protein quantities normalized by the TIC. Using python with a virtual environment installed in this folder. Perform a moderated t-test between the protein abundance of the EV-SAXN replicates (EV Enriched Particles) and the Total-SAXN (total Plasma) quantities using https://github.com/uw-maccosslab/proteomics-toolkit. Make a publication quality figure that has a volcano plot of these differences on the left and on the right shows an Enrichr analysis of proteins enriched in the EV SAXN samples.”*

Through the Skyline MCP Server, the LLM read the document status, replicate names, and settings, and found that the document already normalized protein abundance to the total ion current (TIC). It added a report of the TIC-normalized abundance of each protein in each replicate to the user’s Skyline report list and exported it, then exported a second report listing the peptides of each protein, which supplied the peptide counts used by the moderated test. The LLM created the Python virtual environment, installed the proteomics-toolkit,^7^ and wrote scripts for a moderated t-test^8^ with an Enrichr^9^ analysis. For the figure, it inspected each rendered draft and revised it (Figure 4). The session made nine calls to the Skyline MCP tools. Of 4,629 proteins quantified in at least two of three replicates in both groups, 3,309 were at least two-fold higher in EV-SAXN and 409 at least two-fold higher in Total-SAXN at a false discovery rate of 0.05. The canonical EV markers CD9, CD63, FLOT1, FLOT2, PDCD6IP, TSG101, and SDCBP were 20- to 66-fold higher in EV-SAXN, and abundant plasma proteins such as albumin, transferrin, and haptoglobin were higher in unfractionated plasma. The LLM’s summary noted that TIC normalization assumes the two sample types have similar overall composition, which the EV fraction and unfractionated plasma do not, so the fold changes are shifted toward EV-SAXN (median log2 fold change 2.7) and the number of proteins higher in EV-SAXN is inflated. The complete session, with every tool call and its result, is available in Supporting Note S2.

**Figure 4.**
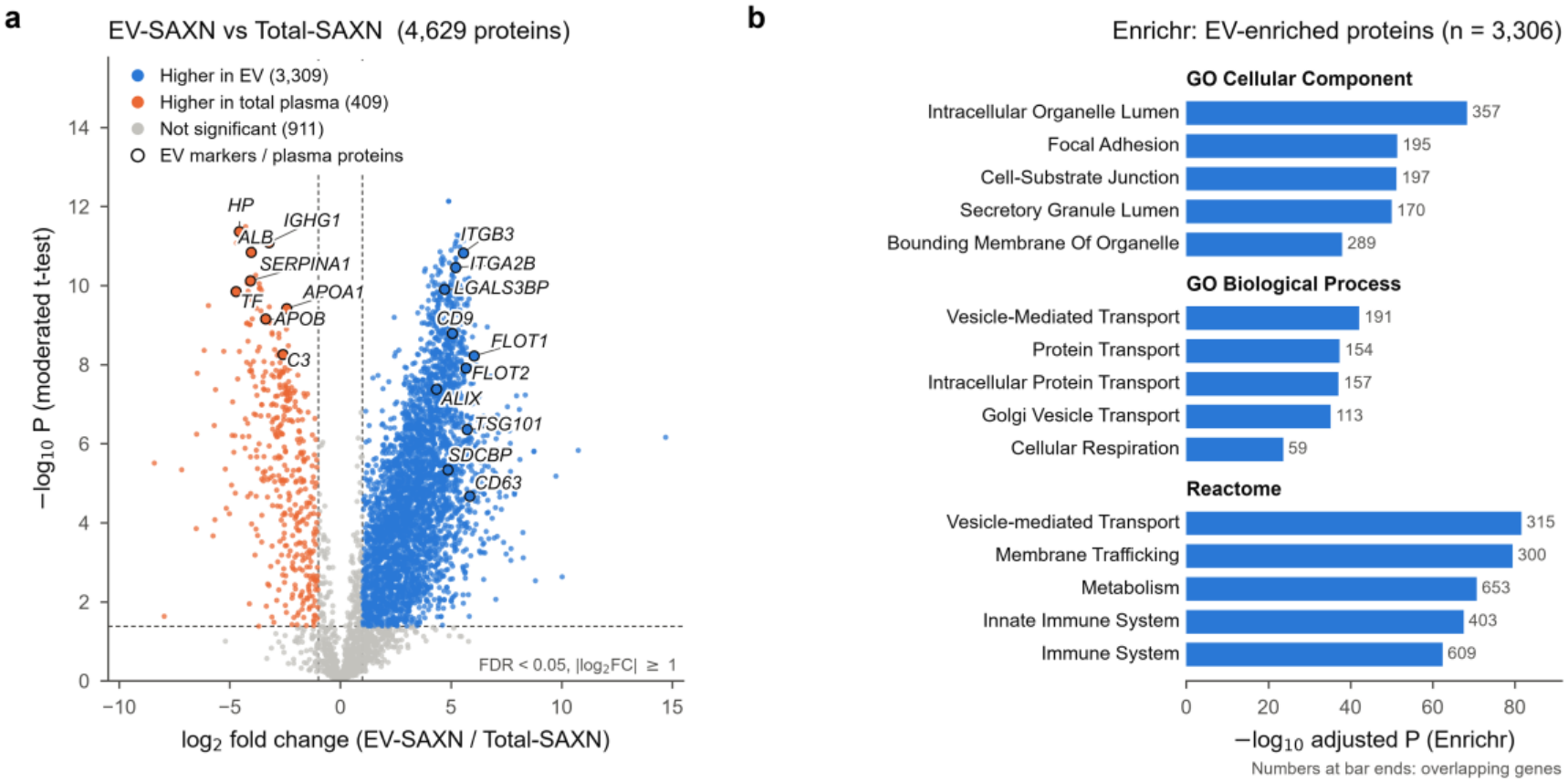
Use Case 2 figure, as produced by the LLM from the single prompt in Box 2. (a) Volcano plot of the moderated t-test on TIC-normalized abundances of 4,629 proteins between three replicates of the Mag-Net-enriched EV fraction (EV-SAXN) and three of unfractionated plasma (Total-SAXN). Colored points pass a false discovery rate of 0.05 and a two-fold change; canonical EV markers and abundant plasma proteins are outlined and labeled. (b) Enrichr analysis of the 3,306 gene symbols higher in EV-SAXN, showing the five most significant terms from each of GO Cellular Component, GO Biological Process, and Reactome. Numbers at the bar ends give the genes matched to each term.

## Conclusions

The AI Connector demonstrates that scientific desktop GUI software can provide rich AI integration without embedding LLM functionality, managing API costs, or locking users into a single provider. By exposing capabilities through the open MCP standard and distributing through an established tool store, the approach is both technically sound and practically accessible. The pattern is generalizable: any desktop application with a programmatic interface can implement an MCP server and let the rapidly evolving AI client ecosystem handle the user interaction. For academic software projects, this is an especially attractive path: it provides AI capabilities to users without the development and maintenance burden of building and hosting an AI interface.

Skyline is freely available at https://skyline.ms. The AI Connector is available from the Skyline Tool Store at https://skyline.ms/tools.url, and its source code is part of the open-source ProteoWizard repository at https://github.com/ProteoWizard/pwiz.

## Supporting information

Supporting Note S1: Use Case 1 slide deck

Supporting Note S2: Use Case 2 reports, scripts, and results

## Associated Content

### Supporting Information

Table S1: the 66 MCP tools exposed by the Skyline AI Connector, grouped by function, with a one-line description of each (PDF). Supporting Note S1: the complete session transcript for Use Case 1, with the slide deck it produced (PDF, PPTX). Supporting Note S2: the complete session transcript for Use Case 2, with the Skyline report exports, analysis and figure scripts, and result tables (PDF, ZIP).

### Data Availability

The mass spectrometry data analyzed in the use cases are available from ProteomeXchange under identifiers PXD034525 (Use Case 1) and PXD042947 (Use Case 2), as deposited by the original studies. The AI Connector and Skyline are open source under the Apache 2.0 license in the ProteoWizard repository at https://github.com/ProteoWizard/pwiz.

## Author Information

### Authors

### Author Contributions

B.X.M. conceived the project, designed the architecture, the JSON-RPC interface, and its forward-compatibility mechanism, and wrote the initial MCP server and connector. N.S. built the user-interface automation tools, tested and expanded the interface to allow full tutorial support, and added support for additional AI clients. M.J.M. built external tools on the JSON-RPC interface, carried out the two use-case analyses, and wrote those sections. All authors wrote and approved the manuscript.

### Notes

The authors declare the following competing financial interest(s): Brendan MacLean is a Claude Community Ambassador, receiving support for hosting community activities from Anthropic. The MacCoss lab has a sponsored research agreement with Thermo Fisher Scientific, the manufacturer of the instrumentation used in the previously published studies used in the use cases. Michael MacCoss is a paid consultant for Thermo Fisher Scientific.

## Acknowledgments

Claude (Anthropic) was used, through the Claude Code application and the AI Connector described here, to assist in drafting and revising the manuscript text and in developing and testing the software. The authors reviewed and verified all generated content and take full responsibility for it.

