## Supporting Information: Table S1 and Supporting Notes S1 and S2 for "An AI Connector for Skyline Using the Model Context Protocol"


**Table S1.** The 66 MCP tools exposed by the Skyline AI Connector, grouped by function. Descriptions are the first sentence of each tool’s description as presented to the AI client (SkylineMcpServer, ProteoWizard repository).

##### Document and navigation (13 tools)

| Tool | Description |
| --- | --- |
| `skyline_get_document_path` | Get the file path of the currently open Skyline document. |
| `skyline_get_version` | Get the version of the running Skyline instance. |
| `skyline_get_document_status` | Get a lightweight overview of the current Skyline document including document type (proteomic, small_molecules, mixed), target counts (proteins/lists, peptides/molecules, precursors, transitions), replicate count, and file path. |
| `skyline_get_selection` | Get the currently selected element in Skyline (protein, peptide, precursor, transition, etc.). |
| `skyline_set_selection` | Navigate to a specific element in the Skyline document tree by its ElementLocator string. |
| `skyline_get_replicate` | Get the name of the currently active replicate in Skyline. |
| `skyline_set_replicate` | Set the active replicate in Skyline by name. |
| `skyline_get_replicate_names` | Get the names of all replicates in the Skyline document, one per line. |
| `skyline_get_locations` | Enumerate document tree elements at a specified level, optionally scoped to a parent element. |
| `skyline_new_document` | Create a new blank Skyline document, optionally with a specific UI mode and/or saved settings preset. |
| `skyline_save_document` | Save the current Skyline document. |
| `skyline_get_ui_mode` | Get the current Skyline UI mode: ‘proteomic’, ‘small_molecules’, or ‘mixed’. |
| `skyline_set_ui_mode` | Set the Skyline UI mode. |

##### Settings (8 tools)

| Tool | Description |
| --- | --- |
| `skyline_get_settings_list_types` | Enumerate all settings list types available in |

| Tool | Description |
| --- | --- |
| | Skyline (enzymes, modifications, reports, etc.). |
| `skyline_get_settings_list_names` | Get item names from a specific settings list. |
| `skyline_get_settings_list_item` | Get the XML definition of a single item from a settings list. |
| `skyline_add_settings_list_item` | Add a new settings item to a Skyline settings list. |
| `skyline_get_settings_list_selected_items` | Get the names of items from a settings list that are currently active in the document. |
| `skyline_select_settings_list_items` | Set which items from a settings list are active in the document. |
| `skyline_get_document_settings` | Export the current document’s settings (enzyme, transitions, filters, modifications, full-scan, etc.) as XML to a file. |
| `skyline_get_default_settings` | Export Skyline’s default settings as XML to a file. |

#### Reports and data export (7 tools)

| Tool | Description |
| --- | --- |
| `skyline_get_report` | Run a named Skyline report and return results. |
| `skyline_get_report_rows` | Run a named Skyline report and return a windowed slice of rows directly in the response, without writing to a file. |
| `skyline_get_report_from_definition` | Run a custom Skyline report from a JSON report definition and return results. |
| `skyline_get_report_from_definition_rows` | Run a custom Skyline report from a JSON report definition and return a windowed slice of rows directly in the response, without writing to a file. |
| `skyline_add_report` | Save a custom report definition to the user’s Skyline session. |
| `skyline_get_report_doc_topics` | List available report column documentation topics. |
| `skyline_get_report_doc_topic` | Get column documentation for a specific report entity type. |

#### Target import (3 tools)

| Tool | Description |
| --- | --- |
| `skyline_import_fasta` | Import protein sequences in FASTA format into the Skyline document from a file. |
| `skyline_insert_small_molecule_transition_list` | Insert a small molecule transition list into the Skyline document from a CSV file. |
| `skyline_import_properties` | Import properties (annotations) into the Skyline document. |

#### Command execution (5 tools)

| Tool | Description |
| --- | --- |

| Tool | Description |
| --- | --- |
| `skyline_run_command` | Run any SkylineCmd command line against the running Skyline instance. |
| `skyline_get_cli_help_sections` | List available CLI help sections. |
| `skyline_get_cli_help` | Get detailed CLI help for a specific section. |
| `skyline_get_undo_redo` | Get the full undo/redo stack with descriptions and indices. |
| `skyline_set_undo_redo_position` | Navigate to a specific point in the undo/redo stack by index. |

#### User interface (18 tools)

| Tool | Description |
| --- | --- |
| `skyline_get_open_forms` | Enumerate all open forms in the Skyline window. |
| `skyline_get_controls` | List the interactive controls on a form so you can discover what is there – and how to address it – without reading source code. |
| `skyline_perform_action` | The most general way to interact with a control, menu item, or list item: locate it by its Label (the visible text that names it) and/or its Type (for a caption-less control, e.g. “TreeView”) among the form’s controls, then perform an action. |
| `skyline_click_main_menu_item` | Click an item on the MAIN Skyline window’s menu bar by its visible path, e.g. ‘File > Import > Peptide Search’. |
| `skyline_click_control_menu_item` | Click an item on a menu belonging to a form, or to a control on it, by its path, e.g. ‘Reports > Replicates’ (the ‘Reports’ toolbar button, then ‘Replicates’ in its dropdown). |
| `skyline_click_form_button` | Click a control on an open form, matching it by its visible text (or, for a caption-less control, its type as skyline_get_controls reports it – not its internal Name): a button, a checkbox or radio button, a toolbar/menu item, an item in a checked-list box (its check is toggled), or any other control. |
| `skyline_dismiss_with_accept_button` | Accept (confirm) an open dialog by pressing its default button – the equivalent of pressing Enter, without matching a localized ‘OK’ caption – then wait until the dialog has closed. |
| `skyline_dismiss_with_cancel_button` | Cancel (dismiss) an open dialog by pressing its cancel button, or closing it when it has none, then wait until it has closed. |
| `skyline_dismiss_with_button` | Dismiss an open dialog by clicking the button with the given caption, then wait until it has closed – e.g. ‘No’ on a ‘replace it?’ message box, when neither the default (accept) nor the cancel button |

| Tool | Description |
| --- | --- |
| | is wanted. |
| `skyline_resize_window` | Resize a window, as a user does by dragging its edge: the main Skyline window (‘SkylineWindow:Skyline’) or a dialog whose border can be dragged. |
| `skyline_set_form_value` | Set the value of a control on an open form. |
| `skyline_get_form_value` | Get the current value of a control on an open form, found by its visible label: a text box’s text, a combo box’s selected item, a check/radio’s checked state (‘True’/‘False’), or a CheckedListBox’s checked items (their text, one per line). |
| `skyline_set_grid_text` | Paste tab-separated values into a grid on a form, starting at its current cell, the way typing/pasting there would. |
| `skyline_get_grid_text` | Get all the data in a grid on a form as tab-separated text: the column headers followed by every row, columns separated by tabs and rows by newlines. |
| `skyline_set_current_cell_address` | Move the current cell of a grid on a form, so the next skyline_set_grid_text pastes there, or a context menu (a path with Type ‘ContextMenu’ on the grid) opens for that cell. column and row are zero-based indices into the grid’s visible columns and its rows – the same indices skyline_get_grid_text reports. |
| `skyline_send_text` | Type text into one control on a form. |
| `skyline_send_key_stroke` | Press one key on a control, whether or not it has the focus, as the keyboard does - e.g. to accept or step through a popup, to paste with ‘Ctrl+V’, or to move through a list or tree with the arrows, Home and End. |
| `skyline_get_form_image` | Export a PNG screenshot of any open Skyline form, dialog, or dockable panel. |

##### Visualization (5 tools)

| Tool | Description |
| --- | --- |
| `skyline_get_graph_data` | Extract tab-separated data from a Skyline graph. |
| `skyline_get_graph_image` | Export a PNG image of a Skyline graph. |
| `skyline_get_graph_zoom` | Get the region of DATA coordinates a graph is currently zoomed to - the X and Y axis ranges of its first pane. |
| `skyline_zoom_graph_to` | Zoom a graph’s first pane to a DATA-coordinate rectangle: left/right set the X-axis range and top/bottom the Y-axis range. |
| `skyline_click_graph` | Click or drag on a graph in DATA coordinates, |

| Tool | Description |
| --- | --- |
| | reproducing a real mouse gesture: the mouse goes down at (left, top) and releases at (right, bottom). |

#### Tutorials (3 tools)

| Tool | Description |
| --- | --- |
| `skyline_get_available_tutorials` | List all available Skyline tutorials with their categories, descriptions, wiki page URLs, and data download URLs. |
| `skyline_get_tutorial` | Fetch the content of a Skyline tutorial as markdown text. |
| `skyline_get_tutorial_image` | Download a screenshot image from a Skyline tutorial. |

#### Instance management (4 tools)

| Tool | Description |
| --- | --- |
| `skyline_list_installed` | Enumerate Skyline releases installed on this machine. |
| `skyline_get_instances` | List all connected Skyline instances. |
| `skyline_set_instance` | Set which Skyline instance to target for subsequent tool calls. |
| `skyline_set_logging` | Enable or disable diagnostic logging for Skyline MCP tool calls. |

### Supporting Note S1. Complete Session Transcript for Use Case 1

The complete Claude Code session for Use Case 1 (chromatogram slides for a Tau and an amyloid precursor protein peptide), as exported from the client; only this heading and paragraph were added. The single user message is the only instruction given. Tool names beginning `skyline_` are calls to the Skyline AI Connector; the others are tools built into the client. The slide deck the session produced, `XICs_Tau_A4_SMTG-B1.pptx`, is provided alongside this note.

#### Chat transcript: Tau and A4 XIC slides (PXD034525, SMTG batch 1)

- **Session:** Claude Code (Opus 5.5), started 2026-10-31 18:16
- **Skyline document:** `W:\Clean-SMTG-B1-1410-Oct2022-3qtrans\Clean-SMTG-B1-1410-Oct2022-3qtrans.sky`
- **Deliverable:** `XICs_Tau_A4_SMTG-B1.pptx` (same folder as this file)
- **Conventions:** `<scratchpad>` stands for the session’s temporary folder (`C:\Users\macco\AppData\Local\Temp\claude\W--Clean-SMTG-B1-1410-Oct2022-3qtrans\7ca3fa72-89ea-4680-a19c-373d1f79c262\scratchpad`). Tool results longer than 40 lines are cut short. The model’s internal reasoning is not part of the saved transcript and is not shown. Images that appeared in the chat are saved in `XICs_Tau_A4_SMTG-B1_chat_figures/`; the final deck’s slides are rendered at the end.

---

#### User (2026-10-31 18:16)

In the active Skyline document are the processed results from the first batch of data from the superior and middle temporal gyri described in https://doi.org/10.1038/s41597-023-02057-7. The dataset was PXD034525. I would like a set of powerpoint slides that display all of the XIC images from the 16 replicates (4 x 4 on the slide) for the peptide R.SGYSSPGSPGTPGSR.S [512, 526] from Tau and another slide with the peptide XIC images from K.LVFFAEDVGSNK.G [688, 699] from A4.

🔧 **update_plan**

```
{
 "items": [
  {
   "content": "Locate the two peptides and 16 replicates in Skyline",
   "status": "in_progress"
  },
  {
   "content": "Export XIC images per replicate for each peptide",
   "status": "pending"
  },
  {
   "content": "Build PowerPoint with 4x4 grids",
   "status": "pending"
  },
  {
   "content": "Check the rendered slides",
   "status": "pending"
  }
 ],
```

```
 "scope": "first_task"
}
```

Result

```
Plan shown (4 steps).
```

##### 🔧 ToolSearch

```
{
 "query": "select:mcp__skyline__skyline_get_document_path,mcp__skyline__skyline_get_replicate_names,mcp__skyline__skyline_get_locations,mcp__skyline__skyline_set_selection,mcp__skyline__skyline_set_replicate,mcp__skyline__skyline_get_graph_image,mcp__skyline__skyline_get_selection,mcp__skyline__skyline_get_report_from_definition,mcp__skyline__skyline_get_open_forms,mcp__skyline__skyline_get_document_status,mcp__skyline__skyline_get_graph_data,mcp__skyline__skyline_get_replicate",
 "max_results": 12
}
```

Result

```
(loaded 12 tool definitions)
```

##### 🔧 skyline_get_document_status

Result

```
Document Path: W:/Clean-SMTG-B1-1410-Oct2022-3qtrans/Clean-SMTG-B1-1410-Oct2022-3qtrans.sky
Document Type: proteomic
Proteins/Lists: 6049
Peptides: 45804
Precursors: 45804
Transitions: 328667
Replicates: 16
Has Unsaved Changes: False
```

##### 🔧 skyline_get_replicate_names

Result

```
HADT01
TRPR01
TZR01
TZR02
TZR03
TZR04
TZR05
TZR06
TZR07
TZR08
TZR09
TZR10
TZR11
TZR12
TZR13
TZR14
```

##### 🔧 skyline_get_open_forms

Result

```
Type    Title   HasGraph    DockState   Id  IsNative    SubType Message
SkylineWindow   Skyline-daily - Clean-SMTG-B1-1410-Oct2022-3qtrans.sky  False   Main    SkylineWindow:Skyline-daily - Clean-SMTG-B1-1410-Oct2022-3qtrans.sky    False       Skyline-daily - Clean-SMTG-B1-1410-Oct2022-3qtrans.sky
SequenceTreeForm    Targets False   DockLeft    SequenceTreeForm:Targets    False
GraphSpectrum   Library Match   True    DockRight   GraphSpectrum:Library Match False

GraphSummary    Retention Times - Replicate Comparison  True    DockRight   GraphSummary:Retention Times - Replicate Comparison False
GraphSummary    Peak Areas - Replicate Comparison   True    DockRight   GraphSummary:Peak Areas - Replicate Comparison  False
DocumentGridForm    Document Grid: Proteins False   DockBottom  DocumentGridForm:Document Grid: Proteins    False
GraphSummary    Retention Times - Run To Run Regression True    DockRight   GraphSummary:Retention Times - Run To Run Regression    False
GraphSummary    Retention Times - Peptide Comparison    True    DockRight   GraphSummary:Retention Times - Peptide Comparison   False
GraphChromatogram   HADT01  True    Document    GraphChromatogram:HADT01    False
GraphChromatogram   TRPR01  True    Document    GraphChromatogram:TRPR01    False
GraphChromatogram   TZR01   True    Document    GraphChromatogram:TZR01 False
GraphChromatogram   TZR02   True    Document    GraphChromatogram:TZR02 False
GraphChromatogram   TZR03   True    Document    GraphChromatogram:TZR03 False
GraphChromatogram   TZR04   True    Document    GraphChromatogram:TZR04 False
GraphChromatogram   TZR05   True    Document    GraphChromatogram:TZR05 False
GraphChromatogram   TZR06   True    Document    GraphChromatogram:TZR06 False
GraphChromatogram   TZR07   True    Document    GraphChromatogram:TZR07 False
GraphChromatogram   TZR08   True    Document    GraphChromatogram:TZR08 False
GraphChromatogram   TZR09   True    Document    GraphChromatogram:TZR09 False
GraphChromatogram   TZR10   True    Document    GraphChromatogram:TZR10 False
GraphChromatogram   TZR11   True    Document    GraphChromatogram:TZR11 False
GraphChromatogram   TZR12   True    Document    GraphChromatogram:TZR12 False
GraphChromatogram   TZR13   True    Document    GraphChromatogram:TZR13 False
GraphChromatogram   TZR14   True    Document    GraphChromatogram:TZR14 False
FilesTreeForm   Files   False   DockLeft    FilesTreeForm:Files False
```

##### 🔧 skyline_get_report_from_definition

```json
{
 "select": [
  "ProteinName",
  "PeptideModifiedSequence",
  "PeptideLocator",
  "BeginPos",
  "EndPos"
 ],
 "filter": [
  {
   "column": "PeptideModifiedSequence",
   "op": "equals",
   "value": "SGYSSPGSPGTPGSR"
  }
```

```
 ]
}
```

Result

```
Report: Custom
Rows: 0
Columns: ProteinName

Preview:
ProteinName

Full data saved to: C:/Users/macco/AppData/Local/Skyline/mcp/tmp/skyline-report-Custom-20261031-181613.csv
Use the Read tool to explore the full dataset.
```

🔧 **skyline_get_report_from_definition**

```json
{
 "select": [
  "ProteinName",
  "PeptideModifiedSequence",
  "PeptideLocator",
  "BeginPos",
  "EndPos"
 ],
 "filter": [
  {
   "column": "PeptideModifiedSequence",
   "op": "equals",
   "value": "LVFFAEDVGSNK"
  }
 ]
}
```

Result

```
Report: Custom
Rows: 0
Columns: ProteinName

Preview:
ProteinName

Full data saved to: C:/Users/macco/AppData/Local/Skyline/mcp/tmp/skyline-report-Custom-20261031-181613.csv
Use the Read tool to explore the full dataset.
```

🔧 **skyline_get_report_from_definition**

```json
{
 "select": [
  "ProteinName",
  "PeptideSequence",
  "PeptideLocator",
  "BeginPos",
  "EndPos",
```

```
  "PreviousAa",
  "NextAa"
 ],
 "filter": [
  {
   "column": "PeptideSequence",
   "op": "contains",
   "value": "SGYSSPGSPGTPGSR"
  }
 ]
}
```

Result

```
Report: Custom
Rows: 0
Columns: ProteinName

Preview:
ProteinName

Full data saved to: C:/Users/macco/AppData/Local/Skyline/mcp/tmp/skyline-report-Custom-20
261031-181617.csv
Use the Read tool to explore the full dataset.
```

🔧 **skyline_get_report_from_definition**

```
{
 "select": [
  "ProteinName",
  "PeptideSequence",
  "PeptideLocator",
  "BeginPos",
  "EndPos",
  "PreviousAa",
  "NextAa"
 ],
 "filter": [
  {
   "column": "PeptideSequence",
   "op": "contains",
   "value": "LVFFAEDVGSNK"
  }
 ]
}
```

Result

```
Report: Custom
Rows: 0
Columns: ProteinName

Preview:
ProteinName

Full data saved to: C:/Users/macco/AppData/Local/Skyline/mcp/tmp/skyline-report-Custom-20
```

```
261031-181618.csv
Use the Read tool to explore the full dataset.
```

🔧 **ToolSearch** `query=select:mcp__skyline__skyline_get_report_doc_topic,mcp__skyline__skyline_get_report_doc_topics, max_results=2`

Result

```
(loaded 2 tool definitions)
```

🔧 **skyline_get_report_doc_topic** `topic=Peptide`

Result

```
Peptides

Name    Description Type
Peptides    Peptides    Peptide
PeptideSequence Amino acid sequence of the peptide. Text
PeptideSequenceLength   Amino acid count in the sequence of the peptide.    Number
PeptideModifiedSequence Amino acid sequence annotated with only structural modification delta masses (e.g. AC[+57]GR).  ProteomicSequence
PeptideModifiedSequenceMonoisotopicMasses   The modified sequence of the peptide where modifications are referred to by their monoisotopic masses, e.g. "C[+57.021464]".    Text
PeptideModifiedSequenceAverageMasses    The modified sequence of the peptide where modifications are referred to by their average masses, e.g. "C[+57.05162]".  Text
PeptideModifiedSequenceThreeLetterCodes The modified sequence of the peptide where modifications are referred to by their three letter codes, e.g. "C[CAM]". If the modification does not have a three letter code, then its full name is used instead. Text
PeptideModifiedSequenceFullNames    The modified sequence of the peptide where modifications are referred to by their full names, e.g. "C[Carbamidomethyl (C)]".    Text
PeptideModifiedSequenceUnimodIds    The modified sequence of the peptide where modifications are referred to by their unimod id, e.g. "C(unimod:4)". If the modification does not have a unimod id, then its full name is used instead. Text
MoleculeFormula An atomic chemical formula for the neutral, unlabeled molecule to be measured in a mass spectrometer.   Text
StandardType    Standard Type   StandardType
PreviousAa  Previous Aa Char
NextAa  The amino acid residue found immediately after the peptide in the protein sequence. Char
FirstPosition   The position of the first (N-terminal) amino acid of the peptide within its containing protein sequence, or #N/A if no protein sequence is available.   Number
LastPosition    The position of the last (C-terminal) amino acid of the peptide within its containing protein sequence, or #N/A if no protein sequence is available Number
MissedCleavages The number of missed cleavage sites in the peptide sequence Number
RetentionTimeCalculatorScore    The raw score for the peptide from the current retention score calculator, if one is used (e.g. SSRCalc or iRT score)   Number
PredictedRetentionTime  The retention time predicted by a retention time regression between a set of measured results and a retention time calculator (currently only SSRCalc 3.0 is available), or #N/A if no retention time regression has been assigned. Number
AverageMeasuredRetentionTime    The average peptide retention time over all replicates  Number
ExplicitRetentionTime   The exact predicted retention time (in minutes) to be used for a target, overriding all other methods of prediction.    Number
ExplicitRetentionTimeWindow The exact desired retention time window (in minutes) to be us
```

```
ed for a target, overriding all other settings used to derive this value.  Number
NormalizationMethod Override of the normalization method to use with this particular mole
cule for absolute quantification and group comparisons.    NormalizationMethod
SurrogateExternalStandard   Name of another peptide or molecule whose fitted calibration 
curve will be used for quantification of this peptide or molecule  Text
PeptideNote A free text note associated with the peptide by clicking Edit Note on the Edi
t menu Text
PeptideLocator  Unique identifier of the peptide within the Skyline document. This will a
lways start with "Molecule:", and usually ends with the peptide modified sequence or mole
cule name.    Text
InternalStandardConcentration   Quantity of internal standard in the sample.    Number
ConcentrationMultiplier Value to multiply the replicate's "analyte concentration" by in o
rder to get the specific concentration of the specific peptide or molecule.    Number
Slope   Coefficient of the linear term in the fitted curve or line. Number
Intercept   Y-intercept in the fitted line or curve Number
TurningPoint    For bilinear regressions, the X-coordinate where the two lines intersect.
   Number
PointCount  Number of data points that were used in the curve fit.  Number
QuadraticCoefficient    Coefficient of the x-squared term in a quadratic regression.    N
umber
RSquared    Coefficient of determination    Number
ErrorMessage    Text of the error message, if any, which occurred while trying to calcula
te this value. Text
LimitOfDetection     The lower concentration limit at which the analyte can be reliably d
istinguished from a blank. The options about for calculating the lower limit of detection
 can be specified on the Quantification tab of the Peptide Settings.  Number
LimitOfQuantification   The lower concentration limit where the analyte is said to be qua
ntifiable. The options for determining this value can be specified on the Quantification 
tab of the Peptide Settings.  Number
AutoSelectPrecursors    If true, then Skyline will automatically add or remove precursors
 based on the Transition Settings Filter, spectral library, etc.   True/False
… (1 more lines not shown)
```

**Claude:** Finding the two peptides in the document (the first report queries returned nothing, so I’m fixing the column names).

🔧 **skyline_get_report_from_definition**

```json
{
 "select": [
  "ProteinName",
  "PeptideSequence",
  "PeptideLocator",
  "FirstPosition",
  "LastPosition"
 ],
 "filter": [
  {
   "column": "PeptideSequence",
   "op": "equals",
   "value": "SGYSSPGSPGTPGSR"
  }
 ]
}
```

Result

```
Report: Custom
Rows: 1
Columns: ProteinName,PeptideSequence,PeptideLocator,FirstPosition,LastPosition

Preview:
ProteinName,PeptideSequence,PeptideLocator,FirstPosition,LastPosition
sp|P10636|TAU_HUMAN,SGYSSPGSPGTPGSR,Molecule:/sp|P10636|TAU_HUMAN/SGYSSPGSPGTPGSR,512,526

Full data saved to: C:/Users/macco/AppData/Local/Skyline/mcp/tmp/skyline-report-Custom-20261031-181626.csv
Use the Read tool to explore the full dataset.
```

🔧 **skyline_get_report_from_definition**

```json
{
 "select": [
  "ProteinName",
  "PeptideSequence",
  "PeptideLocator",
  "FirstPosition",
  "LastPosition"
 ],
 "filter": [
  {
   "column": "PeptideSequence",
   "op": "equals",
   "value": "LVFFAEDVGSNK"
  }
 ]
}
```

Result

```
Report: Custom
Rows: 1
Columns: ProteinName,PeptideSequence,PeptideLocator,FirstPosition,LastPosition

Preview:
ProteinName,PeptideSequence,PeptideLocator,FirstPosition,LastPosition
sp|P05067|A4_HUMAN,LVFFAEDVGSNK,Molecule:/sp|P05067|A4_HUMAN/LVFFAEDVGSNK,688,699

Full data saved to: C:/Users/macco/AppData/Local/Skyline/mcp/tmp/skyline-report-Custom-20261031-181626.csv
Use the Read tool to explore the full dataset.
```

**Claude:** Both peptides are there (TAU_HUMAN 512–526 and A4_HUMAN 688–699), and all 16 replicates already have chromatogram windows open. Exporting a test image first.

🔧 **skyline_set_selection** `elementLocator=Molecule:/sp|P10636|TAU_HUMAN/SGYSSPGSPGTPGSR`

Result

```
Selection set.
```

🔧 **update_plan** `advance=true`

Result

```
Plan updated: step 2 of 4 is in progress.
```

> 🔧 **skyline_get_graph_image** `formId=GraphChromatogram:HADT01, returnFormat=file, filePath=<scratchpad>\tau\HADT01.png`

Result

```
Graph image saved to: <scratchpad>/tau/HADT01.png

Use the Read tool to view this image.
```

> 🔧 **Read** `<scratchpad>\tau\HADT01.png`

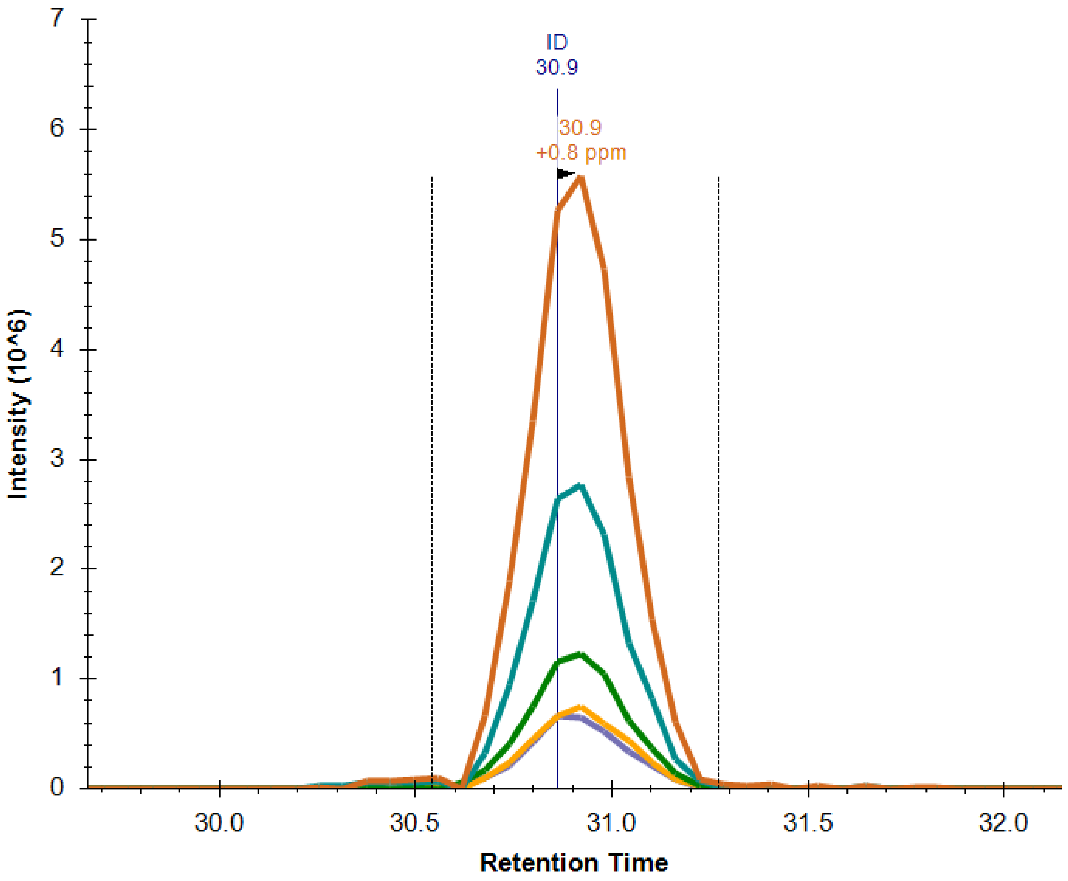


*fig01.png*

**Claude:** Image looks good (no title in the export, so I’ll label each panel with its replicate name). Exporting the other 15 Tau replicates.

> 🔧 **skyline_get_graph_image** `formId=GraphChromatogram:TRPR01, returnFormat=file, filePath=<scratchpad>\tau\TRPR01.png`

Result

```
Graph image saved to: <scratchpad>/tau/TRPR01.png

Use the Read tool to view this image.
```

> 🔧 **skyline_get_graph_image** formId=GraphChromatogram:TZR01, returnFormat=file, filePath=<scratchpad>\tau\TZR01.png

Result

```
Graph image saved to: <scratchpad>/tau/TZR01.png

Use the Read tool to view this image.
```

> 🔧 **skyline_get_graph_image** formId=GraphChromatogram:TZR02, returnFormat=file, filePath=<scratchpad>\tau\TZR02.png

Result

```
Graph image saved to: <scratchpad>/tau/TZR02.png

Use the Read tool to view this image.
```

> 🔧 **skyline_get_graph_image** formId=GraphChromatogram:TZR03, returnFormat=file, filePath=<scratchpad>\tau\TZR03.png

Result

```
Graph image saved to: <scratchpad>/tau/TZR03.png

Use the Read tool to view this image.
```

> 🔧 **skyline_get_graph_image** formId=GraphChromatogram:TZR04, returnFormat=file, filePath=<scratchpad>\tau\TZR04.png

Result

```
Graph image saved to: <scratchpad>/tau/TZR04.png

Use the Read tool to view this image.
```

> 🔧 **skyline_get_graph_image** formId=GraphChromatogram:TZR05, returnFormat=file, filePath=<scratchpad>\tau\TZR05.png

Result

```
Graph image saved to: <scratchpad>/tau/TZR05.png

Use the Read tool to view this image.
```

> 🔧 **skyline_get_graph_image** formId=GraphChromatogram:TZR06, returnFormat=file, filePath=<scratchpad>\tau\TZR06.png

Result

```
Graph image saved to: <scratchpad>/tau/TZR06.png

Use the Read tool to view this image.
```

> 🔧 **skyline_get_graph_image** formId=GraphChromatogram:TZR07, returnFormat=file, filePath=<scratchpad>\tau\TZR07.png

Result

Graph image saved to: <scratchpad>/tau/TZR07.png

Use the Read tool to view this image.

> 🔧 **skyline_get_graph_image** formId=GraphChromatogram:TZR08, returnFormat=file, filePath=<scratchpad>\tau\TZR08.png

Result

Graph image saved to: <scratchpad>/tau/TZR08.png

Use the Read tool to view this image.

> 🔧 **skyline_get_graph_image** formId=GraphChromatogram:TZR09, returnFormat=file, filePath=<scratchpad>\tau\TZR09.png

Result

Graph image saved to: <scratchpad>/tau/TZR09.png

Use the Read tool to view this image.

> 🔧 **skyline_get_graph_image** formId=GraphChromatogram:TZR10, returnFormat=file, filePath=<scratchpad>\tau\TZR10.png

Result

Graph image saved to: <scratchpad>/tau/TZR10.png

Use the Read tool to view this image.

> 🔧 **skyline_get_graph_image** formId=GraphChromatogram:TZR11, returnFormat=file, filePath=<scratchpad>\tau\TZR11.png

Result

Graph image saved to: <scratchpad>/tau/TZR11.png

Use the Read tool to view this image.

> 🔧 **skyline_get_graph_image** formId=GraphChromatogram:TZR12, returnFormat=file, filePath=<scratchpad>\tau\TZR12.png

Result

Graph image saved to: <scratchpad>/tau/TZR12.png

Use the Read tool to view this image.

> 🔧 **skyline_get_graph_image** formId=GraphChromatogram:TZR13, returnFormat=file, filePath=<scratchpad>\tau\TZR13.png

Result

Graph image saved to: <scratchpad>/tau/TZR13.png

Use the Read tool to view this image.

> 🔧 **skyline_get_graph_image** formId=GraphChromatogram:TZR14, returnFormat=file, filePath=<scratchpad>\tau\TZR14.png

Result

Graph image saved to: <scratchpad>/tau/TZR14.png

Use the Read tool to view this image.

**Claude:** Tau done. Switching to the A4 peptide and exporting its 16.

> 🔧 **skyline_set_selection** elementLocator=Molecule:/sp|P05067|A4_HUMAN/LVFFAEDVGSNK

Result

Selection set.

> 🔧 **skyline_get_graph_image** formId=GraphChromatogram:HADT01, returnFormat=file, filePath=<scratchpad>\a4\HADT01.png

Result

Graph image saved to: <scratchpad>/a4/HADT01.png

Use the Read tool to view this image.

> 🔧 **skyline_get_graph_image** formId=GraphChromatogram:TRPR01, returnFormat=file, filePath=<scratchpad>\a4\TRPR01.png

Result

Graph image saved to: <scratchpad>/a4/TRPR01.png

Use the Read tool to view this image.

> 🔧 **skyline_get_graph_image** formId=GraphChromatogram:TZR01, returnFormat=file, filePath=<scratchpad>\a4\TZR01.png

Result

Graph image saved to: <scratchpad>/a4/TZR01.png

Use the Read tool to view this image.

> 🔧 **skyline_get_graph_image** formId=GraphChromatogram:TZR02, returnFormat=file, filePath=<scratchpad>\a4\TZR02.png

Result

Graph image saved to: <scratchpad>/a4/TZR02.png

Use the Read tool to view this image.

> 🔧 **skyline_get_graph_image** formId=GraphChromatogram:TZR03, returnFormat=file, filePath=<scratchpad>\a4\TZR03.png

Result

Graph image saved to: <scratchpad>/a4/TZR03.png

Use the Read tool to view this image.

> 🔧 **skyline_get_graph_image** formId=GraphChromatogram:TZR04, returnFormat=file, filePath=<scratchpad>\a4\TZR04.png

Result

Graph image saved to: <scratchpad>/a4/TZR04.png

Use the Read tool to view this image.

> 🔧 **skyline_get_graph_image** formId=GraphChromatogram:TZR05, returnFormat=file, filePath=<scratchpad>\a4\TZR05.png

Result

Graph image saved to: <scratchpad>/a4/TZR05.png

Use the Read tool to view this image.

> 🔧 **skyline_get_graph_image** formId=GraphChromatogram:TZR06, returnFormat=file, filePath=<scratchpad>\a4\TZR06.png

Result

Graph image saved to: <scratchpad>/a4/TZR06.png

Use the Read tool to view this image.

> 🔧 **skyline_get_graph_image** formId=GraphChromatogram:TZR07, returnFormat=file, filePath=<scratchpad>\a4\TZR07.png

Result

Graph image saved to: <scratchpad>/a4/TZR07.png

Use the Read tool to view this image.

> 🔧 **skyline_get_graph_image** formId=GraphChromatogram:TZR08, returnFormat=file, filePath=<scratchpad>\a4\TZR08.png

Result

Graph image saved to: <scratchpad>/a4/TZR08.png

Use the Read tool to view this image.

> 🔧 **skyline_get_graph_image** formId=GraphChromatogram:TZR09, returnFormat=file, filePath=<scratchpad>\a4\TZR09.png

Result

```
Graph image saved to: <scratchpad>/a4/TZR09.png

Use the Read tool to view this image.
```

> 🔧 **skyline_get_graph_image** `formId=GraphChromatogram:TZR10, returnFormat=file, filePath=<scratchpad>\a4\TZR10.png`

Result

```
Graph image saved to: <scratchpad>/a4/TZR10.png

Use the Read tool to view this image.
```

> 🔧 **skyline_get_graph_image** `formId=GraphChromatogram:TZR11, returnFormat=file, filePath=<scratchpad>\a4\TZR11.png`

Result

```
Graph image saved to: <scratchpad>/a4/TZR11.png

Use the Read tool to view this image.
```

> 🔧 **skyline_get_graph_image** `formId=GraphChromatogram:TZR12, returnFormat=file, filePath=<scratchpad>\a4\TZR12.png`

Result

```
Graph image saved to: <scratchpad>/a4/TZR12.png

Use the Read tool to view this image.
```

> 🔧 **skyline_get_graph_image** `formId=GraphChromatogram:TZR13, returnFormat=file, filePath=<scratchpad>\a4\TZR13.png`

Result

```
Graph image saved to: <scratchpad>/a4/TZR13.png

Use the Read tool to view this image.
```

> 🔧 **skyline_get_graph_image** `formId=GraphChromatogram:TZR14, returnFormat=file, filePath=<scratchpad>\a4\TZR14.png`

Result

```
Graph image saved to: <scratchpad>/a4/TZR14.png

Use the Read tool to view this image.
```

**Claude:** All 32 exported. Checking they’re distinct renders (not stale hidden tabs) and grabbing precursor info for the slide titles.

> 🔧 **Bash** (error)

```bash
cd "<scratchpad>" && md5sum tau/*.png a4/*.png | awk '{print $1}' | sort | uniq -d | wc -l; python -c "
from PIL import Image;import glob
print({Image.open(f).size for f in glob.glob('*/*.png')})"; python -c "import pptx;print(pptx.__version__)"
```

Result

```
Exit code 1
10
{(723, 588), (721, 588)}
Traceback (most recent call last):
  File "<string>", line 1, in <module>
ModuleNotFoundError: No module named 'pptx'
```

> 🔧 **skyline_get_report_from_definition**

```json
{
 "select": [
  "PeptideSequence",
  "PrecursorCharge",
  "PrecursorMz",
  "FragmentIon",
  "ProductCharge"
 ],
 "filter": [
  {
   "column": "PeptideSequence",
   "op": "equals",
   "value": "LVFFAEDVGSNK"
  }
 ]
}
```

Result

```
Report: Custom
Rows: 7
Columns: PeptideSequence,PrecursorCharge,PrecursorMz,FragmentIon,ProductCharge

Preview:
PeptideSequence,PrecursorCharge,PrecursorMz,FragmentIon,ProductCharge
LVFFAEDVGSNK,2,663.340435,precursor,2
LVFFAEDVGSNK,2,663.340435,precursor [M+1],2
LVFFAEDVGSNK,2,663.340435,precursor [M+2],2
LVFFAEDVGSNK,2,663.340435,y10,1
LVFFAEDVGSNK,2,663.340435,y8,1
... (2 more rows)

Full data saved to: C:/Users/macco/AppData/Local/Skyline/mcp/tmp/skyline-report-Custom-20261031-181736.csv
Use the Read tool to explore the full dataset.
```

> 🔧 **skyline_get_graph_data** `formId=GraphChromatogram:TZR01`

Result

```
Graph data saved to: C:/Users/macco/AppData/Local/Skyline/mcp/tmp/skyline-graph--20261031-181737.tsv

Use the Read tool to examine the data.
```

**Claude:** 10 duplicate image hashes — some hidden tabs may not have re-rendered. Investigating which.

🔧 **Bash**

```bash
cd "<scratchpad>" && md5sum tau/*.png a4/*.png | sort | awk '{print substr($1,1,8), $2}'; head -c 600 "C:/Users/macco/AppData/Local/Skyline/mcp/tmp/skyline-graph--20261031-181737.tsv"
```

Result

```
1b5e02ef *a4/HADT01.png
23a312bf *tau/TZR07.png
26d9744d *a4/TZR12.png
2e0e26b7 *a4/TZR09.png
2e0e26b7 *tau/TZR09.png
34dc263e *tau/TZR14.png
3780f55b *a4/TZR05.png
3780f55b *tau/TZR05.png
3887187e *a4/TZR14.png
51c972f0 *a4/TZR07.png
536f8d6c *a4/TZR08.png
536f8d6c *tau/TZR08.png
5f7194b6 *a4/TZR06.png
5f7194b6 *tau/TZR06.png
5fcd730b *a4/TRPR01.png
5fcd730b *tau/TRPR01.png
6260f38c *a4/TZR04.png
6ae5de2c *a4/TZR13.png
6ae5de2c *tau/TZR13.png
6faf9cae *tau/TZR04.png
9a3ab830 *a4/TZR11.png
9a3ab830 *tau/TZR11.png
9a4c6955 *tau/TZR10.png
9dbb537c *tau/TZR12.png
cc2f8b75 *a4/TZR03.png
cc2f8b75 *tau/TZR03.png
d720d93f *tau/HADT01.png
e0311265 *a4/TZR02.png
e0311265 *tau/TZR02.png
efde313e *a4/TZR10.png
f3773a97 *a4/TZR01.png
f3773a97 *tau/TZR01.png

Retention Time  Intensity   Intensity
    y7 - 908.4836+  y10 - 610.8353++    y8 - 518.7747++
Retention Time  Intensity   Intensity   Intensity
59.704044342041 0   0   0
59.7645797729492    0   0   0
59.8246192932129    0   0   0
59.885326385498 0   0   0
… (12 more lines not shown)
```

🔧 **Read** `<scratchpad>\tau\TZR01.png`

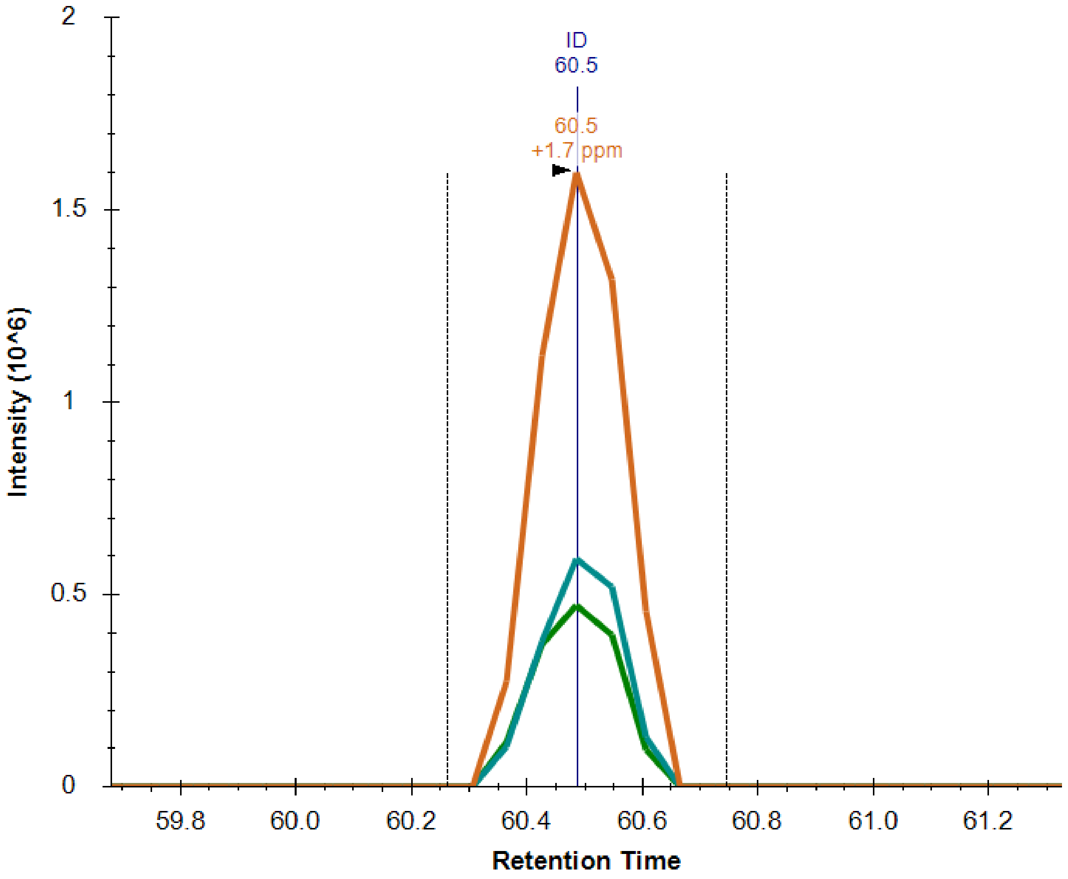


*fig02.png*

🔧 **Read** `<scratchpad>\tau\TZR04.png`

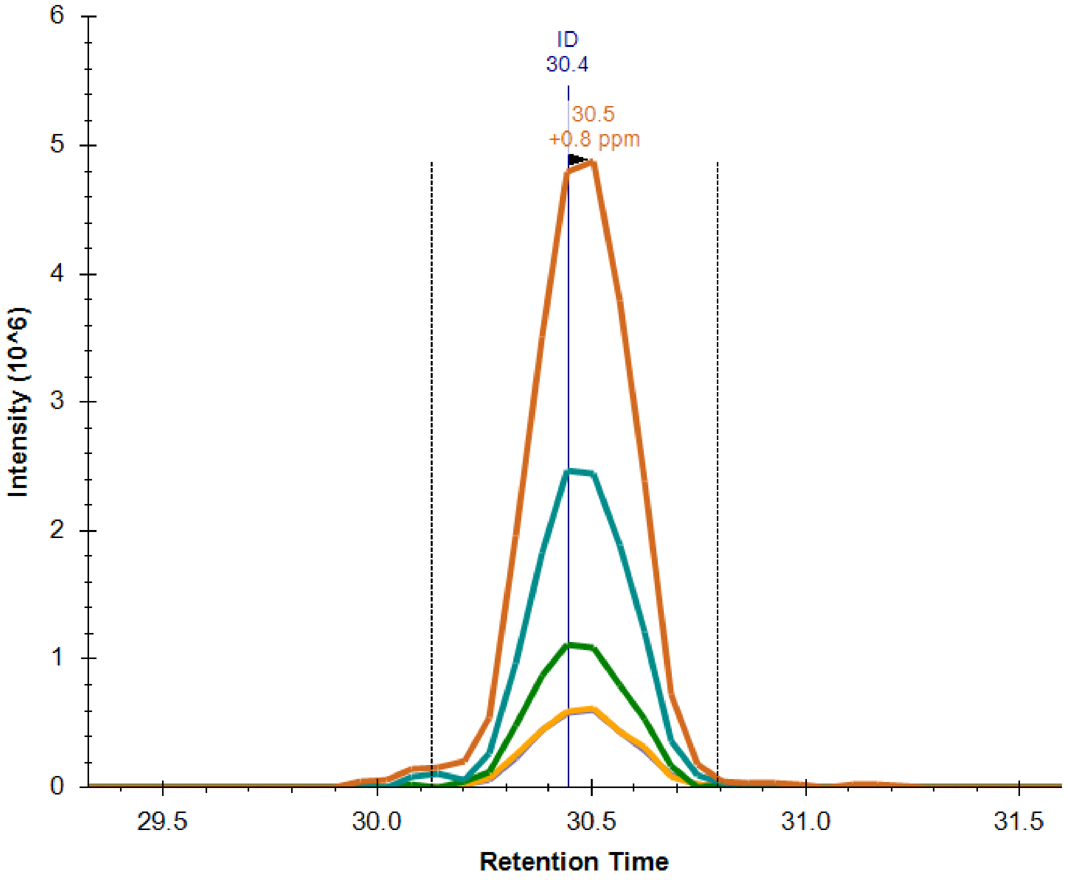


*fig03.png*

🔧 **skyline_set_selection** `elementLocator=Molecule:/sp|P10636|TAU_HUMAN/SGYSSPGSPGTPGSR`

Result

```
Selection set.
```

🔧 **skyline_set_replicate** `replicateName=TZR01`

Result

```
Replicate set to: TZR01
```

🔧 **skyline_get_graph_image** `formId=GraphChromatogram:TZR01, returnFormat=inline`

Result

```
[Image: source: C:\Users\macco\.claude\projects\W--Clean-SMTG-B1-1410-Oct2022-3qtrans\7ca3fa72-89ea-4680-a19c-373d1f79c262\tool-results\mcp-skyline-blob-1793495886034-ur8kf4.png]
```

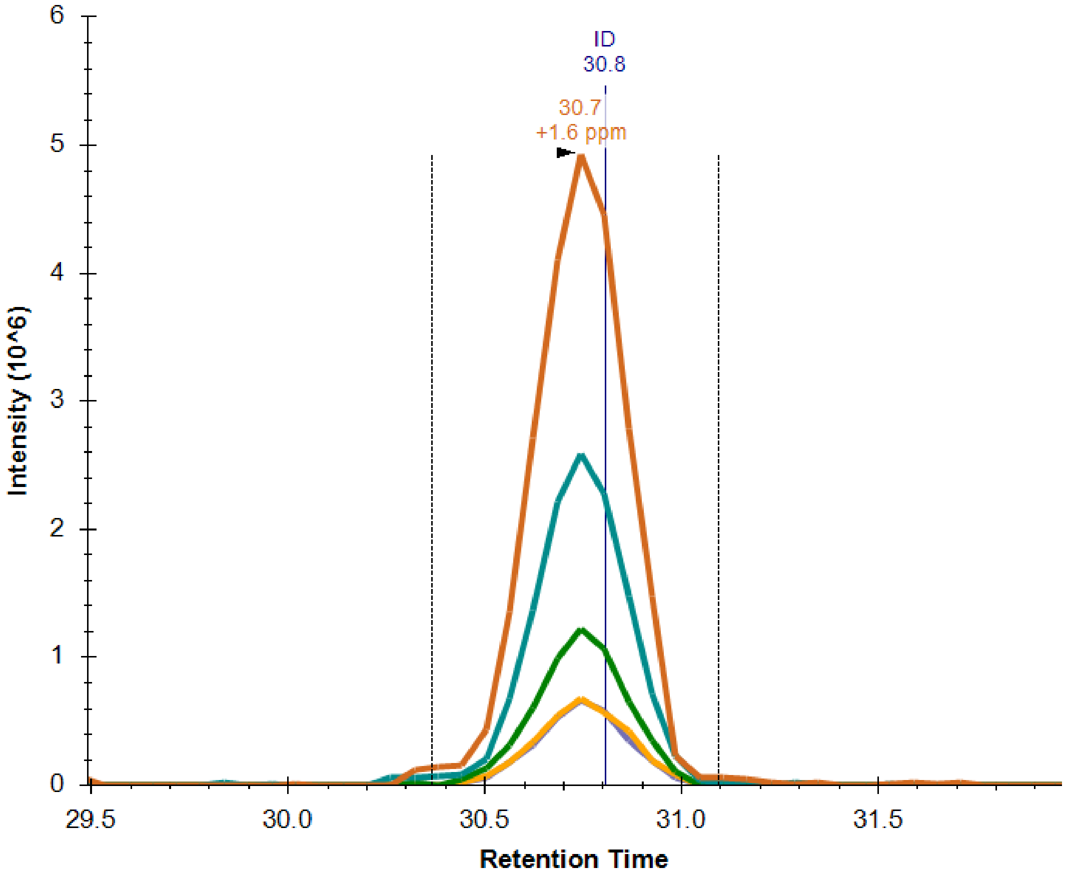


*fig04.png*

**Claude:** Activating the replicate first fixes it (30.7 min, the Tau peak). Re-exporting all 16 that way.

> 🔧 **skyline_get_graph_image** `formId=GraphChromatogram:TZR01, returnFormat=file, filePath=<scratchpad>\tau\TZR01.png`

Result

```
Graph image saved to: <scratchpad>/tau/TZR01.png

Use the Read tool to view this image.
```

> 🔧 **skyline_set_replicate** `replicateName=HADT01`

Result

```
Replicate set to: HADT01
```

> 🔧 **skyline_get_graph_image** `formId=GraphChromatogram:HADT01, returnFormat=file, filePath=<scratchpad>\tau\HADT01.png`

Result

```
Graph image saved to: <scratchpad>/tau/HADT01.png

Use the Read tool to view this image.
```

> 🔧 **skyline_set_replicate** `replicateName=TRPR01`

Result

Replicate set to: TRPR01

> 🔧 **skyline_get_graph_image** formId=GraphChromatogram:TRPR01, returnFormat=file, filePath=<scratchpad>\tau\TRPR01.png

Result

Graph image saved to: <scratchpad>/tau/TRPR01.png

Use the Read tool to view this image.

> 🔧 **skyline_set_replicate** replicateName=TZR02

Result

Replicate set to: TZR02

> 🔧 **skyline_get_graph_image** formId=GraphChromatogram:TZR02, returnFormat=file, filePath=<scratchpad>\tau\TZR02.png

Result

Graph image saved to: <scratchpad>/tau/TZR02.png

Use the Read tool to view this image.

> 🔧 **skyline_set_replicate** replicateName=TZR03

Result

Replicate set to: TZR03

> 🔧 **skyline_get_graph_image** formId=GraphChromatogram:TZR03, returnFormat=file, filePath=<scratchpad>\tau\TZR03.png

Result

Graph image saved to: <scratchpad>/tau/TZR03.png

Use the Read tool to view this image.

> 🔧 **skyline_set_replicate** replicateName=TZR04

Result

Replicate set to: TZR04

> 🔧 **skyline_get_graph_image** formId=GraphChromatogram:TZR04, returnFormat=file, filePath=<scratchpad>\tau\TZR04.png

Result

Graph image saved to: <scratchpad>/tau/TZR04.png

Use the Read tool to view this image.

> 🔧 **skyline_set_replicate** `replicateName=TZR05`

Result

```
Replicate set to: TZR05
```

**Claude:** Re-exporting Tau replicates one at a time (6 of 16 done), then the same for A4.

> 🔧 **skyline_get_graph_image** `formId=GraphChromatogram:TZR05, returnFormat=file, filePath=<scratchpad>\tau\TZR05.png`

Result

```
Graph image saved to: <scratchpad>/tau/TZR05.png

Use the Read tool to view this image.
```

> 🔧 **skyline_set_replicate** `replicateName=TZR06`

Result

```
Replicate set to: TZR06
```

> 🔧 **skyline_get_graph_image** `formId=GraphChromatogram:TZR06, returnFormat=file, filePath=<scratchpad>\tau\TZR06.png`

Result

```
Graph image saved to: <scratchpad>/tau/TZR06.png

Use the Read tool to view this image.
```

> 🔧 **skyline_set_replicate** `replicateName=TZR07`

Result

```
Replicate set to: TZR07
```

> 🔧 **skyline_get_graph_image** `formId=GraphChromatogram:TZR07, returnFormat=file, filePath=<scratchpad>\tau\TZR07.png`

Result

```
Graph image saved to: <scratchpad>/tau/TZR07.png

Use the Read tool to view this image.
```

> 🔧 **skyline_set_replicate** `replicateName=TZR08`

Result

```
Replicate set to: TZR08
```

> 🔧 **skyline_get_graph_image** `formId=GraphChromatogram:TZR08, returnFormat=file, filePath=<scratchpad>\tau\TZR08.png`

Result

```
Graph image saved to: <scratchpad>/tau/TZR08.png

Use the Read tool to view this image.
```

> 🔧 **skyline_set_replicate** `replicateName=TZR09`

Result

```
Replicate set to: TZR09
```

> 🔧 **skyline_get_graph_image** `formId=GraphChromatogram:TZR09, returnFormat=file, filePath=<scratchpad>\tau\TZR09.png`

Result

```
Graph image saved to: <scratchpad>/tau/TZR09.png

Use the Read tool to view this image.
```

> 🔧 **skyline_set_replicate** `replicateName=TZR10`

Result

```
Replicate set to: TZR10
```

> 🔧 **skyline_get_graph_image** `formId=GraphChromatogram:TZR10, returnFormat=file, filePath=<scratchpad>\tau\TZR10.png`

Result

```
Graph image saved to: <scratchpad>/tau/TZR10.png

Use the Read tool to view this image.
```

> 🔧 **skyline_set_replicate** `replicateName=TZR11`

Result

```
Replicate set to: TZR11
```

**Claude:** Still re-exporting Tau (11 of 16), then A4.

> 🔧 **skyline_get_graph_image** `formId=GraphChromatogram:TZR11, returnFormat=file, filePath=<scratchpad>\tau\TZR11.png`

Result

```
Graph image saved to: <scratchpad>/tau/TZR11.png

Use the Read tool to view this image.
```

> 🔧 **skyline_set_replicate** `replicateName=TZR12`

Result

```
Replicate set to: TZR12
```

> 🔧 **skyline_get_graph_image** formId=GraphChromatogram:TZR12, returnFormat=file, filePath=<scratchpad>\tau\TZR12.png

Result

```
Graph image saved to: <scratchpad>/tau/TZR12.png

Use the Read tool to view this image.
```

> 🔧 **skyline_set_replicate** replicateName=TZR13

Result

```
Replicate set to: TZR13
```

> 🔧 **skyline_get_graph_image** formId=GraphChromatogram:TZR13, returnFormat=file, filePath=<scratchpad>\tau\TZR13.png

Result

```
Graph image saved to: <scratchpad>/tau/TZR13.png

Use the Read tool to view this image.
```

> 🔧 **skyline_set_replicate** replicateName=TZR14

Result

```
Replicate set to: TZR14
```

> 🔧 **skyline_get_graph_image** formId=GraphChromatogram:TZR14, returnFormat=file, filePath=<scratchpad>\tau\TZR14.png

Result

```
Graph image saved to: <scratchpad>/tau/TZR14.png

Use the Read tool to view this image.
```

**Claude:** Tau re-export done. Now A4, same way.

> 🔧 **skyline_set_selection** elementLocator=Molecule:/sp|P05067|A4_HUMAN/LVFFAEDVGSNK

Result

```
Selection set.
```

> 🔧 **skyline_set_replicate** replicateName=HADT01

Result

```
Replicate set to: HADT01
```

> 🔧 **skyline_get_graph_image** formId=GraphChromatogram:HADT01, returnFormat=file, filePath=<scratchpad>\a4\HADT01.png

Result

Graph image saved to: <scratchpad>/a4/HADT01.png

Use the Read tool to view this image.

> 🔧 **skyline_set_replicate** replicateName=TRPR01

Result

Replicate set to: TRPR01

> 🔧 **skyline_get_graph_image** formId=GraphChromatogram:TRPR01, returnFormat=file, filePath=<scratchpad>\a4\TRPR01.png

Result

Graph image saved to: <scratchpad>/a4/TRPR01.png

Use the Read tool to view this image.

> 🔧 **skyline_set_replicate** replicateName=TZR01

Result

Replicate set to: TZR01

> 🔧 **skyline_get_graph_image** formId=GraphChromatogram:TZR01, returnFormat=file, filePath=<scratchpad>\a4\TZR01.png

Result

Graph image saved to: <scratchpad>/a4/TZR01.png

Use the Read tool to view this image.

> 🔧 **skyline_set_replicate** replicateName=TZR02

Result

Replicate set to: TZR02

> 🔧 **skyline_get_graph_image** formId=GraphChromatogram:TZR02, returnFormat=file, filePath=<scratchpad>\a4\TZR02.png

Result

Graph image saved to: <scratchpad>/a4/TZR02.png

Use the Read tool to view this image.

> 🔧 **skyline_set_replicate** replicateName=TZR03

Result

Replicate set to: TZR03

**Claude:** A4 re-export in progress (4 of 16).

> 🔧 **skyline_get_graph_image** formId=GraphChromatogram:TZR03, returnFormat=file, filePath=<scratchpad>\a4\TZR03.png

Result

Graph image saved to: <scratchpad>/a4/TZR03.png

Use the Read tool to view this image.

> 🔧 **skyline_set_replicate** replicateName=TZR04

Result

Replicate set to: TZR04

> 🔧 **skyline_get_graph_image** formId=GraphChromatogram:TZR04, returnFormat=file, filePath=<scratchpad>\a4\TZR04.png

Result

Graph image saved to: <scratchpad>/a4/TZR04.png

Use the Read tool to view this image.

> 🔧 **skyline_set_replicate** replicateName=TZR05

Result

Replicate set to: TZR05

> 🔧 **skyline_get_graph_image** formId=GraphChromatogram:TZR05, returnFormat=file, filePath=<scratchpad>\a4\TZR05.png

Result

Graph image saved to: <scratchpad>/a4/TZR05.png

Use the Read tool to view this image.

> 🔧 **skyline_set_replicate** replicateName=TZR06

Result

Replicate set to: TZR06

> 🔧 **skyline_get_graph_image** formId=GraphChromatogram:TZR06, returnFormat=file, filePath=<scratchpad>\a4\TZR06.png

Result

Graph image saved to: <scratchpad>/a4/TZR06.png

Use the Read tool to view this image.

> 🔧 **skyline_set_replicate** replicateName=TZR07

Result

Replicate set to: TZR07

> 🔧 **skyline_get_graph_image** formId=GraphChromatogram:TZR07, returnFormat=file, filePath=<scratchpad>\a4\TZR07.png

Result

Graph image saved to: <scratchpad>/a4/TZR07.png

Use the Read tool to view this image.

> 🔧 **skyline_set_replicate** replicateName=TZR08

Result

Replicate set to: TZR08

> 🔧 **skyline_get_graph_image** formId=GraphChromatogram:TZR08, returnFormat=file, filePath=<scratchpad>\a4\TZR08.png

Result

Graph image saved to: <scratchpad>/a4/TZR08.png

Use the Read tool to view this image.

> 🔧 **skyline_set_replicate** replicateName=TZR09

Result

Replicate set to: TZR09

**Claude:** A4 re-export: 10 of 16 done.

> 🔧 **skyline_get_graph_image** formId=GraphChromatogram:TZR09, returnFormat=file, filePath=<scratchpad>\a4\TZR09.png

Result

Graph image saved to: <scratchpad>/a4/TZR09.png

Use the Read tool to view this image.

> 🔧 **skyline_set_replicate** replicateName=TZR10

Result

Replicate set to: TZR10

> 🔧 **skyline_get_graph_image** formId=GraphChromatogram:TZR10, returnFormat=file, filePath=<scratchpad>\a4\TZR10.png

Result

Graph image saved to: <scratchpad>/a4/TZR10.png

Use the Read tool to view this image.

> 🔧 **skyline_set_replicate** `replicateName=TZR11`

Result

```
Replicate set to: TZR11
```

> 🔧 **skyline_get_graph_image** `formId=GraphChromatogram:TZR11, returnFormat=file, filePath=<scratchpad>\a4\TZR11.png`

Result

```
Graph image saved to: <scratchpad>/a4/TZR11.png

Use the Read tool to view this image.
```

> 🔧 **skyline_set_replicate** `replicateName=TZR12`

Result

```
Replicate set to: TZR12
```

> 🔧 **skyline_get_graph_image** `formId=GraphChromatogram:TZR12, returnFormat=file, filePath=<scratchpad>\a4\TZR12.png`

Result

```
Graph image saved to: <scratchpad>/a4/TZR12.png

Use the Read tool to view this image.
```

> 🔧 **skyline_set_replicate** `replicateName=TZR13`

Result

```
Replicate set to: TZR13
```

> 🔧 **skyline_get_graph_image** `formId=GraphChromatogram:TZR13, returnFormat=file, filePath=<scratchpad>\a4\TZR13.png`

Result

```
Graph image saved to: <scratchpad>/a4/TZR13.png

Use the Read tool to view this image.
```

> 🔧 **skyline_set_replicate** `replicateName=TZR14`

Result

```
Replicate set to: TZR14
```

> 🔧 **skyline_get_graph_image** `formId=GraphChromatogram:TZR14, returnFormat=file, filePath=<scratchpad>\a4\TZR14.png`

Result

```
Graph image saved to: <scratchpad>/a4/TZR14.png

Use the Read tool to view this image.
```

**🔧 skyline_get_report_from_definition**

```json
{
 "select": [
  "ProteinName",
  "PeptideSequence",
  "PrecursorCharge",
  "PrecursorMz",
  "ReplicateName",
  "BestRetentionTime"
 ],
 "filter": [
  {
   "column": "PeptideSequence",
   "op": "equals",
   "value": "SGYSSPGSPGTPGSR"
  }
 ],
 "pivot_replicate": false
}
```

Result

```
Report: Custom
Rows: 16
Columns: ProteinName,PeptideSequence,PrecursorCharge,PrecursorMz,ReplicateName,BestRetentionTime

Preview:
ProteinName,PeptideSequence,PrecursorCharge,PrecursorMz,ReplicateName,BestRetentionTime
sp|P10636|TAU_HUMAN,SGYSSPGSPGTPGSR,2,697.320762,HADT01,30.906404495239258
sp|P10636|TAU_HUMAN,SGYSSPGSPGTPGSR,2,697.320762,TRPR01,30.943965911865234
sp|P10636|TAU_HUMAN,SGYSSPGSPGTPGSR,2,697.320762,TZR01,30.729110717773438
sp|P10636|TAU_HUMAN,SGYSSPGSPGTPGSR,2,697.320762,TZR02,30.552560806274414
sp|P10636|TAU_HUMAN,SGYSSPGSPGTPGSR,2,697.320762,TZR03,30.547695159912109
... (11 more rows)

Full data saved to: C:/Users/macco/AppData/Local/Skyline/mcp/tmp/skyline-report-Custom-20261031-182019.csv
Use the Read tool to explore the full dataset.
```

**🔧 skyline_get_report_from_definition**

```json
{
 "select": [
  "PeptideSequence",
  "FragmentIon",
  "ProductCharge",
  "ProductMz"
 ],
 "filter": [
  {
   "column": "PeptideSequence",
```

```
   "op": "equals",
   "value": "SGYSSPGSPGTPGSR"
  }
 ]
}
```

Result

```
Report: Custom
Rows: 8
Columns: PeptideSequence,FragmentIon,ProductCharge,ProductMz

Preview:
PeptideSequence,FragmentIon,ProductCharge,ProductMz
SGYSSPGSPGTPGSR,precursor,2,697.320762
SGYSSPGSPGTPGSR,precursor [M+1],2,697.822177
SGYSSPGSPGTPGSR,precursor [M+2],2,698.323476
SGYSSPGSPGTPGSR,y10,1,912.45337
SGYSSPGSPGTPGSR,y7,1,671.347114
... (3 more rows)

Full data saved to: C:/Users/macco/AppData/Local/Skyline/mcp/tmp/skyline-report-Custom-20261031-182020.csv
Use the Read tool to explore the full dataset.
```

🔧 **Bash**

```bash
pip install -q python-pptx 2>&1 | tail -2; python -c "import pptx;print(pptx.__version__)"
```

Result

```
[notice] A new release of pip is available: 26.1.2 -> 26.2.2
[notice] To update, run: python.exe -m pip install --upgrade pip
1.0.2
```

**Claude:** Re-export complete. Verifying all 32 are now distinct, and building a contact sheet to confirm each panel shows the right peak.

🔧 **Bash**

```bash
cd "<scratchpad>" && echo "dups: $(md5sum tau/*.png a4/*.png | awk '{print $1}' | sort | uniq -d | wc -l)"; cat C:/Users/macco/AppData/Local/Skyline/mcp/tmp/skyline-report-Custom-20261031-182020.csv C:/Users/macco/AppData/Local/Skyline/mcp/tmp/skyline-report-Custom-20261031-181736.csv; cut -d, -f5,6 C:/Users/macco/AppData/Local/Skyline/mcp/tmp/skyline-report-Custom-20261031-182019.csv | tr '\n' ' '
python - <<'EOF'
from PIL import Image
reps="HADT01 TRPR01 TZR01 TZR02 TZR03 TZR04 TZR05 TZR06 TZR07 TZR08 TZR09 TZR10 TZR11 TZR12 TZR13 TZR14".split()
for p in ["tau","a4"]:
    W,H=360,294
    sheet=Image.new("RGB",(W*4,H*4),"white")
    for i,r in enumerate(reps):
        im=Image.open(f"{p}/{r}.png").convert("RGB").resize((W,H))
        sheet.paste(im,((i%4)*W,(i//4)*H))
```

```
    sheet.save(f"sheet_{p}.png")
EOF
```

Result

```
dups: 0
PeptideSequence,FragmentIon,ProductCharge,ProductMz
SGYSSPGSPGTPGSR,precursor,2,697.320762
SGYSSPGSPGTPGSR,precursor [M+1],2,697.822177
SGYSSPGSPGTPGSR,precursor [M+2],2,698.323476
SGYSSPGSPGTPGSR,y10,1,912.45337
SGYSSPGSPGTPGSR,y7,1,671.347114
SGYSSPGSPGTPGSR,y4,1,416.225208
SGYSSPGSPGTPGSR,y10,2,456.730323
SGYSSPGSPGTPGSR,b3,1,308.124097
PeptideSequence,PrecursorCharge,PrecursorMz,FragmentIon,ProductCharge
LVFFAEDVGSNK,2,663.340435,precursor,2
LVFFAEDVGSNK,2,663.340435,precursor [M+1],2
LVFFAEDVGSNK,2,663.340435,precursor [M+2],2
LVFFAEDVGSNK,2,663.340435,y10,1
LVFFAEDVGSNK,2,663.340435,y8,1
LVFFAEDVGSNK,2,663.340435,y5,1
LVFFAEDVGSNK,2,663.340435,y3,1
ReplicateName,BestRetentionTime HADT01,30.906404495239258 TRPR01,30.943965911865234 TZR01,30.729110717773438 TZR02,30.552560806274414 TZR03,30.547695159912109 TZR04,30.49189567565918 TZR05,30.561283111572266 TZR06,30.607339859008789 TZR07,30.491195678710938 TZR08,30.608207702636719 TZR09,30.79585075378418 TZR10,30.736562728881836 TZR11,30.483831405639648 TZR12,30.718931198120117 TZR13,30.500997543334961 TZR14,30.447290420532227
Shell cwd was reset to W:\Clean-SMTG-B1-1410-Oct2022-3qtrans
```

> 🔧 **Read** `<scratchpad>\sheet_tau.png`

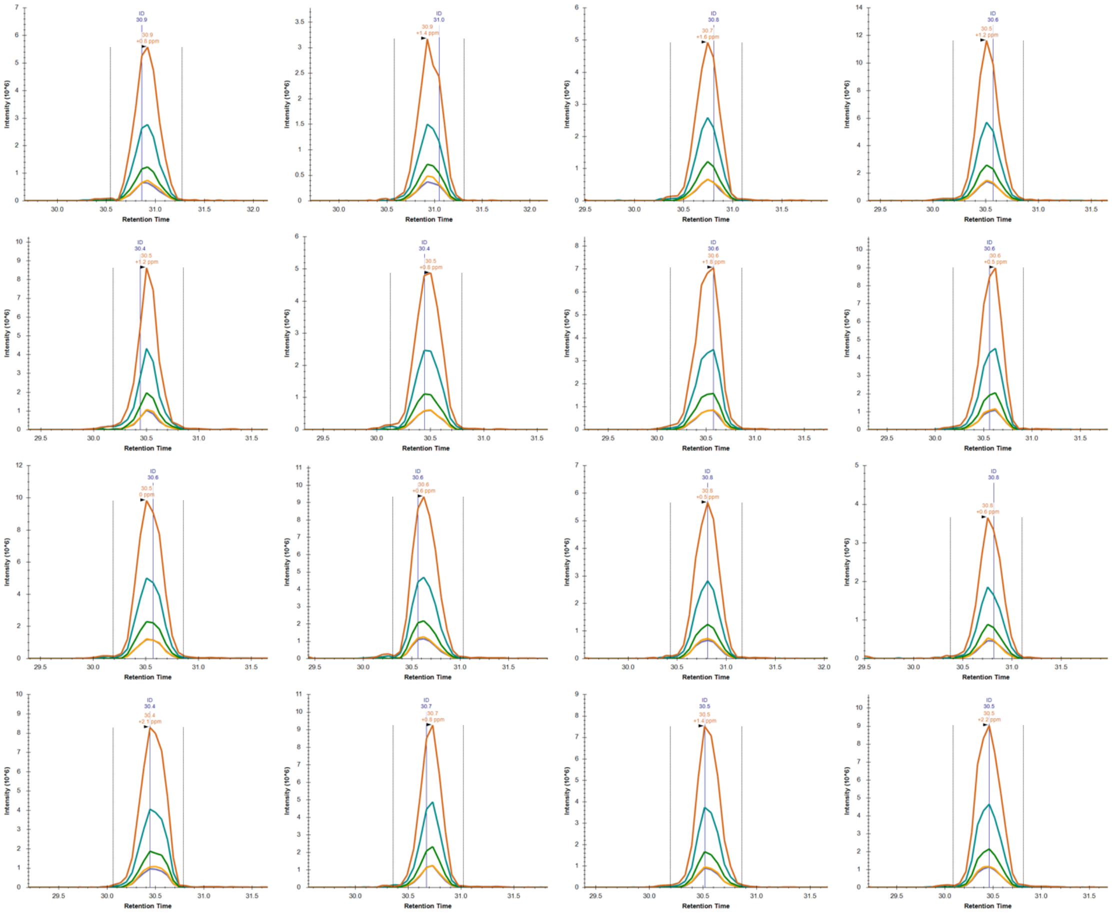


*fig05.png*

🔧 **Read** <scratchpad>\sheet_a4.png

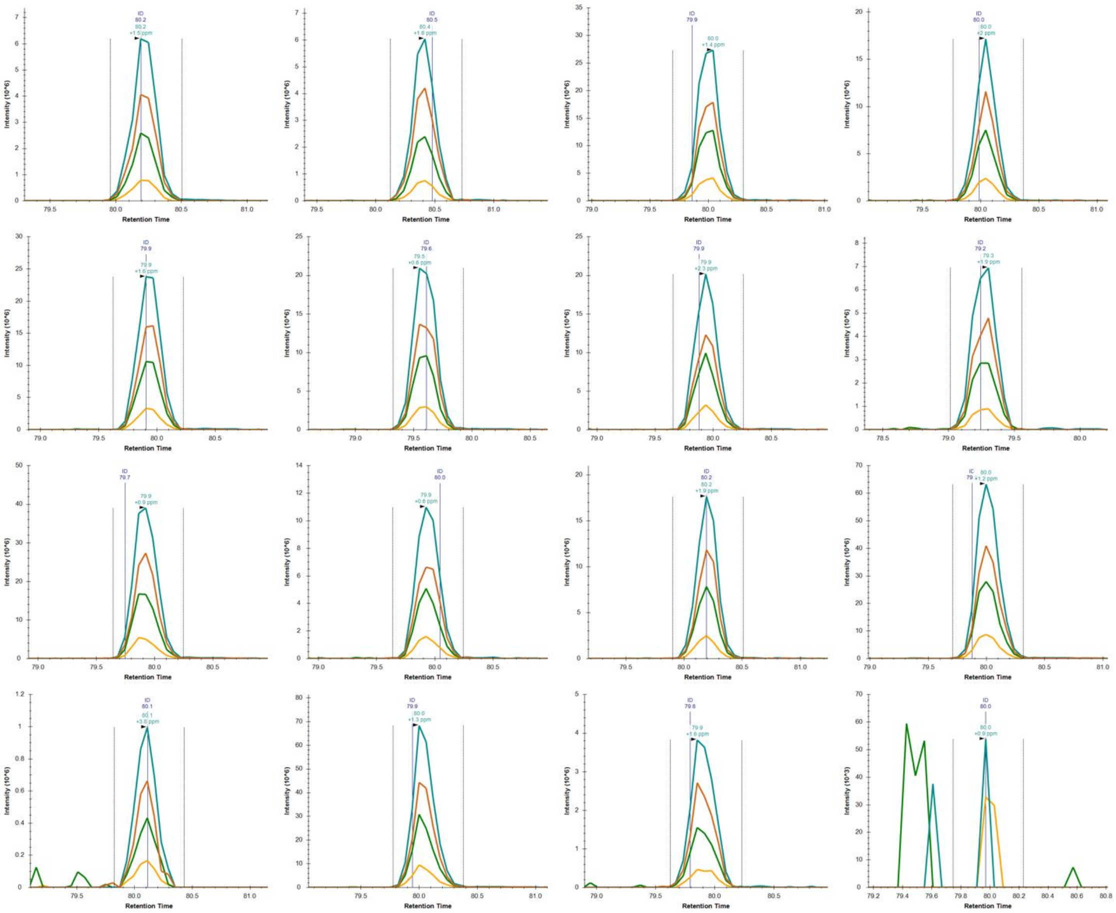


*fig06.png*

> 🔧 **skyline_set_replicate** `replicateName=TZR03`

Result

```
Replicate set to: TZR03
```

> 🔧 **skyline_get_graph_data** `formId=GraphChromatogram:TZR03, filePath=<scratchpad>\a4_TZR03.tsv`

Result

```
Graph data saved to: <scratchpad>/a4_TZR03.tsv

Use the Read tool to examine the data.
```

> 🔧 **skyline_set_selection** `elementLocator=Molecule:/sp|P10636|TAU_HUMAN/SGYSSPGSPGTPGSR`

Result

```
Selection set.
```

> 🔧 **skyline_get_graph_data** `formId=GraphChromatogram:TZR03, filePath=<scratchpad>\tau_TZR03.tsv`

Result

```
Graph data saved to: <scratchpad>/tau_TZR03.tsv

Use the Read tool to examine the data.
```

🔧 **Bash**

```bash
cd "<scratchpad>" && for f in tau_TZR03.tsv a4_TZR03.tsv; do echo "== $f"; head -3 $f; python -c "
import sys
L=open('$f').read().splitlines()
hdr=L[1].split('\t'); rows=[list(map(float,l.split('\t'))) for l in L[3:] if l.strip() and l[0].isdigit()]
for j in range(1,len(hdr)):
    m=max(rows,key=lambda r:r[j]); print(hdr[j], round(m[j]), round(m[0],2))
"; done
```

Result

```
== tau_TZR03.tsv

Retention Time  Intensity   Intensity
    y10 - 912.4534+ y7 - 671.3471+  y4 - 416.2252+  y10 - 456.7303++    b3 - 308.1241+
Intensity 8626140 30.5
Intensity 4323272 30.5
== a4_TZR03.tsv

Retention Time  Intensity   Intensity
    y10 - 1113.5211+    y8 - 819.3843+  y5 - 504.2776+  y3 - 348.1878+
Intensity 16145822 79.97
Intensity 23750264 79.91
Shell cwd was reset to W:\Clean-SMTG-B1-1410-Oct2022-3qtrans
```

🔧 **Bash**

```bash
cd "<scratchpad>" && python - <<'EOF'
for f in ["tau_TZR03.tsv","a4_TZR03.tsv"]:
    L=open(f).read().splitlines()
    names=L[2].split('\t')[1:]
    rows=[]
    for l in L[4:]:
        try: rows.append(list(map(float,l.split('\t'))))
        except: pass
    print(f, len(rows[0]), [(n, round(max(r[j+1] for r in rows)/1e6,2)) for j,n in enumerate(names)])
EOF
```

Result

```
tau_TZR03.tsv 6 [('y10 - 912.4534+', 8.63), ('y7 - 671.3471+', 4.32), ('y4 - 416.2252+', 1.97), ('y10 - 456.7303++', 1.07), ('b3 - 308.1241+', 1.02)]
a4_TZR03.tsv 5 [('y10 - 1113.5211+', 16.15), ('y8 - 819.3843+', 23.75), ('y5 - 504.2776+', 10.6), ('y3 - 348.1878+', 3.3)]
Shell cwd was reset to W:\Clean-SMTG-B1-1410-Oct2022-3qtrans
```

🔧 **update_plan** `advance=true`

Result

```
Plan updated: step 3 of 4 is in progress.
```

🔧 **Bash**

```bash
cd "<scratchpad>" && python - <<'EOF'
from PIL import Image
from collections import Counter
im=Image.open("tau/TZR03.png").convert("RGB")
c=Counter(p for p in im.getdata() if max(p)-min(p)>60)
for col,n in c.most_common(12): print('#%02X%02X%02X'%col, n)
EOF
```

Result

```
<stdin>:4: DeprecationWarning: Image.Image.getdata is deprecated and will be removed in P
illow 14 (2027-10-15). Use get_flattened_data instead.
#D2691E 3345
#008B8B 1337
#008000 792
#FFA500 458
#000080 356
#74BFFF 207
#FFBF74 199
#740000 185
#FFFFBF 181
#0074BF 177
#847D3F 157
#FFE09C 141
Shell cwd was reset to W:\Clean-SMTG-B1-1410-Oct2022-3qtrans
```

🔧 **Bash**

```bash
cd "<scratchpad>" && python -W ignore - <<'EOF'
from PIL import Image
from collections import Counter
im=Image.open("tau/TZR03.png").convert("RGB")
c=Counter(p for p in im.getdata() if p[2]>p[1]+30 and p[0]>p[1]+10 and p[2]>120)
for col,n in c.most_common(5): print('#%02X%02X%02X'%col, n)
EOF
```

Result

```
#D2A1C2 40
#E1D3FF 17
#D9BBE2 17
#480097 11
#9C4880 11
Shell cwd was reset to W:\Clean-SMTG-B1-1410-Oct2022-3qtrans
```

🔧 **Bash**

```bash
cd "<scratchpad>" && python -W ignore - <<'EOF'
from PIL import Image
from collections import Counter
im=Image.open("tau/HADT01.png").convert("RGB").crop((330,440,460,520))
c=Counter(p for p in im.getdata() if max(p)-min(p)>25)
for col,n in c.most_common(10): print('#%02X%02X%02X'%col, n)
EOF
```

Result

```
#008000 471
#FFA500 397
#008B8B 315
#D2691E 220
#7570B3 185
#000080 70
#309830 25
#088408 25
#70B870 23
#BAB7D9 23
Shell cwd was reset to W:\Clean-SMTG-B1-1410-Oct2022-3qtrans
```

🔧 **Write** `<scratchpad>\build_deck.py`

```python
import sys
from pathlib import Path
from pptx import Presentation
from pptx.util import Inches, Pt
from pptx.dml.color import RGBColor
from pptx.enum.text import PP_ALIGN, MSO_ANCHOR
from pptx.enum.shapes import MSO_CONNECTOR

IMG_DIR = Path(sys.argv[1])
OUT = Path(sys.argv[2])

REPS = ["HADT01", "TRPR01"] + [f"TZR{i:02d}" for i in range(1, 15)]

ORANGE, TEAL, GREEN, GOLD, PURPLE = "D2691E", "008B8B", "008000", "FFA500", "7570B3"
INK = RGBColor(0x1F, 0x24, 0x2B)
MUTED = RGBColor(0x5B, 0x63, 0x6E)
RULE = RGBColor(0xC9, 0xCE, 0xD4)

PEPTIDES = [
    dict(
        folder="tau",
        protein="Tau",
        accession="sp|P10636|TAU_HUMAN",
        context="R.SGYSSPGSPGTPGSR.S",
        residues="[512, 526]",
        precursor="m/z 697.3208, 2+",
        rt="30.4–30.9 min",
        legend=[("y10  912.4534+", ORANGE), ("y7  671.3471+", TEAL), ("y4  416.2252+", GREEN),
                ("y10  456.7303++", GOLD), ("b3  308.1241+", PURPLE)],
    ),
    dict(
        folder="a4",
        protein="A4 (APP)",
        accession="sp|P05067|A4_HUMAN",
        context="K.LVFFAEDVGSNK.G",
        residues="[688, 699]",
        precursor="m/z 663.3404, 2+",
        rt="79.3–80.5 min",
        legend=[("y10  1113.5211+", ORANGE), ("y8  819.3843+", TEAL), ("y5  504.2776+", G
```

```python
REEN),
                ("y3  348.1878+", GOLD)],
    ),
]


def add_text(slide, x, y, w, h, runs, align=PP_ALIGN.LEFT, anchor=MSO_ANCHOR.TOP):
    """runs: list of paragraphs, each a list of (text, size, bold, color) tuples."""
    tb = slide.shapes.add_textbox(Inches(x), Inches(y), Inches(w), Inches(h))
    tf = tb.text_frame
    tf.word_wrap = True
    tf.margin_left = tf.margin_right = tf.margin_top = tf.margin_bottom = 0
    tf.vertical_anchor = anchor
    for i, para in enumerate(runs):
        p = tf.paragraphs[0] if i == 0 else tf.add_paragraph()
        p.alignment = align
        for text, size, bold, color in para:
            r = p.add_run()
            r.text = text
            r.font.name = "Calibri"
            r.font.size = Pt(size)
            r.font.bold = bold
            r.font.color.rgb = color
    return tb


prs = Presentation()
prs.slide_width = Inches(13.333)
prs.slide_height = Inches(7.5)
blank = prs.slide_layouts[6]

# Grid geometry: images are ~723 x 588 px (aspect 1.23)
GRID_X, GRID_Y = 3.85, 0.2
CELL_H = 1.775
CELL_W = CELL_H * 723 / 588
GAP_X, GAP_Y = 0.06, 0.06

for pep in PEPTIDES:
    s = prs.slides.add_slide(blank)

    # Left info panel
    add_text(s, 0.4, 0.45, 3.2, 0.5, [[(pep["protein"], 28, True, INK)]])
    add_text(s, 0.4, 1.0, 3.2, 0.3, [[(pep["accession"], 12, False, MUTED)]])
    add_text(s, 0.4, 1.45, 3.3, 0.9, [
        [(pep["context"], 17, True, INK)],
        [("residues " + pep["residues"], 13, False, MUTED)],
    ])
    add_text(s, 0.4, 2.45, 3.2, 0.7, [
        [("Precursor  ", 12, True, INK), (pep["precursor"], 12, False, INK)],
        [("Apex RT  ", 12, True, INK), (pep["rt"], 12, False, INK)],
    ])

    line = s.shapes.add_connector(MSO_CONNECTOR.STRAIGHT, Inches(0.4), Inches(3.3), Inche
s(3.5), Inches(3.3))
```

```python
    line.line.color.rgb = RULE
    line.line.width = Pt(0.75)

    add_text(s, 0.4, 3.45, 3.2, 0.3, [[("Fragment ions (DIA)", 12, True, INK)]])
    y = 3.82
    for label, hexcol in pep["legend"]:
        sw = s.shapes.add_connector(MSO_CONNECTOR.STRAIGHT, Inches(0.42), Inches(y + 0.11), Inches(0.82), Inches(y + 0.11))
        sw.line.color.rgb = RGBColor.from_string(hexcol)
        sw.line.width = Pt(3)
        add_text(s, 0.95, y, 2.6, 0.25, [[(label, 12, False, INK)]])
        y += 0.3

    add_text(s, 0.4, 6.35, 3.3, 0.9, [
        [("SMTG batch 1, PXD034525", 10, False, MUTED)],
        [("doi:10.1038/s41597-023-02057-7", 10, False, MUTED)],
        [("Dotted lines: integration bounds. ID: library RT.", 10, False, MUTED)],
    ], anchor=MSO_ANCHOR.BOTTOM)

    # 4 x 4 grid of XICs
    for i, rep in enumerate(REPS):
        r, c = divmod(i, 4)
        x = GRID_X + c * (CELL_W + GAP_X)
        y = GRID_Y + r * (CELL_H + GAP_Y)
        s.shapes.add_picture(str(IMG_DIR / pep["folder"] / f"{rep}.png"), Inches(x), Inches(y),
                             Inches(CELL_W), Inches(CELL_H))
        add_text(s, x + CELL_W - 0.95, y + 0.03, 0.9, 0.25, [[(rep, 11, True, INK)]], align=PP_ALIGN.RIGHT)

prs.save(OUT)
print("saved", OUT)
```

Result

```
File created successfully at: <scratchpad>\build_deck.py (file state is current in your context — no need to Read it back)
```

🔧 **skyline_get_report_from_definition**



```json
{
 "select": [
  "ReplicateName",
  "BestRetentionTime",
  "TotalArea"
 ],
 "filter": [
  {
   "column": "PeptideSequence",
   "op": "equals",
   "value": "LVFFAEDVGSNK"
  }
 ],
 "pivot_replicate": false
}
```

Result

```
Report: Custom
Rows: 16
Columns: ReplicateName,BestRetentionTime,TotalArea

Preview:
ReplicateName,BestRetentionTime,TotalArea
HADT01,80.201629638671875,1142061824
TRPR01,80.4266357421875,1140659840
TZR01,79.999038696289063,6447710208
TZR02,80.0044937133789,3457347328
TZR03,79.925224304199219,5135943680
... (11 more rows)

Full data saved to: <scratchpad>/a4_rt.csv
Use the Read tool to explore the full dataset.
```

🔧 **Edit** `<scratchpad>\build_deck.py`

```diff
- GRID_X, GRID_Y = 3.85, 0.2
- CELL_H = 1.775
+ GRID_X, GRID_Y = 3.85, 0.15
+ CELL_H = 1.75
```

Result

```
The file <scratchpad>\build_deck.py has been updated successfully. (file state is current
 in your context — no need to Read it back)
```

🔧 **Bash**

```bash
cd "<scratchpad>" && cat a4_rt.csv | awk -F, 'NR>1{printf "%s %.2f %.2e\n",$1,$2,$3}'
```

Result

```
HADT01 80.20 1.14e+09
TRPR01 80.43 1.14e+09
TZR01 80.00 6.45e+09
TZR02 80.00 3.46e+09
TZR03 79.93 5.14e+09
TZR04 79.62 4.64e+09
TZR05 79.90 4.36e+09
TZR06 79.26 1.44e+09
TZR07 79.88 9.57e+09
TZR08 79.94 2.39e+09
TZR09 80.21 3.33e+09
TZR10 79.95 1.59e+10
TZR11 80.07 2.02e+08
TZR12 80.02 1.49e+10
TZR13 79.87 8.80e+08
TZR14 79.81 3.44e+07
Shell cwd was reset to W:\Clean-SMTG-B1-1410-Oct2022-3qtrans
```

**Claude:** Building the deck and rendering it to check the layout.

🔧 **Bash** (error)

```
S="<scratchpad>"; sed -i 's/rt="79.3–80.5 min"/rt="79.3–80.4 min"/' "$S/build_deck.py" && python -I "$S/build_deck.py" "$S" "W:/Clean-SMTG-B1-1410-Oct2022-3qtrans/XICs_Tau_A4_SMTG-B1.pptx" && (command -v soffice || ls "/c/Program Files/LibreOffice/program/soffice.exe" 2>&1)
```

Result

```
Exit code 2
saved W:\Clean-SMTG-B1-1410-Oct2022-3qtrans\XICs_Tau_A4_SMTG-B1.pptx
ls: cannot access '/c/Program Files/LibreOffice/program/soffice.exe': No such file or directory
```

**Claude:** No LibreOffice here, so I’ll try rendering through PowerPoint itself.

🔧 **PowerShell**

```
$out = "<scratchpad>\render"
New-Item -ItemType Directory -Force $out | Out-Null
$app = New-Object -ComObject PowerPoint.Application
$p = $app.Presentations.Open("W:\Clean-SMTG-B1-1410-Oct2022-3qtrans\XICs_Tau_A4_SMTG-B1.pptx", $true, $false, $false)
$i = 1; foreach ($s in $p.Slides) { $s.Export("$out\slide$i.png", "PNG", 2000, 1125); $i++ }
$p.Close(); $app.Quit()
Get-ChildItem $out | Select-Object Name, Length
```

Result

```
Name       Length
----       ------
slide1.png 391213
slide2.png 391395
```

🔧 **Read** `<scratchpad>\render\slide1.png`

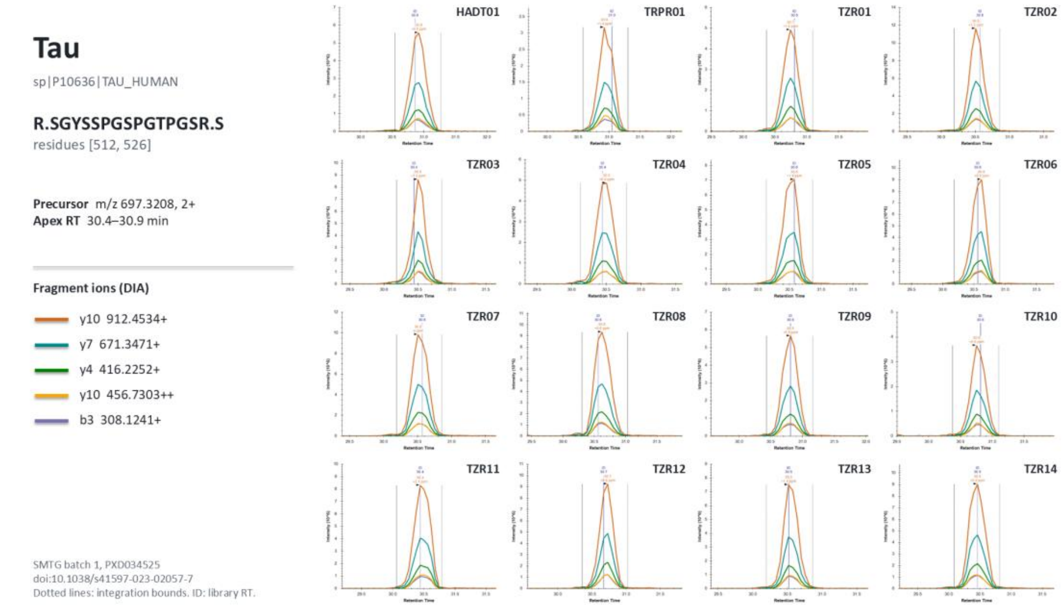


*fig07.png*

🔧 **Read** `<scratchpad>\render\slide2.png`

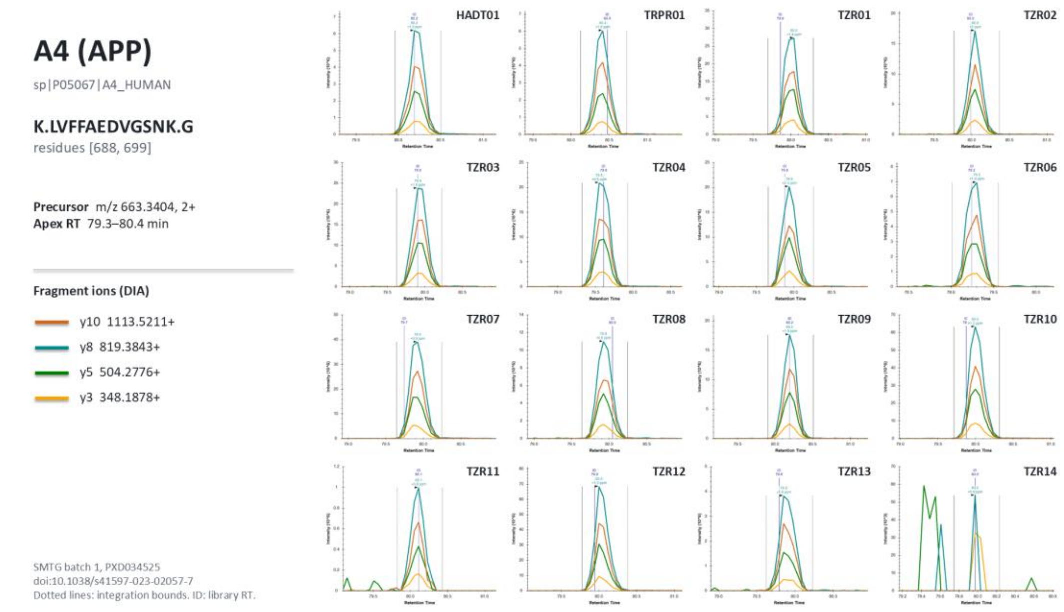


*fig08.png*

**Claude:** Both slides render cleanly. One fix: the “ID” marker in Skyline shows the peptide-search identification time, not a library RT, so I’m correcting that footnote.

🔧 **Edit** `<scratchpad>\build_deck.py`

```
- "Dotted lines: integration bounds. ID: library RT."
+ "Dotted lines: integration bounds. ID: search identification RT."
```

Result

```
The file <scratchpad>\build_deck.py has been updated successfully.
```

🔧 **Bash**

```
S="<scratchpad>"; python -I "$S/build_deck.py" "$S" "W:/Clean-SMTG-B1-1410-Oct2022-3qtrans/XICs_Tau_A4_SMTG-B1.pptx" && grep -c "search identification" "$S/build_deck.py"
```

Result

```
saved W:\Clean-SMTG-B1-1410-Oct2022-3qtrans\XICs_Tau_A4_SMTG-B1.pptx
1
```

🔧 **wrap_up**

```
The two-slide deck is saved in the project folder. Each slide has a 4×4 grid of Skyline XICs for all 16 replicates, labeled by replicate, with a fragment-ion color legend. The images were checked against Skyline's retention times. A4 is very weak in TZR14.
```

Result

```
Nothing is pending, so the app draws no box; the recap is the session's status. Your closing message is your answer to the user: write it now, as the last thing you say this turn.
```

🔧 **SendUserFile** `files=["W:/Clean-SMTG-B1-1410-Oct2022-3qtrans/XICs_Tau_A4_SMTG-B1.pptx"], status=normal, display=attach`

Result

```
1 file delivered to user.
```

**Claude:**

I’ve made the deck: XICs_Tau_A4_SMTG-B1.pptx. It has two 16:9 slides, each with a 4×4 grid of the Skyline chromatogram images for all 16 replicates (HADT01, TRPR01, then TZR01–TZR14). Each panel has its replicate name in the corner.

- **Slide 1, Tau:** R.SGYSSPGSPGTPGSR.S [512, 526] from sp|P10636|TAU_HUMAN, precursor m/z 697.3208 (2+), peak apex at 30.4–30.9 min. The legend gives the five fragment ions: y10+, y7, y4, y10++ and b3.
- **Slide 2, A4:** K.LVFFAEDVGSNK.G [688, 699] from sp|P05067|A4_HUMAN, precursor m/z 663.3404 (2+), peak apex at 79.3–80.4 min. The legend gives four fragment ions: y10, y8, y5 and y3.

A side panel on each slide shows the peptide details, the ion color legend (the colors match Skyline’s) and a short source note with PXD034525 and the paper’s DOI.

**Problem I caught and fixed:** my first export pass was wrong. Chromatogram tabs that were hidden behind others didn’t redraw, so 10 of the 16 Tau images actually showed a different peptide. I re-exported every replicate after making it the active one. I then confirmed all 32 images are distinct, and every peak matches the apex retention time Skyline reports for that peptide and replicate.

**Worth knowing before you show it:** - **TZR14, A4:** signal is roughly 1000× weaker than the other replicates (y-axis in 10^3 rather than 10^6), and the trace is mostly noise outside the integration window. - **TZR11, A4:** also low, with a peak area about 10× below most of the others. - **Y-axes:** Skyline scales each panel on its own, so the panels can’t be compared by height. If you want comparable heights, the images would need re-exporting with a shared y-axis.

Skyline is still open on the Tau peptide with TZR03 as the active replicate, and the document wasn’t changed.

---

#### Final slides

Rendered from the saved deck with PowerPoint after the session ended.

### Tau

sp|P10636|TAU_HUMAN

**R.SGYSSPGSPGTPGSR.S**
residues [512, 526]

**Precursor** m/z 697.3208, 2+
**Apex RT** 30.4–30.9 min

**Fragment ions (DIA)**

- y10 912.4534+
- y7 671.3471+
- y4 416.2252+
- y10 456.7303++
- b3 308.1241+

SMTG batch 1, PXD034525
doi:10.1038/s41597-023-02057-7
Dotted lines: integration bounds. ID: search identification RT.

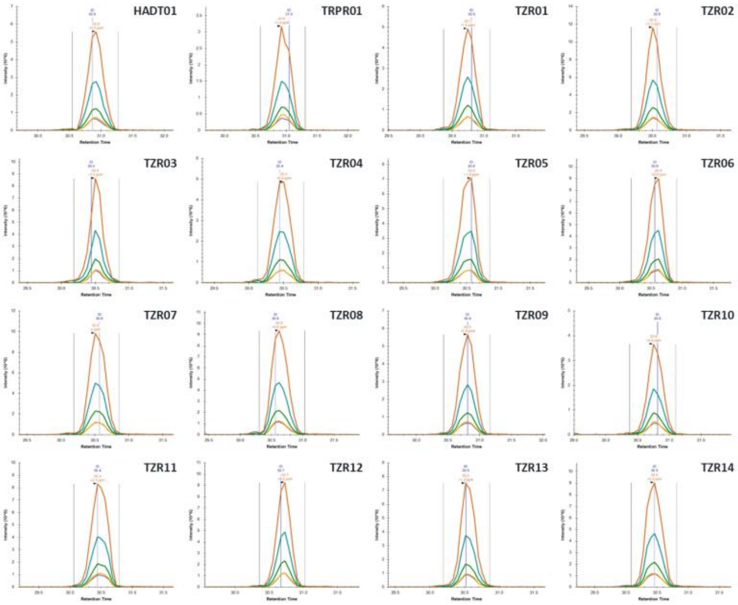


*Final slide 1*

### A4 (APP)

sp|P05067|A4_HUMAN

**K.LVFFAEDVGSNK.G**
residues [688, 699]

**Precursor** m/z 663.3404, 2+
**Apex RT** 79.3–80.4 min

**Fragment ions (DIA)**

- y10 1113.5211+
- y8 819.3843+
- y5 504.2776+
- y3 348.1878+

SMTG batch 1, PXD034525
doi:10.1038/s41597-023-02057-7
Dotted lines: integration bounds. ID: search identification RT.

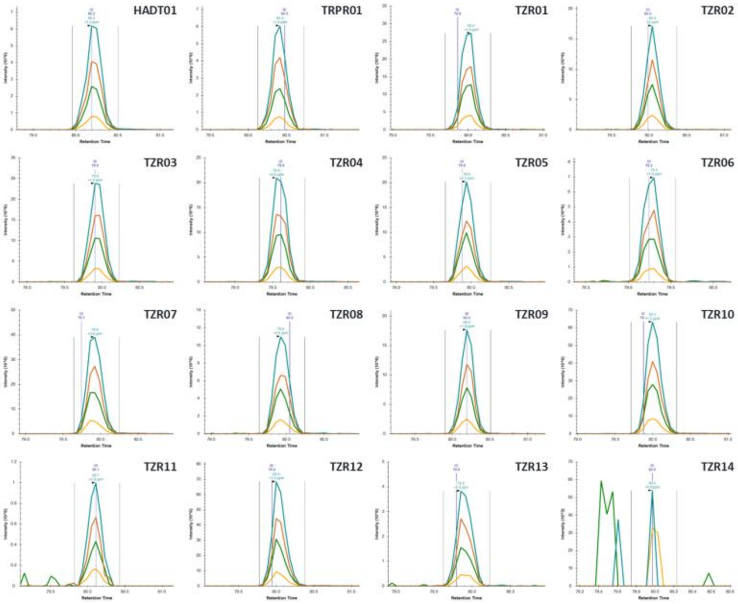


*Final slide 2*

### Supporting Note S2. Complete Session Transcript for Use Case 2

The complete Claude Code session for Use Case 2 (Mag-Net-enriched EV fraction versus unfractionated plasma), exported from the client’s session log; only this heading and paragraph were added. The first user message is the only instruction given for the analysis; the second answers an optional follow-up the client offered after the analysis was complete. Tool names beginning `skyline_` are calls to the Skyline AI Connector; the others are tools built into the client. The Skyline report exports, the analysis and figure scripts, the result tables, and the client’s own summary of the session are provided alongside this note.

#### Chat transcript: EV-SAXN vs Total-SAXN differential analysis (PXD042947)

- **Session:** Claude Code (Opus 5.5), started 2026-10-31 21:50
- **Skyline document:** `W:\EV vs PAC Total Plasma-Multiple Beads-EncV2score_2023-04-23_17-28-52\EV vs PAC Total Plasma-Multiple Beads-EncV2score.sky`
- **Deliverable:** `differential_analysis\EV_vs_Total_volcano_enrichr.png` (also PDF and SVG), with the scripts and result tables
- **Conventions:** <scratchpad> stands for the session’s temporary folder (`C:\Users\macco\AppData\Local\Temp\claude\W--EV-vs-PAC-Total-Plasma-Multiple-Beads-EncV2score-2023-04-23-17-28-52\3acadfe3-e711-4468-a549-41bd63f48185\scratchpad`). Tool results longer than 40 lines are cut short. The model’s internal reasoning is not part of the saved transcript and is not shown. Images that appeared in the chat are saved in `chat_transcript_figures/`; the final figure is shown at the end.

---

#### User (2026-10-31 21:50)

I would like to perform a differential analysis of the data in the active skyline document. Please generate a report in Skyline that contains each of the protein quantities normalized by the TIC. Using python with a virtual environment installed in this folder. Perform a moderated t-test between the protein abundance of the EV-SAXN replicates (EV Enriched Particles) and the Total-SAXN (total Plasma) quantities using https://github.com/uw-maccosslab/proteomics-toolkit. Make a publication quality figure that has a volcano plot of these differences on the left and on the right shows an Enrichr analysis of proteins enriched in the EV SAXN samples.

🔧 **update_plan**

```
{
 "items": [
  {
   "content": "Inspect Skyline document and folder",
   "status": "in_progress"
  },
  {
   "content": "Create TIC-normalized protein report in Skyline",
   "status": "pending"
  },
  {
   "content": "Set up Python venv with proteomics-toolkit",
   "status": "pending"
  },
  {
   "content": "Run moderated t-test EV vs Total",
```

```json
   "status": "pending"
  },
  {
   "content": "Run Enrichr on EV-enriched proteins",
   "status": "pending"
  },
  {
   "content": "Build volcano + Enrichr figure",
   "status": "pending"
  }
 ],
 "scope": "first_task"
}
```

Result

```
Plan shown (6 steps).
```

> 🔧 **ToolSearch**

```json
{
 "query": "select:mcp__skyline__skyline_get_document_path,mcp__skyline__skyline_get_document_status,mcp__skyline__skyline_get_replicate_names,mcp__skyline__skyline_add_report,mcp__skyline__skyline_get_report,mcp__skyline__skyline_get_report_doc_topics,mcp__skyline__skyline_get_report_doc_topic,mcp__skyline__skyline_get_report_from_definition,mcp__skyline__skyline_get_document_settings,mcp__skyline__skyline_get_settings_list_names,mcp__skyline__skyline_get_settings_list_item,mcp__skyline__skyline_run_command",
 "max_results": 12
}
```

Result

```
(loaded 12 tool definitions)
```

> 🔧 **PowerShell** List project folder and check Python

```powershell
Get-ChildItem -Force | Select-Object Mode,Length,LastWriteTime,Name | Format-Table -AutoSize; python --version; where.exe python
```

Result

```
Mode  Length     LastWriteTime         Name
----  ------     -------------         ----
d--h-            10/31/2026 9:37:02 PM .venv
d----            10/31/2026 9:37:02 PM prism_output
-a--- 721767925  4/23/2023 5:28:44 PM  EV vs PAC Total Plasma-Multiple Beads-EncV2score.sky
-a--- 19770      4/23/2023 5:28:48 PM  EV vs PAC Total Plasma-Multiple Beads-EncV2score.sky.view
-a--- 1782783976 1/2/2023 4:26:22 PM   EV vs PAC Total Plasma-Multiple Beads-EncV2score.skyd
-a--- 628194     4/23/2023 5:28:44 PM  EV vs PAC Total Plasma-Multiple Beads-EncV2score.skyl
-a--- 625111040  1/1/2023 7:13:56 PM   EV-Beads-SAXN-EV vs HydN-EV vs HydA-EV vs SAXN-Plasma vs HydN-Plasma.elib
-a--- 23620360   1/1/2023 7:13:56 PM   EV-Beads-SAXN-EV vs HydN-EV vs HydA-EV vs SAXN-Plasma vs HydN-Plasma.elibc
```

```
Python 3.12.10
C:\Users\macco\AppData\Local\Programs\Python\Python312\python.exe
C:\Users\macco\AppData\Local\Microsoft\WindowsApps\python.exe
```

🔧 **skyline_get_document_status**

Result

```
Document Path: W:/EV vs PAC Total Plasma-Multiple Beads-EncV2score_2023-04-23_17-28-52/EV
 vs PAC Total Plasma-Multiple Beads-EncV2score.sky
Document Type: proteomic
Proteins/Lists: 4685
Peptides: 41755
Precursors: 41755
Transitions: 369236
Replicates: 15
Has Unsaved Changes: False
```

🔧 **skyline_get_replicate_names**

Result

```
EV13_SAXN_12mz_10
EV14_SAXN_12mz_17
EV15_SAXN_12mz_31
EV16_HydN_12mz_11
EV17_HydN_12mz_16
EV18_HydN_12mz_33
EV19_HydA_12mz_12
EV20_HydA_12mz_18
EV21_HydA_12mz_29
Total01_SAXN_12mz_41
Total02_SAXN_12mz_39
Total03_SAXN_12mz_37
Total04_HydN_12mz_42
Total05_HydN_12mz_38
Total06_HydN_12mz_40
```

🔧 **PowerShell** Inspect existing venv and prism_output folders

```powershell
Get-ChildItem .venv, prism_output -Force | Select-Object FullName,Length,LastWriteTime |
Format-Table -AutoSize; & .\.venv\Scripts\python.exe -m pip list 2>&1 | Select-Object -Fi
rst 60; git --version
```

Result

```
FullName
                          Leng

                          th
--------
                          ----
W:\EV vs PAC Total Plasma-Multiple Beads-EncV2score_2023-04-23_17-28-52\.venv\Lib

W:\EV vs PAC Total Plasma-Multiple Beads-EncV2score_2023-04-23_17-28-52\.venv\Scripts

W:\EV vs PAC Total Plasma-Multiple Beads-EncV2score_2023-04-23_17-28-52\prism_output\pris
```

```
m_run_20261031_131540.log 129…

ResourceUnavailable: Program 'python.exe' failed to run: An error occurred trying to star
t process 'W:\EV vs PAC Total Plasma-Multiple Beads-EncV2score_2023-04-23_17-28-52\.venv\
Scripts\python.exe' with working directory 'W:\EV vs PAC Total Plasma-Multiple Beads-EncV
2score_2023-04-23_17-28-52'. The system cannot find the file specified.At line:1 char:415
+ … able -AutoSize; & .\.venv\Scripts\python.exe -m pip list 2>&1 | Selec …
+                   ~~~~~~~~~~~~~~~~~~~~~~~~~~~~~~~~~~~~~~~~~~~~~.
git version 2.55.0.windows.1
```

🔧 **PowerShell** (error) Look inside venv and prism log

```powershell
Get-ChildItem .venv -Recurse -Force | Select-Object -First 30 FullName,Length | Format-Ta
ble -AutoSize; Get-Content prism_output\prism_run_20261031_131540.log -TotalCount 40
```

Result

```
Exit code 1
FullName
--------

W:\EV vs PAC Total Plasma-Multiple Beads-EncV2score_2023-04-23_17-28-52\.venv\Lib

W:\EV vs PAC Total Plasma-Multiple Beads-EncV2score_2023-04-23_17-28-52\.venv\Scripts

W:\EV vs PAC Total Plasma-Multiple Beads-EncV2score_2023-04-23_17-28-52\.venv\Lib\site-pa
ckages
W:\EV vs PAC Total Plasma-Multiple Beads-EncV2score_2023-04-23_17-28-52\.venv\Lib\site-pa
ckages\__pycache__
W:\EV vs PAC Total Plasma-Multiple Beads-EncV2score_2023-04-23_17-28-52\.venv\Lib\site-pa
ckages\_duckdb-stubs
W:\EV vs PAC Total Plasma-Multiple Beads-EncV2score_2023-04-23_17-28-52\.venv\Lib\site-pa
ckages\sklearn
W:\EV vs PAC Total Plasma-Multiple Beads-EncV2score_2023-04-23_17-28-52\.venv\Lib\site-pa
ckages\skyline_prism
W:\EV vs PAC Total Plasma-Multiple Beads-EncV2score_2023-04-23_17-28-52\.venv\Lib\site-pa
ckages\skyline_prism-26.4.4.d…
W:\EV vs PAC Total Plasma-Multiple Beads-EncV2score_2023-04-23_17-28-52\.venv\Lib\site-pa
ckages\statsmodels
W:\EV vs PAC Total Plasma-Multiple Beads-EncV2score_2023-04-23_17-28-52\.venv\Lib\site-pa
ckages\tzdata
W:\EV vs PAC Total Plasma-Multiple Beads-EncV2score_2023-04-23_17-28-52\.venv\Lib\site-pa
ckages\tzdata-2026.6.dist-info
W:\EV vs PAC Total Plasma-Multiple Beads-EncV2score_2023-04-23_17-28-52\.venv\Lib\site-pa
ckages\urllib3
W:\EV vs PAC Total Plasma-Multiple Beads-EncV2score_2023-04-23_17-28-52\.venv\Lib\site-pa
ckages\urllib3-2.8.0.dist-info
W:\EV vs PAC Total Plasma-Multiple Beads-EncV2score_2023-04-23_17-28-52\.venv\Lib\site-pa
ckages\wrapt
W:\EV vs PAC Total Plasma-Multiple Beads-EncV2score_2023-04-23_17-28-52\.venv\Lib\site-pa
ckages\xgboost
W:\EV vs PAC Total Plasma-Multiple Beads-EncV2score_2023-04-23_17-28-52\.venv\Lib\site-pa
ckages\yaml
W:\EV vs PAC Total Plasma-Multiple Beads-EncV2score_2023-04-23_17-28-52\.venv\Lib\site-pa
ckages\sklearn\__pycache__
W:\EV vs PAC Total Plasma-Multiple Beads-EncV2score_2023-04-23_17-28-52\.venv\Lib\site-pa
```

```
ckages\sklearn\_build_utils
W:\EV vs PAC Total Plasma-Multiple Beads-EncV2score_2023-04-23_17-28-52\.venv\Lib\site-pa
ckages\sklearn\_loss
W:\EV vs PAC Total Plasma-Multiple Beads-EncV2score_2023-04-23_17-28-52\.venv\Lib\site-pa
ckages\sklearn\covariance
W:\EV vs PAC Total Plasma-Multiple Beads-EncV2score_2023-04-23_17-28-52\.venv\Lib\site-pa
ckages\sklearn\cross_decompos…
W:\EV vs PAC Total Plasma-Multiple Beads-EncV2score_2023-04-23_17-28-52\.venv\Lib\site-pa
ckages\sklearn\datasets
W:\EV vs PAC Total Plasma-Multiple Beads-EncV2score_2023-04-23_17-28-52\.venv\Lib\site-pa
ckages\sklearn\decomposition
W:\EV vs PAC Total Plasma-Multiple Beads-EncV2score_2023-04-23_17-28-52\.venv\Lib\site-pa
ckages\sklearn\ensemble
W:\EV vs PAC Total Plasma-Multiple Beads-EncV2score_2023-04-23_17-28-52\.venv\Lib\site-pa
ckages\sklearn\experimental
W:\EV vs PAC Total Plasma-Multiple Beads-EncV2score_2023-04-23_17-28-52\.venv\Lib\site-pa
ckages\sklearn\externals
W:\EV vs PAC Total Plasma-Multiple Beads-EncV2score_2023-04-23_17-28-52\.venv\Lib\site-pa
ckages\sklearn\feature_extrac…
W:\EV vs PAC Total Plasma-Multiple Beads-EncV2score_2023-04-23_17-28-52\.venv\Lib\site-pa
ckages\sklearn\feature_select…
W:\EV vs PAC Total Plasma-Multiple Beads-EncV2score_2023-04-23_17-28-52\.venv\Lib\site-pa
ckages\sklearn\frozen
W:\EV vs PAC Total Plasma-Multiple Beads-EncV2score_2023-04-23_17-28-52\.venv\Lib\site-pa
ckages\sklearn\gaussian_proce…

Get-Content: Access to the path 'W:\EV vs PAC Total Plasma-Multiple Beads-EncV2score_2023
-04-23_17-28-52\prism_output\prism_run_20261031_131540.log' is denied.
```

🔧 **PowerShell** Check running Python processes and venv scripts

```
Get-Process python*, prism* -ErrorAction SilentlyContinue | Select-Object Id,ProcessName,
StartTime,Path | Format-Table -AutoSize; Get-ChildItem .venv\Scripts -Force | Select-Obje
ct Name,Length; Test-Path .venv\pyvenv.cfg; Get-Date
```

Result

```
Id ProcessName StartTime              Path
   -- ----------- ---------              ----
95656 python      10/29/2026 10:10:00 PM C:\Users\macco\AppData\Local\Programs\Python\Pyt
hon312\python.exe



Name       Length
----       ------
pip.exe    108455
prism.exe  108403
python.exe 274424
False
                1
```

🔧 **skyline_get_report_doc_topic** `topic=Protein Result`

Result

```
Protein

Name    Description Type
Protein Protein Protein
ProteinName Protein Name as defined or entered into Skyline (in some cases in conjunction
 with the accession number)    Text
ProteinDescription  When proteins are imported into Skyline through public FASTA sequence
 files, a Protein Description is provided. You can see the Protein Description also when 
you hover over the protein name in the peptide tree view. Text
ProteinAccession    Protein Accession   Text
ProteinPreferredName    Protein Preferred Name  Text
ProteinGene Protein Gene    Text
ProteinSpecies  Protein Species Text
ProteinSequence When proteins are imported into Skyline through public FASTA sequence fil
es the full protein sequence is accessible. You can see the protein sequence also when yo
u hover over the protein name in the peptide tree view.   Text
AutoSelectPeptides  If true, then Skyline will automatically add or remove peptides based
 on the Peptide Settings Filter.   True/False
ProteinSequenceCoverage The fraction of amino acids in the protein sequence which could b
e part of one or more of the sequences of the child peptides.  Number
ProteinNote A free text note associated with the protein by clicking Edit Note on the Edi
t menu Text
ProteinLocator  Unique identifier of the protein within the document. This begins with "M
oleculeGroup:" and usually ends with the protein name but may have additional attributes 
if the protein name is not unique within the document.    Text
```

🔧 **skyline_get_document_settings** `filePath=<scratchpad>\doc_settings.xml`

Result

```
Document settings saved to: <scratchpad>/doc_settings.xml
Use the Read tool to examine the settings XML.
```

🔧 **Bash** Clone proteomics-toolkit to scratchpad and read README

```bash
cd "<scratchpad>" && git clone --depth 1 https://github.com/uw-maccosslab/proteomics-tool
kit.git 2>&1 | tail -2 && ls proteomics-toolkit && cat proteomics-toolkit/README.md | hea
d -150
```

Result

```
Cloning into 'proteomics-toolkit'...
CLAUDE.md
LICENSE
README.md
docs
proteomics_toolkit
pyproject.toml
release-notes
tests
uv.lock
# Proteomics Analysis Toolkit

[![CI](https://github.com/uw-maccosslab/proteomics-toolkit/actions/workflows/ci.yml/badge.
svg)](https://github.com/uw-maccosslab/proteomics-toolkit/actions/workflows/ci.yml)
[![PyPI version](https://img.shields.io/pypi/v/proteomics-toolkit)](https://pypi.org/proj
ect/proteomics-toolkit/)
```

```
[![Python](https://img.shields.io/pypi/pyversions/proteomics-toolkit)](https://pypi.org/project/proteomics-toolkit/)
[![License](https://img.shields.io/pypi/l/proteomics-toolkit)](https://github.com/uw-maccosslab/proteomics-toolkit/blob/main/LICENSE)

A Python toolkit for analyzing mass spectrometry-based proteomics data, supporting both Skyline CSV and PRISM parquet workflows.

## Features

### Core Analysis Modules
- **data_import**: Load Skyline CSV, PRISM parquet, or DIA-NN `pg_matrix.tsv` data, handle batch suffixes, manage sample metadata
- **preprocessing**: Protein identifier parsing, sample classification, data quality assessment
- **normalization**: Seven normalization methods (median, VSN, quantile, MAD, z-score, RLR, LOESS)
- **statistical_analysis**: Differential protein analysis — t-tests, Wilcoxon, Mann-Whitney, mixed-effects, moderated linear model with empirical-Bayes variance shrinkage (by default limma-trend with peptide count at protein level and limma-trend otherwise; global / DEqMS)
- **visualization**: Publication-ready plots — volcano, PCA, box plots, heatmaps, correlation, trajectories, bi-clustered sample clustermaps, UMAP, PCA loadings
- **enrichment**: Gene set enrichment via Enrichr API
- **temporal_clustering**: K-means clustering of temporal protein trends
- **classification**: Binary classification with cross-validation, SHAP interpretability, multi-class permutation importance; recursive feature elimination with cross-validation, per-feature stability selection, and a permutation null (`run_rfecv_stability`)
- **regression**: Nested cross-validated ElasticNet regression for continuous outcomes, with per-feature stability selection and a permutation null (`run_elasticnet_regression`)
- **marker_discovery**: Descriptive marker-discovery metrics and silhouette-driven k-means clustering for low-n designs
- **multivariate**: PERMANOVA variance partitioning on sample-by-sample distance matrices
- **validation**: Metadata/data consistency checking with diagnostic reports
- **export**: Standardized result export with timestamped configs

## Installation

### With `uv` (recommended)

… (121 more lines not shown)
```

🔧 **Bash** Read Skyline workflow docs and quant settings

```bash
S="<scratchpad>"; sed -n 150,260p "$S/proteomics-toolkit/README.md"; echo ----; grep -o '<peptide_quantification[^>]*>' "$S/doc_settings.xml"; grep -o 'normalization[^ >]*' "$S/doc_settings.xml" | head; ls "$S/proteomics-toolkit/docs" "$S/proteomics-toolkit/proteomics_toolkit"
```

Result

```
)

# 2. Process sample names
sample_columns = ptk.data_import.identify_sample_columns(protein_data, metadata)
```

```
cleaned_names = ptk.clean_sample_names(sample_columns)

# 3. Parse annotations and filter
processed_data = ptk.parse_protein_identifiers(protein_data)

# 4. Normalize (skip for PRISM — already normalized)
normalized = ptk.median_normalize(processed_data, sample_columns=list(cleaned_names.values()))

# 5. QC plots
ptk.plot_box_plot(normalized, list(cleaned_names.values()), sample_metadata)
ptk.plot_pca(normalized, list(cleaned_names.values()), sample_metadata)
```

#### Statistical Analysis

All statistical analyses use `StatisticalConfig` + `run_comprehensive_statistical_analysis()`.

##### Unpaired comparison (two independent groups)

```python
config = ptk.StatisticalConfig()
config.analysis_type = 'unpaired'
# Options: 'welch_t', 'mann_whitney', 'moderated_linear_model'
config.statistical_test_method = 'welch_t'
config.group_column = 'Group'
config.group_labels = ['Control', 'Treatment']
config.log_transform_before_stats = 'auto'
config.validate()

results = ptk.run_comprehensive_statistical_analysis(
    data, sample_metadata, config, protein_annotations=annot
)
```

For small sample sizes, prefer empirical Bayes variance shrinkage: set `config.statistical_test_method = 'moderated_linear_model'` and choose a `config.moderation` prior, by the names Skyline-PRISM uses. Left unset it is … (106 more lines not shown)

</details>

> 🔧 **skyline_get_report_doc_topics**

<details><summary>Result</summary>

Name ColumnCount Protein 12 ProteinResults 8 Peptides 38 PeptideResults 34 Precursors 46 PrecursorResults 72 PrecursorResultsSummary 25 Transitions 29 TransitionResults 120 TransitionResultsSummary 19 Replicate 21 AuditLog 12

</details>

> 🔧 **Bash** Check quant settings and toolkit Skyline import docs

```bash
S="<scratchpad>"; grep -o '<peptide_quantification[^>]*' "$S/doc_settings.xml"; grep -n -
```

```
i 'abundance\|ProteinAbundance\|Protein Result' "$S/proteomics-toolkit/docs/02-data-impor
t.md" | head -30
```

Result

```
(Bash completed with no output)
```

> 🔧 **skyline_get_report_doc_topic** `topic=ProteinResults`

Result

```
ProteinResults

Name    Description Type
ProteinResults  Protein Results KeyValuePair`2
ReplicateIndex  Replicate Index Number
ReplicateName   The replicate name assigned to the data during import.  Text
FileIndex   File Index  Number
ProteinAbundance    A number representing the abundance of the molecule list. Usually the
 sum of the transition peak areas, but may be different depending on the normalization me
thod specified in the Molecule Quantification settings.   Number
ProteinAbundanceRaw A number representing the abundance of the molecule list. Usually the
 sum of the transition peak areas, but may be different depending on the normalization me
thod specified in the Molecule Quantification settings. Available even when missing data 
impacts comparisons between replicates.  Number
ProteinAbundanceStrict  A number representing the abundance of the molecule list. Usually
 the sum of the transition peak areas, but may be different depending on the normalizatio
n method specified in the Molecule Quantification settings. Unavailable when missing data
 impacts comparisons between replicates. Number
ProteinAbundanceMessage Warning if missing data impacts comparisons of "Protein Abundance
" between replicates   Text
```

> 🔧 **Bash** Show TIC setting lines and toolkit import docs

```
S="<scratchpad>"; grep -n 'tic' "$S/doc_settings.xml" | head; sed -n 1,200p "$S/proteomic
s-toolkit/docs/02-data-import.md"
```

Result

```
14:      <static_modifications>
15:        <static_modification name="Carbamidomethyl (C)" aminoacid="C" formula="H3C2NO"
 unimod_id="4" short_name="CAM" />
16:      </static_modifications>
19:    <quantification weighting="none" fit="none" normalization="tic" ms_level="2" />
142:    <group_comparison name="Bead Comparison" control_annotation="Group" control_value
="PAC Total Plasma-Hydroxyl" case_value="Particle-SAX" avg_tech_replicates="false" normal
ization_method="tic" summarization_method="averaging" confidence_level="95" per_protein="
true">
# Data Import

[← Back to overview](01-overview.md)

Three input formats are supported out of the box:

- [Skyline CSV](#skyline-csv) - legacy v1-style workflow
- [PRISM parquet](#prism-parquet) - recommended for batch-corrected data
- [DIA-NN pg_matrix.tsv](#dia-nn-pg_matrixtsv) - DIA-NN protein-group matrix
```

````
## Skyline CSV

```python
protein_data, metadata, peptide_data = ptk.load_skyline_data(
    protein_file  = 'proteins.csv',
    metadata_file = 'metadata.csv',
    peptide_file  = 'peptides.csv',   # optional
)

### Identify sample columns and parse protein annotations
sample_columns = ptk.data_import.identify_sample_columns(protein_data, metadata)
protein_data   = ptk.preprocessing.parse_protein_identifiers(protein_data)
protein_data   = ptk.preprocessing.parse_gene_and_description(protein_data)

### Strip common prefix from sample names and match to metadata
cleaned_names   = ptk.clean_sample_names(sample_columns, common_prefix=None)
sample_metadata = ptk.data_import.match_samples_to_metadata(cleaned_names, metadata)

### Rename columns in protein_data to match cleaned names
protein_data    = protein_data.rename(columns=cleaned_names)
sample_columns  = list(cleaned_names.values())
````

## PRISM parquet

… (92 more lines not shown)

````
</details>

**Claude:** The document already uses TIC normalization (Peptide Settings › Quantification), so Skyline's `ProteinAbundance` is the TIC-normalized protein quantity. Creating the report now.

> 🔧 **update_plan** `advance=true`

<details><summary>Result</summary>
````

Plan updated: step 2 of 6 is in progress.

````
</details>

> 🔧 **skyline_add_report** `reportDefinitionJson={"name": "Protein Abundance TIC Normalized", "select": ["ProteinName", "ProteinAccession", "ProteinPreferredName", "ProteinGene", "ProteinDescription", "ReplicateName", "ProteinAbundance"], "pivot_replicate": true}`

<details><summary>Result</summary>
````

Report ‘Protein Abundance TIC Normalized’ added.

````
</details>
````
````

> 🔧 **PowerShell** Create output folder for analysis

```powershell
New-Item -ItemType Directory -Force "differential_analysis" | Out-Null; "ok"
```

Result

```
ok
```

> 🔧 **skyline_get_report** `reportName=Protein Abundance TIC Normalized, filePath=W:\EV vs PAC Total Plasma-Multiple Beads-EncV2score_2023-04-23_17-28-52\differential_analysis\protein_abundance_tic_normalized.csv`

Result

```
Report: Protein Abundance TIC Normalized
Rows: 4821
Columns: ProteinName,ProteinAccession,ProteinPreferredName,ProteinGene,ProteinDescription,EV13_SAXN_12mz_10 ReplicateName,EV13_SAXN_12mz_10 ProteinAbundance,EV14_SAXN_12mz_17 ReplicateName,EV14_SAXN_12mz_17 ProteinAbundance,EV15_SAXN_12mz_31 ReplicateName,EV15_SAXN_12mz_31 ProteinAbundance,EV16_HydN_12mz_11 ReplicateName,EV16_HydN_12mz_11 ProteinAbundance,EV17_HydN_12mz_16 ReplicateName,EV17_HydN_12mz_16 ProteinAbundance,EV18_HydN_12mz_33 ReplicateName,EV18_HydN_12mz_33 ProteinAbundance,EV19_HydA_12mz_12 ReplicateName,EV19_HydA_12mz_12 ProteinAbundance,EV20_HydA_12mz_18 ReplicateName,EV20_HydA_12mz_18 ProteinAbundance,EV21_HydA_12mz_29 ReplicateName,EV21_HydA_12mz_29 ProteinAbundance,Total01_SAXN_12mz_41 ReplicateName,Total01_SAXN_12mz_41 ProteinAbundance,Total02_SAXN_12mz_39 ReplicateName,Total02_SAXN_12mz_39 ProteinAbundance,Total03_SAXN_12mz_37 ReplicateName,Total03_SAXN_12mz_37 ProteinAbundance,Total04_HydN_12mz_42 ReplicateName,Total04_HydN_12mz_42 ProteinAbundance,Total05_HydN_12mz_38 ReplicateName,Total05_HydN_12mz_38 ProteinAbundance,Total06_HydN_12mz_40 ReplicateName,Total06_HydN_12mz_40 ProteinAbundance

Preview:
ProteinName,ProteinAccession,ProteinPreferredName,ProteinGene,ProteinDescription,EV13_SAXN_12mz_10 ReplicateName,EV13_SAXN_12mz_10 ProteinAbundance,EV14_SAXN_12mz_17 ReplicateName,EV14_SAXN_12mz_17 ProteinAbundance,EV15_SAXN_12mz_31 ReplicateName,EV15_SAXN_12mz_31 ProteinAbundance,EV16_HydN_12mz_11 ReplicateName,EV16_HydN_12mz_11 ProteinAbundance,EV17_HydN_12mz_16 ReplicateName,EV17_HydN_12mz_16 ProteinAbundance,EV18_HydN_12mz_33 ReplicateName,EV18_HydN_12mz_33 ProteinAbundance,EV19_HydA_12mz_12 ReplicateName,EV19_HydA_12mz_12 ProteinAbundance,EV20_HydA_12mz_18 ReplicateName,EV20_HydA_12mz_18 ProteinAbundance,EV21_HydA_12mz_29 ReplicateName,EV21_HydA_12mz_29 ProteinAbundance,Total01_SAXN_12mz_41 ReplicateName,Total01_SAXN_12mz_41 ProteinAbundance,Total02_SAXN_12mz_39 ReplicateName,Total02_SAXN_12mz_39 ProteinAbundance,Total03_SAXN_12mz_37 ReplicateName,Total03_SAXN_12mz_37 ProteinAbundance,Total04_HydN_12mz_42 ReplicateName,Total04_HydN_12mz_42 ProteinAbundance,Total05_HydN_12mz_38 ReplicateName,Total05_HydN_12mz_38 ProteinAbundance,Total06_HydN_12mz_40 ReplicateName,Total06_HydN_12mz_40 ProteinAbundance
sp|A6NIH7|U119B_HUMAN,A6NIH7,U119B_HUMAN,UNC119B,Protein unc-119 homolog B OS=Homo sapiens OX=9606 GN=UNC119B PE=1 SV=1,EV13_SAXN_12mz_10,6.5099E+6,EV14_SAXN_12mz_17,5.4582E+6,EV15_SAXN_12mz_31,1.0112E+7,EV16_HydN_12mz_11,3.6435E+6,EV17_HydN_12mz_16,3.5227E+6,EV18_HydN_12mz_33,2.8596E+6,EV19_HydA_12mz_12,3.9377E+6,EV20_HydA_12mz_18,3.1389E+6,EV21_HydA_12mz_29,3.2324E+6,Total01_SAXN_12mz_41,1.2598E+7,Total02_SAXN_12mz_39,7.3225E+6,Total03_SAXN_12mz_37,2.0184E+6,Total04_HydN_12mz_42,3.6630E+6,Total05_HydN_12mz_38,2.5608E+6,Total06_HydN_12mz_40,2.3846E+6
sp|O15194|CTDSL_HUMAN,O15194,CTDSL_HUMAN,CTDSPL,CTD small phosphatase-like protein OS=Homo sapiens OX=9606 GN=CTDSPL PE=1 SV=2,EV13_SAXN_12mz_10,8.4444E+7,EV14_SAXN_12mz_17,7.0848E+7,EV15_SAXN_12mz_31,6.9655E+7,EV16_HydN_12mz_11,2.7772E+7,EV17_HydN_12mz_16,2.5981E+7,EV18_HydN_12mz_33,1.8258E+7,EV19_HydA_12mz_12,2.6330E+7,EV20_HydA_12mz_18,3.0748E+7,EV21_
```

```
HydA_12mz_29,2.4961E+7,Total01_SAXN_12mz_41,2.3027E+7,Total02_SAXN_12mz_39,2.4396E+7,Tota
l03_SAXN_12mz_37,1.5081E+7,Total04_HydN_12mz_42,3.5115E+8,Total05_HydN_12mz_38,1.2606E+8,
Total06_HydN_12mz_40,3.9161E+7
sp|O95445|APOM_HUMAN,O95445,APOM_HUMAN,APOM,Apolipoprotein M OS=Homo sapiens OX=9606 GN=A
POM PE=1 SV=2,EV13_SAXN_12mz_10,4.1781E+8,EV14_SAXN_12mz_17,3.9835E+8,EV15_SAXN_12mz_31,4.
2821E+8,EV16_HydN_12mz_11,8.0010E+8,EV17_HydN_12mz_16,7.9072E+8,EV18_HydN_12mz_33,8.2617E
+8,EV19_HydA_12mz_12,7.0653E+8,EV20_HydA_12mz_18,6.9504E+8,EV21_HydA_12mz_29,7.1705E+8,To
tal01_SAXN_12mz_41,2.5931E+9,Total02_SAXN_12mz_39,2.4560E+9,Total03_SAXN_12mz_37,2.3966E+
9,Total04_HydN_12mz_42,2.7057E+9,Total05_HydN_12mz_38,2.5505E+9,Total06_HydN_12mz_40,2.96
56E+9
sp|P02748|CO9_HUMAN,P02748,CO9_HUMAN,C9,Complement component C9 OS=Homo sapiens OX=9606 G
N=C9 PE=1 SV=2,EV13_SAXN_12mz_10,8.7238E+9,EV14_SAXN_12mz_17,7.9921E+9,EV15_SAXN_12mz_31,
7.8451E+9,EV16_HydN_12mz_11,2.9553E+10,EV17_HydN_12mz_16,2.9245E+10,EV18_HydN_12mz_33,2.7
105E+10,EV19_HydA_12mz_12,2.6333E+10,EV20_HydA_12mz_18,2.4347E+10,EV21_HydA_12mz_29,2.458
1E+10,Total01_SAXN_12mz_41,1.3385E+9,Total02_SAXN_12mz_39,1.2704E+9,Total03_SAXN_12mz_37,
1.3119E+9,Total04_HydN_12mz_42,1.3860E+9,Total05_HydN_12mz_38,1.3439E+9,Total06_HydN_12mz
_40,1.4530E+9
sp|P21281|VATB2_HUMAN,P21281,VATB2_HUMAN,ATP6V1B2,"V-type proton ATPase subunit B, brain 
isoform OS=Homo sapiens OX=9606 GN=ATP6V1B2 PE=1 SV=3",EV13_SAXN_12mz_10,2.7795E+8,EV14_S
AXN_12mz_17,2.4853E+8,EV15_SAXN_12mz_31,2.3854E+8,EV16_HydN_12mz_11,8.7861E+7,EV17_HydN_1
2mz_16,9.6247E+7,EV18_HydN_12mz_33,8.5113E+7,EV19_HydA_12mz_12,1.0744E+8,EV20_HydA_12mz_1
8,1.0459E+8,EV21_HydA_12mz_29,1.0389E+8,Total01_SAXN_12mz_41,6.3849E+7,Total02_SAXN_12mz_
39,6.1474E+7,Total03_SAXN_12mz_37,7.0748E+7,Total04_HydN_12mz_42,1.4556E+7,Total05_HydN_1
2mz_38,6.6756E+7,Total06_HydN_12mz_40,5.3399E+7
... (4816 more rows)

Full data saved to: W:/EV vs PAC Total Plasma-Multiple Beads-EncV2score_2023-04-23_17-28-
52/differential_analysis/protein_abundance_tic_normalized.csv
Use the Read tool to explore the full dataset.
```

**Claude:** Report saved in Skyline as **Protein Abundance TIC Normalized** and exported. Now setting up the venv and installing the toolkit.

> 🔧 **update_plan** `advance=true`

Result

```
Plan updated: step 3 of 6 is in progress.
```

> 🔧 **PowerShell** Create venv and install proteomics-toolkit

```powershell
py -3.12 -m venv venv 2>&1; if (-not $?) { python -m venv venv }; .\venv\Scripts\python.e
xe -m pip install -q --upgrade pip 2>&1 | Select-Object -Last 2; .\venv\Scripts\python.ex
e -m pip install -q "git+https://github.com/uw-maccosslab/proteomics-toolkit.git" adjustT
ext 2>&1 | Select-Object -Last 5; .\venv\Scripts\python.exe -c "import proteomics_toolkit
 as p; print(p.__version__)"
```

Result

```
Actual environment location may have moved due to redirects, links or junctions.
  Requested location: "W:\EV vs PAC Total Plasma-Multiple Beads-EncV2score_2023-04-23_17-
28-52\venv\Scripts\python.exe"
  Actual location:    "\\maccoss-nas\home\EV vs PAC Total Plasma-Multiple Beads-EncV2scor
e_2023-04-23_17-28-52\venv\Scripts\python.exe"
26.9.0
```

> 🔧 **skyline_get_report_from_definition**

```json
{
 "select": [
  "ProteinName",
  "PeptideModifiedSequence"
 ]
}
```

Result

```
Report: Custom
Rows: 41755
Columns: ProteinName,PeptideModifiedSequence

Preview:
ProteinName,PeptideModifiedSequence
sp|A6NIH7|U119B_HUMAN,YQFTPAFLR
sp|A6NIH7|U119B_HUMAN,LMIENPYETR
sp|O15194|CTDSL_HUMAN,EDEGRLPGAGEK
sp|O15194|CTDSL_HUMAN,ASQC[+57]NVSLKK
sp|O15194|CTDSL_HUMAN,QVIPIPSPPAK
... (41750 more rows)

Full data saved to: W:/EV vs PAC Total Plasma-Multiple Beads-EncV2score_2023-04-23_17-28-52/differential_analysis/protein_peptides.csv
Use the Read tool to explore the full dataset.
```

**Claude:** Toolkit 26.9.0 installed in `venv\`. Reading the stats and enrichment API before writing the analysis script.

> 🔧 **Bash** Read moderated model and enrichment docs

```bash
S="<scratchpad>/proteomics-toolkit"; grep -n -A60 -i '^## Moderated linear model\|^### Moderated' "$S/docs/06-statistical-analysis.md" | head -120; echo =====; cat "$S/docs/08-enrichment.md" | head -150
```

Result

```
141:## Moderated linear model
142-
143-**Use case:** Small sample sizes (fewer than ~6 replicates per group)
144-where raw per-feature t-statistics are under-powered. A single entry
145-point `run_moderated_linear_model` runs the Smyth per-feature OLS fit
146-and applies one of six empirical-Bayes variance priors selected via
147-`config.moderation`, by the names Skyline-PRISM's `prism differential --prior`
148-uses, so one setting means the same prior in both tools (underscores are
149-accepted for the hyphens; the toolkit's earlier `'limma'` and `'deqms'` still
150-work, with a warning, as `'global'` and `'peptide-count'`). Left unset - the
151-default - it is chosen by level, as in Skyline-PRISM:
152-`'limma-trend-intensity-n-peptides'` when the data carry each protein's peptide
153-count (`config.peptide_count_column`, PRISM's `n_peptides`), and `'limma-trend'`
154-otherwise. The run prints which it used, and `test_method` records it.
155-
156-| Moderation | Prior shape | When to pick |
157-|---|---|---|
158-| `"limma-trend"` *(default without peptide counts)* | limma's `eBayes(trend=TRUE)`: a natural-spline curve of the residual `log(variance)` on each feature's mean log abundan
```

```
ce (`AveExpr`), fitted to the design's own residuals, with the prior df estimated around 
it. | The default at peptide level, and for protein-level data without a peptide-count co
lumn. Calibrated at every intensity in every design tested ([below](#why-limma-trend-repl
aced-the-intensity-trend)). Pinned to R limma. It does not use peptide counts, and in sim
ulation and on a serum cohort it tilted by them ([below](#does-the-peptide-count-stage-fi
x-it)). |
159-| `"limma-trend-intensity-n-peptides"` *(default with peptide counts; protein level o
nly)* | limma-trend with log peptide count as a second covariate: the residual `log(varia
nce)` is regressed on a spline of `AveExpr` plus a spline of `log(peptide count)`, all fi
tted to the design's own residuals. | The default for protein-level data with a peptide-c
ount column; it matters most in small designs. Calibrated by intensity and by peptide cou
nt in simulation and on two cohorts ([below](#limma-trend-with-peptide-count-protein-leve
l-only)). Refuses peptide-level input. Pinned to R limma. |
160-| `"global"` | Single global prior (Smyth 2004). | Use when the variance-intensity tr
end is flat, or as a conservative baseline. |
161-| `"peptide-count"` *(protein level only)* | Prior conditioned on peptide count alone
 (Zhu et al. 2020). | Calibrated by peptide count but tilted by intensity, in simulation 
and on a serum cohort ([below](#does-the-peptide-count-stage-fix-it)); see also the cavea
t below. Refuses peptide-level input, with the same checks as `limma-trend-intensity-n-pe
ptides`. |
162-| `"intensity-peptide-trend"` *(deprecated)* | Additive two-stage LOWESS: `log(var) =
 f1(log mean intensity) + f2(log peptide count)`, the shape from groups of samples and th
e level fitted to the residuals. | Only to reproduce an earlier result; it warns when use
d. The peptide stage keeps the intensity trend's tilt and, from the pools, adds one by pe
ptide count ([below](#does-the-peptide-count-stage-fix-it)). |
163-| `"intensity-trend"` *(deprecated)* | LOWESS of `log(variance)` on `log(mean intensi
ty)` over groups of samples (QC/reference pools, or the design groups) for the shape, sca
led to the design's residuals ([below](#where-the-intensity-priors-level-and-weight-come-
from)). | Only to reproduce an earlier result; it warns when used. Calibrated on average 
but tilted by intensity ([below](#why-limma-trend-replaced-the-intensity-trend)). The def
ault until 26.9.0. |
164-
165-**Which priors work at which level.** The priors differ in what the prior
166-variance may depend on, and that decides where they can be used:
167-
168-| | depends on | peptide level | protein level |
169-|---|---|---|---|
170-| `global` | nothing (one value) | yes | yes |
171-| `limma-trend` | intensity | yes, the default | yes, the default without peptide cou
nts |
172-| `limma-trend-intensity-n-peptides` | intensity and peptide count | no - refused | y
es, the default with peptide counts |
173-| `peptide-count` | peptide count | no - refused | yes |
174-
175-A peptide has no peptide count, so every prior that uses one is protein level
176-only, and both refuse peptide-level input rather than run on it
177-([how](#limma-trend-with-peptide-count-protein-level-only)). The two
178-deprecated intensity priors are left as they were, so earlier results still
179-reproduce.
180-
… (94 more lines not shown)
```

🔧 **Bash** Inspect StatisticalConfig and main analysis function

```bash
S="<scratchpad>/proteomics-toolkit/proteomics_toolkit"; grep -n 'class StatisticalConfig' -A90 $S/statistical_analysis.py | grep -n 'self\.\|def ' | head -60; echo ====; grep -n 'def run_comprehensive_statistical_analysis' -A60 $S/statistical_analysis.py | head -80
```

Result

```
16:177-    def __init__(self):
18:179-        self.statistical_test_method = "mixed_effects"
19:180-        self.analysis_type = (
22:183-        self.p_value_threshold = 0.05
23:184-        self.fold_change_threshold = 1.5
26:187-        self.subject_column = None  # Required for mixed-effects models
27:188-        self.time_column = None  # For linear_trend/longitudinal analysis (Week, Time, etc.)
28:189-        self.dose_column = None  # Alias for time_column (backward compatibility)
31:192-        self.group_column = None
32:193-        self.group_labels = []
35:196-        self.paired_column = None
36:197-        self.paired_label1 = None
37:198-        self.paired_label2 = None
40:201-        self.interaction_terms = []
41:202-        self.additional_interactions = []
42:203-        self.covariates = []
45:206-        self.force_categorical = False  # True to treat numeric variables as categorical factors
48:209-        self.assume_equal_variance = False  # True for Student's t-test, False for Welch's t-test
51:212-        self.correction_method = "fdr_bh"
54:215-        self.use_adjusted_pvalue = "adjusted"  # "adjusted" or "unadjusted"
55:216-        self.enable_pvalue_fallback = True
58:219-        self.log_transform_before_stats = "auto"  # "auto", True, False
59:220-        self.log_base = "log2"  # "log2", "log10", "ln"
60:221-        self.log_pseudocount = None  # None: values <= 0 become missing, nothing added (as PRISM); or a number to add
63:224-        self.normalization_method = None  # Set this to the normalization method used
67:228-        self.peptide_count_column = "n_peptides"
====
3349:def run_comprehensive_statistical_analysis(normalized_data, sample_metadata, config, protein_annotations=None):
3350-    """
3351-    Statistical analysis with automatic dataset validation and subject pairing
3352-
3353-    Parameters:
3354-    -----------
3355-    normalized_data : pd.DataFrame
3356-        Protein expression data (proteins x samples)
3357-    sample_metadata : dict
3358-        Dictionary mapping sample names to metadata
3359-    config : StatisticalConfig
3360-        Configuration object with analysis parameters
3361-    protein_annotations : pd.DataFrame, optional
… (48 more lines not shown)
```

> 🔧 **Bash** Find peptide count handling and enrichment API

```bash
S="<scratchpad>/proteomics-toolkit/proteomics_toolkit"; grep -n 'peptide_count_column\|self.moderation' $S/statistical_analysis.py | head -30; echo ===; grep -n 'def run_differential_enrichment' -A50 $S/enrichment.py | head -90; grep -n 'class EnrichmentConfig' -A40 $S/enrichment.py | head -50
```

Result

````
228:        self.peptide_count_column = "n_peptides"
236:        #                           ``peptide_count_column`` (protein-level data), otherwise
266:        #                           when used. Requires ``peptide_count_column`` in the data.
269:        self.moderation = None
1927:            f"set config.peptide_count_column, or use moderation='limma-trend'."
2672:    ``config.peptide_count_column`` - protein-level data, since PRISM writes ``n_peptides`` to the
2684:        count_col = getattr(config, "peptide_count_column", "n_peptides")
2751:      ``config.peptide_count_column`` (protein-level data), otherwise
2758:      combined curve. Reads ``config.peptide_count_column`` (default
2773:      ``config.peptide_count_column`` and refuses non-protein-level input
2783:      ``config.peptide_count_column``. Kept so an earlier result can be
2943:        ``config.peptide_count_column``. For
2953:        ``config.robust``, ``config.peptide_count_column``, and the
3009:        count_col = getattr(config, "peptide_count_column", "n_peptides")
3029:            count_col = getattr(config, "peptide_count_column", "n_peptides")
3034:                    f"that column, set config.peptide_count_column to an existing column, or "
3129:        count_col = getattr(config, "peptide_count_column", "n_peptides")
3552:        count_col = getattr(config, "peptide_count_column", "n_peptides")
===
423:def run_differential_enrichment(
424-    results_df: pd.DataFrame,
425-    gene_column: str = "Gene",
426-    logfc_column: str = "logFC",
427-    pvalue_column: str = "adj.P.Val",
428-    logfc_threshold: float = 1.0,
429-    pvalue_threshold: float = 0.05,
430-    config: Optional[EnrichmentConfig] = None,
431-    verbose: bool = True,
432-) -> Dict[str, pd.DataFrame]:
433-    """
434-    Run enrichment analysis on up-regulated and down-regulated gene sets.
435-
436-    This function is specifically designed for differential expression results,
437-    automatically splitting genes into up- and down-regulated groups based
438-    on fold change and significance thresholds.
439-
440-    Parameters
441-    ----------
442-    results_df : pd.DataFrame
443-        Statistical results with fold change and p-values
… (71 more lines not shown)
````

🔧 **Bash** See how peptide counts are read and enrichment background

```bash
S="<scratchpad>/proteomics-toolkit/proteomics_toolkit"; sed -n 3000,3040p $S/statistical_analysis.py; sed -n 3545,3570p $S/statistical_analysis.py; grep -n 'background\|def run_enrichment_analysis' $S/enrichment.py | head -20
```

Result

```
f"config.variance_prior_group_column={config.variance_prior_group_column!r} is used only by "
            f"moderation='intensity-trend' or 'intensity-peptide-trend' and is ignored under "
            f"moderation={moderation!r}. The default priors since 26.9.0 fit to the design's own "
            f"residuals and need no QC/reference samples.",
            UserWarning,
            stacklevel=2,
        )

    if moderation == "peptide-count":
        count_col = getattr(config, "peptide_count_column", "n_peptides")
        # Protein level only, like limma-trend-intensity-n-peptides: until this check DEqMS ran
        # on anything with a count-shaped column, including peptide rows given their protein's count.
        counts_per_feature = _protein_level_peptide_counts(feature_data, count_col, moderation)
        intensity_data = feature_data.drop(columns=[count_col])
        print(f"Running moderated linear model (moderation='peptide-count', robust={bool(config.robust)})...")
        fit = _fit_moderated_t(intensity_data, metadata_df, config)
        counts_aligned = counts_per_feature.reindex(fit["features"]).to_numpy(dtype=float)
        s0_sq_per_feature, counts_aligned = _fit_count_dependent_prior(fit, counts_aligned)
        df = _moderated_results_df(fit, s0_sq_per_feature, fit["d0"], config, moderation)
        df["peptide_count_used"] = counts_aligned
        df["limma_s0_sq"] = fit["s0_sq"]
        df["deqms_s0_sq"] = s0_sq_per_feature
        print(f"Done: peptide-count (DEqMS) moderated t completed for {len(df)} features; d0={fit['d0']:.3g}")
        return df

    if moderation in ("intensity-trend", "intensity-peptide-trend"):
        use_peptides = moderation == "intensity-peptide-trend"
        counts_per_feature = None
        if use_peptides:
            count_col = getattr(config, "peptide_count_column", "n_peptides")
            if count_col not in feature_data.columns:
                raise ValueError(
                    f"moderation='intensity-peptide-trend' requires a peptide-count column "
                    f"({count_col!r}) in feature_data. Either supply protein-level data with "
                    f"that column, set config.peptide_count_column to an existing column, or "
                    f"use moderation='limma-trend-intensity-n-peptides'."
                )
            counts_per_feature = feature_data[count_col].copy()
```

```
            feature_data = feature_data.drop(columns=[count_col])
        raw_data = _raw_feature_data_for_fit(feature_data, config)
… (29 more lines not shown)
```

**Claude:** Now a quick look at the exported data (duplicates, missing values, decoys) before writing the analysis.

> 🔧 **update_plan** `advance=true`

Result

```
Plan updated: step 4 of 6 is in progress.
```

> 🔧 **Bash** (error) Profile the exported protein report

```bash
cd "W:/EV vs PAC Total Plasma-Multiple Beads-EncV2score_2023-04-23_17-28-52" && ./venv/Scripts/python.exe - <<'EOF'
import pandas as pd, numpy as np
d = pd.read_csv("differential_analysis/protein_abundance_tic_normalized.csv")
print(d.shape, d.ProteinName.nunique())
dup = d[d.ProteinName.duplicated(keep=False)]
print("dups:", len(dup)); print(dup.iloc[:6,:5].to_string())
print(d.ProteinName.str.contains('DECOY|rev_|REV', case=False).sum(), "decoy-like")
print("gene missing:", d.ProteinGene.isna().sum())
cols = [c for c in d.columns if 'SAXN' in c and c.endswith('ProteinAbundance') and (c.startswith('EV1') or c.startswith('Total0'))]
print(cols)
x = d[cols]
print("NaN per col:\n", x.isna().sum()); print("zeros:", (x==0).sum().sum())
ev=[c for c in cols if c.startswith('EV')]; tot=[c for c in cols if c.startswith('Total')]
print("n valid EV/Total distribution:\n", pd.crosstab(x[ev].gt(0).sum(1), x[tot].gt(0).sum(1)))
print(d.ProteinName.head(3).tolist(), d.ProteinName[~d.ProteinName.str.startswith(('sp|','tr|'))].head(10).tolist())
EOF
```

Result

```
Exit code 1
<stdin>:13: Pandas4Warning: Starting with pandas version 4.0 all arguments of sum will be keyword-only.
(4685, 35) 4685
dups: 0
Empty DataFrame
Columns: [ProteinName, ProteinAccession, ProteinPreferredName, ProteinGene, ProteinDescription]
Index: []
0 decoy-like
gene missing: 7
['EV13_SAXN_12mz_10 ProteinAbundance', 'EV14_SAXN_12mz_17 ProteinAbundance', 'EV15_SAXN_12mz_31 ProteinAbundance', 'Total01_SAXN_12mz_41 ProteinAbundance', 'Total02_SAXN_12mz_39 ProteinAbundance', 'Total03_SAXN_12mz_37 ProteinAbundance']
NaN per col:
 EV13_SAXN_12mz_10 ProteinAbundance       0
EV14_SAXN_12mz_17 ProteinAbundance       0
EV15_SAXN_12mz_31 ProteinAbundance       0
Total01_SAXN_12mz_41 ProteinAbundance    0
```

```
Total02_SAXN_12mz_39 ProteinAbundance    0
Total03_SAXN_12mz_37 ProteinAbundance    0
dtype: int64
zeros: 77
Traceback (most recent call last):
  File "W:\EV vs PAC Total Plasma-Multiple Beads-EncV2score_2023-04-23_17-28-52\venv\Lib\
site-packages\pandas\core\arrays\arrow\array.py", line 1337, in _cmp_method
    result = pc_func(self._pa_array, self._box_pa(other))
             ^^^^^^^^^^^^^^^^^^^^^^^^^^^^^^^^^^^^^^^^^^^^
  File "W:\EV vs PAC Total Plasma-Multiple Beads-EncV2score_2023-04-23_17-28-52\venv\Lib\
site-packages\pyarrow\compute.py", line 255, in wrapper
    return func.call(args, None, memory_pool)
           ^^^^^^^^^^^^^^^^^^^^^^^^^^^^^^^^^^
  File "pyarrow/_compute.pyx", line 405, in pyarrow._compute.Function.call
    result = GetResultValue(
  File "pyarrow/error.pxi", line 155, in pyarrow.lib.pyarrow_internal_check_status
    return check_status(status)
  File "pyarrow/error.pxi", line 92, in pyarrow.lib.check_status
    raise convert_status(status)
pyarrow.lib.ArrowNotImplementedError: Function 'greater' has no kernel matching input typ
es (large_string, int64)

During handling of the above exception, another exception occurred:

Traceback (most recent call last):
  File "W:\EV vs PAC Total Plasma-Multiple Beads-EncV2score_2023-04-23_17-28-52\venv\Lib\
site-packages\pandas\core\arrays\arrow\array.py", line 1344, in _cmp_method
    result[valid] = op(np_array[valid], other)
                    ^^^^^^^^^^^^^^^^^^^^^^^^^^
… (39 more lines not shown)
```

🔧 **Bash** Check non-numeric values and missingness pattern

```bash
cd "W:/EV vs PAC Total Plasma-Multiple Beads-EncV2score_2023-04-23_17-28-52" && ./venv/Sc
ripts/python.exe - <<'EOF'
import pandas as pd, numpy as np
d = pd.read_csv("differential_analysis/protein_abundance_tic_normalized.csv")
cols = [c for c in d.columns if 'SAXN' in c and c.endswith('ProteinAbundance') and (c.sta
rtswith('EV1') or c.startswith('Total0'))]
for c in cols:
    s = pd.to_numeric(d[c], errors='coerce'); bad = d[c][s.isna()]
    print(c, d[c].dtype, "non-numeric:", len(bad), bad.unique()[:5])
x = d[cols].apply(pd.to_numeric, errors='coerce')
ev=cols[:3]; tot=cols[3:]
print(pd.crosstab(x[ev].gt(0).sum(axis=1), x[tot].gt(0).sum(axis=1)))
print(d[d.ProteinGene.isna()].ProteinName.tolist())
pep = pd.read_csv("differential_analysis/protein_peptides.csv"); print(pep.groupby('Prote
inName').size().describe())
EOF
```

Result

```
EV13_SAXN_12mz_10 ProteinAbundance float64 non-numeric: 0 []
EV14_SAXN_12mz_17 ProteinAbundance float64 non-numeric: 0 []
EV15_SAXN_12mz_31 ProteinAbundance float64 non-numeric: 0 []
Total01_SAXN_12mz_41 ProteinAbundance float64 non-numeric: 0 []
```

```
Total02_SAXN_12mz_39 ProteinAbundance str non-numeric: 1 <ArrowStringArray>
['*6.9156E+7']
Length: 1, dtype: str
Total03_SAXN_12mz_37 ProteinAbundance str non-numeric: 2 <ArrowStringArray>
['*3.5203E+6', '*1.6178E+7']
Length: 2, dtype: str
col_0   0   1   2     3
row_0                  
1       0   1   0     1
2       1   3   1     6
3      22  28  75  4547
['sp|A6NNC1|P12LL_HUMAN', 'tr|A0A1B0GUL7|A0A1B0GUL7_HUMAN', 'sp|Q6ZSR9|YJ005_HUMAN', 'tr|A0A0J9YY99|A0A0J9YY99_HUMAN', 'tr|A0A0G2JRQ6|A0A0G2JRQ6_HUMAN', 'sp|Q8N6K4|YP021_HUMAN', 'sp|A6NIZ1|RP1BL_HUMAN']
count    4685.000000
mean        8.912487
std        12.946007
min         1.000000
25%         2.000000
50%         5.000000
75%        11.000000
max       260.000000
dtype: float64
```

🔧 **Bash** Read enrichment function signature and logFC handling

```bash
S="<scratchpad>/proteomics-toolkit/proteomics_toolkit"; sed -n 283,330p $S/enrichment.py; grep -n 'fold_change_threshold' $S/statistical_analysis.py | head -8; grep -n '"logFC"\] = \|logFC.*=.*mean' $S/statistical_analysis.py | head
```

Result

```
def run_enrichment_analysis(
    gene_list: List[str],
    config: Optional[EnrichmentConfig] = None,
    description: str = "Gene Set Enrichment Analysis",
    verbose: bool = True,
) -> pd.DataFrame:
    """
    Run complete enrichment analysis on a gene list.

    This is a convenience function that combines query_enrichr() and
    parse_enrichr_results() into a single call.

    Parameters
    ----------
    gene_list : List[str]
        List of gene symbols
    config : EnrichmentConfig, optional
        Configuration object
    description : str
        Description for the analysis
    verbose : bool
        Whether to print progress messages

    Returns
```

```
    -------
    pd.DataFrame
        Parsed enrichment results DataFrame

    Examples
    --------
    >>> # Enrichment on up-regulated genes
    >>> upregulated = results_df[results_df['logFC'] > 1]['Gene'].tolist()
    >>> enrichment = run_enrichment_analysis(upregulated, description='Upregulated genes')

    >>> # Enrichment on cluster members
    >>> cluster1_genes = clustered_df[clustered_df['Cluster'] == 1]['Gene'].tolist()
    >>> enrichment = run_enrichment_analysis(cluster1_genes, description='Cluster 1')
    """
    if config is None:
        config = EnrichmentConfig()
… (9 more lines not shown)
```

🔧 **Write** `W:\EV vs PAC Total Plasma-Multiple Beads-EncV2score_2023-04-23_17-28-52\differential_analysis\ev_vs_total_analysis.py`

```python
"""Differential analysis: EV-SAXN (EV enriched particles) vs Total-SAXN (total plasma).

Input is the Skyline report "Protein Abundance TIC Normalized" (ProteinAbundance with
the document's TIC normalization, replicates pivoted to columns) plus a ProteinName /
PeptideModifiedSequence export used for per-protein peptide counts.

Runs a moderated (empirical-Bayes) t-test with proteomics-toolkit and an Enrichr
analysis of the proteins enriched in EV-SAXN. Results go next to this script.

Run with:  venv\\Scripts\\python.exe differential_analysis\\ev_vs_total_analysis.py
"""

from pathlib import Path

import numpy as np
import pandas as pd
import proteomics_toolkit as ptk

HERE = Path(__file__).resolve().parent
PROTEIN_REPORT = HERE / "protein_abundance_tic_normalized.csv"
PEPTIDE_REPORT = HERE / "protein_peptides.csv"

EV_REPS = ["EV13_SAXN_12mz_10", "EV14_SAXN_12mz_17", "EV15_SAXN_12mz_31"]
TOTAL_REPS = ["Total01_SAXN_12mz_41", "Total02_SAXN_12mz_39", "Total03_SAXN_12mz_37"]
REFERENCE, STUDY = "Total plasma", "EV"

MIN_VALID_PER_GROUP = 2  # quantified (>0) in at least 2 of 3 replicates in each group
ADJ_P_CUTOFF = 0.05
LOG2FC_CUTOFF = 1.0

ENRICHR_LIBRARIES = [
    "GO_Cellular_Component_2023",
    "GO_Biological_Process_2023",
```

```python
    "GO_Molecular_Function_2023",
    "Reactome_2022",
    "KEGG_2021_Human",
]


def load_abundances():
    report = pd.read_csv(PROTEIN_REPORT, dtype=str)
    samples = EV_REPS + TOTAL_REPS
    values = pd.DataFrame(index=report.index)
    for rep in samples:
        col = report[f"{rep} ProteinAbundance"]
        # Skyline prefixes "*" when missing peptides affect between-replicate comparison
        flagged = col.str.startswith("*", na=False)
        if flagged.any():
            print(f"  {rep}: {flagged.sum()} value(s) flagged '*' by Skyline, kept")
        values[rep] = pd.to_numeric(col.str.lstrip("*"), errors="coerce")
    values = values.where(values > 0)  # zeros are missing, not zero abundance

    peptides = pd.read_csv(PEPTIDE_REPORT)
    n_peptides = peptides.groupby("ProteinName")["PeptideModifiedSequence"].nunique()

    data = pd.DataFrame(
        {
            "Protein": report["ProteinName"],
            "Description": report["ProteinDescription"].str.replace(r" OS=.*$", "", regex
=True),
            "Protein Gene": report["ProteinGene"],
            "UniProt_Accession": report["ProteinAccession"],
            "UniProt_Entry_Name": report["ProteinPreferredName"],
        }
    )
    data = pd.concat([data, values], axis=1)
    data["n_peptides"] = data["Protein"].map(n_peptides).astype(float)
    data.index = data["Protein"]
    data.index.name = None
    return data


def main():
    print("Loading Skyline TIC-normalized protein abundances...")
    data = load_abundances()
    n_ev = data[EV_REPS].notna().sum(axis=1)
    n_tot = data[TOTAL_REPS].notna().sum(axis=1)

    ev_only = data[(n_ev >= MIN_VALID_PER_GROUP) & (n_tot == 0)]
    ev_only[["Protein", "Protein Gene", "Description", "n_peptides"] + EV_REPS].to_csv(
        HERE / "ev_only_proteins.csv", index=False
    )

    keep = (n_ev >= MIN_VALID_PER_GROUP) & (n_tot >= MIN_VALID_PER_GROUP)
    tested = data[keep]
    print(
        f"  {len(data)} proteins in report; {keep.sum()} quantified in >= {MIN_VALID_PER_
```

```
GROUP}/3 "
        f"replicates of both groups; {len(ev_only)} seen only in EV"
    )

    sample_metadata = {rep: {"Group": STUDY, "Replicate": rep} for rep in EV_REPS}
    sample_metadata.update({rep: {"Group": REFERENCE, "Replicate": rep} for rep in TOTAL_
REPS})

    config = ptk.StatisticalConfig()
    config.analysis_type = "unpaired"
    config.statistical_test_method = "moderated_linear_model"
    config.group_column = "Group"
    config.group_labels = [REFERENCE, STUDY]  # [reference, study] -> logFC = log2(EV / T
otal)
    config.correction_method = "fdr_bh"
    config.p_value_threshold = ADJ_P_CUTOFF
    config.fold_change_threshold = LOG2FC_CUTOFF
    config.log_transform_before_stats = True
    config.log_base = "log2"
    config.validate()

    annotations = tested.iloc[:, :5].copy()
    results = ptk.run_comprehensive_statistical_analysis(
        tested, sample_metadata, config, protein_annotations=annotations
    )

    # Confirm the sign convention directly from the data rather than trusting labels
    log_ev = np.log2(tested[EV_REPS]).mean(axis=1)
    log_tot = np.log2(tested[TOTAL_REPS]).mean(axis=1)
    observed = (log_ev - log_tot).reindex(results["Protein"]).to_numpy()
    sign_agreement = np.nanmean(np.sign(observed) == np.sign(results["logFC"].to_numpy()))
    print(f"  logFC sign agrees with log2(mean EV) - log2(mean Total) for {sign_agreemen
t:.1%}")
    if sign_agreement < 0.5:
        results["logFC"] = -results["logFC"]
        if "t" in results:
            results["t"] = -results["t"]
        print("  flipped logFC so that positive = higher in EV")

    results["n_peptides"] = results["Protein"].map(tested["n_peptides"])
    results["Direction"] = np.select(
        [
            (results["adj.P.Val"] < ADJ_P_CUTOFF) & (results["logFC"] >= LOG2FC_CUTOFF),
            (results["adj.P.Val"] < ADJ_P_CUTOFF) & (results["logFC"] <= -LOG2FC_CUTOFF),
        ],
        ["EV enriched", "Total plasma enriched"],
        default="Not significant",
    )
    results = results.sort_values("P.Value")
    results.to_csv(HERE / "moderated_ttest_EV_vs_Total.csv", index=False)
    print(results["Direction"].value_counts().to_string())
    print(f"  test_method: {results['test_method'].iloc[0] if 'test_method' in results el
se 'n/a'}")

    ev_genes = (
```

```python
        results.loc[results["Direction"] == "EV enriched", "Protein Gene"].dropna().str.split(";").str[0]
    )
    ev_genes = sorted(set(g.strip() for g in ev_genes if g.strip()))
    (HERE / "ev_enriched_genes.txt").write_text("\n".join(ev_genes) + "\n")
    print(f"Running Enrichr on {len(ev_genes)} EV-enriched genes...")

    enrich_config = ptk.EnrichmentConfig(enrichr_libraries=ENRICHR_LIBRARIES, pvalue_cutoff=1.0, top_n=100)
    enrichment = ptk.run_enrichment_analysis(ev_genes, config=enrich_config, description="EV-SAXN enriched")
    enrichment = enrichment.sort_values("Adj_P_Value")
    enrichment.to_csv(HERE / "enrichr_EV_enriched.csv", index=False)
    print(enrichment[["Library", "Term", "Adj_P_Value", "N_Genes"]].head(25).to_string(index=False))


if __name__ == "__main__":
    main()
```

Result

```
File created successfully at: W:\EV vs PAC Total Plasma-Multiple Beads-EncV2score_2023-04-23_17-28-52\differential_analysis\ev_vs_total_analysis.py (file state is current in your context — no need to Read it back)
```

🔧 **PowerShell** Run moderated t-test and Enrichr analysis

```powershell
.\venv\Scripts\python.exe differential_analysis\ev_vs_total_analysis.py 2>&1 | Select-Object -Last 80
```

Result

```
Loading Skyline TIC-normalized protein abundances...
  Total02_SAXN_12mz_39: 1 value(s) flagged '*' by Skyline, kept
  Total03_SAXN_12mz_37: 2 value(s) flagged '*' by Skyline, kept
  4685 proteins in report; 4629 quantified in >= 2/3 replicates of both groups; 23 seen only in EV
============================================================
STATISTICAL ANALYSIS
============================================================
Log transformation: ENABLED (forced by configuration)
Applying log2 transformation for statistical analysis...
  -> Applied log2 transformation with pseudocount 0.0
  -> New data range: 0.00 to 40.22
  -> New mean: 20.64
Step 1: Cleaning and validating sample metadata...
  Using standardized data structure: 7 sample columns (columns 6+)
  Filtered to 6 samples with metadata (from 7 total)
  Sample columns: ['EV13_SAXN_12mz_10', 'EV14_SAXN_12mz_17', 'EV15_SAXN_12mz_31']...
Preparing metadata for 6 samples...
  Before filtering: 6 samples
  After filtering: 6 samples
  Groups: {'EV': 3, 'Total plasma': 3}
  Group variable treatment: CONTINUOUS (type: str)
```

```
Step 2: Analyzing experimental design...
  Valid experimental samples: 6

Step 3: Running moderated_linear_model analysis...
  Method: moderated_linear_model
  Analysis type: unpaired
  Proteins: 4629
  Samples: 6
  Groups: ['Total plasma', 'EV']
  moderation not set: using 'limma-trend-intensity-n-peptides', the default for protein-level data with peptide counts ('n_peptides')
Running moderated linear model (moderation='limma-trend-intensity-n-peptides', robust=False)...
Done: limma-trend-intensity-n-peptides moderated t completed for 4629 features; d0=1.95
Multiple testing correction applied:
  Method: fdr_bh
  Significant proteins (FDR < 0.05): 3885

Step 6: Adding protein annotations...
  Added annotation columns: ['Description', 'Protein Gene', 'UniProt_Accession', 'UniProt_Entry_Name']
… (40 more lines not shown)
```

🔧 **Bash** Inspect markers and enrichment by library

```bash
cd "W:/EV vs PAC Total Plasma-Multiple Beads-EncV2score_2023-04-23_17-28-52/differential_analysis" && ../venv/Scripts/python.exe - <<'EOF'
import pandas as pd, numpy as np
r = pd.read_csv("moderated_ttest_EV_vs_Total.csv")
print(r.columns.tolist())
print(r.logFC.describe())
mk = ["CD9","CD63","CD81","TSG101","PDCD6IP","SDCBP","FLOT1","FLOT2","ANXA2","HSPA8","ALB","APOA1","APOB","APOA2","HP","TF","SERPINA1","FGA","C3","IGHG1","CD5L","LGALS3BP","ITGA2B","ITGB3"]
print(r[r["Protein Gene"].isin(mk)][["Protein Gene","logFC","adj.P.Val","AveExpr","Direction"]].to_string())
print(r[r.Direction=="Total plasma enriched"].nsmallest(15,"logFC")[["Protein Gene","logFC","adj.P.Val"]].to_string())
e = pd.read_csv("enrichr_EV_enriched.csv")
for lib, g in e.groupby("Library"):
    print("==", lib); print(g.nsmallest(8,"Adj_P_Value")[["Term","Adj_P_Value","N_Genes","Combined_Score"]].to_string(index=False))
print(e[e.Term.str.contains("Exosome|Extracellular Vesicle", case=False)][["Library","Term","Adj_P_Value","N_Genes"]])
EOF
```

Result

```
['Protein', 'logFC', 'AveExpr', 't', 'P.Value', 'B', 'n_group1', 'n_group2', 'residual_s2', 'residual_df', 'posterior_s2', 'posterior_df', 'total_df', 'limma_s0_sq', 'test_method', 'peptide_count_used', 'limma_trend_intensity_n_peptides_s0_sq', 'adj.P.Val', 'Significant', 'Significance', 'Description', 'Protein Gene', 'UniProt_Accession', 'UniProt_Entry_Name', 'Gene', 'n_peptides', 'Direction']
count    4629.000000
mean        2.344213
std         2.361404
```

```
min        -8.410794
25%         1.105511
50%         2.657194
75%         4.039863
max        14.709895
Name: logFC, dtype: float64
     Protein Gene     logFC     adj.P.Val    AveExpr              Direction
3              HP -4.576053  3.402737e-09  34.353900  Total plasma enriched
8           IGHG1 -3.242064  3.402737e-09  35.359173  Total plasma enriched
17            ALB -4.044077  3.621637e-09  38.175099  Total plasma enriched
18          ITGB3  5.552890  3.621637e-09  31.626512            EV enriched
30         ITGA2B  5.214609  5.048043e-09  32.488389            EV enriched
47       SERPINA1 -4.065255  7.115214e-09  33.216148  Total plasma enriched
70       LGALS3BP  4.701729  8.141393e-09  31.007382            EV enriched
76             TF -4.722435  8.408694e-09  35.107956  Total plasma enriched
77          HSPA8  4.375051  8.408694e-09  30.629143            EV enriched
123         APOA1 -2.427113  1.421343e-08  36.354229  Total plasma enriched
152          APOB -3.386917  2.090047e-08  34.784409  Total plasma enriched
204           CD9  5.060383  3.628139e-08  28.147672            EV enriched
209         APOA2 -3.079081  3.800219e-08  32.178393  Total plasma enriched
304            C3 -2.591376  8.318148e-08  34.672167  Total plasma enriched
311         FLOT1  6.047186  8.983101e-08  25.410775            EV enriched
376         FLOT2  5.671670  1.505297e-07  25.035201            EV enriched
538       PDCD6IP  4.336344  3.580269e-07  25.815665            EV enriched
911        TSG101  5.727253  2.234880e-06  23.144785            EV enriched
993           FGA  0.807550  3.375129e-06  35.986413        Not significant
1114         CD5L -0.960275  4.955246e-06  30.856248        Not significant
1427        SDCBP  4.860725  1.503603e-05  21.834796            EV enriched
1828         CD63  5.841839  5.339182e-05  24.988241            EV enriched
2288        ANXA2  3.740197  2.101824e-04  19.877886            EV enriched
              Protein Gene     logFC     adj.P.Val
1321                MRPL16 -8.410794  1.086590e-05
3749                 USP20 -7.964160  2.880724e-02
1424              IGHV3-16 -7.173872  1.488556e-05
2379                 BAZ2A -6.518400  2.744642e-04
954               SLC25A47 -6.498598  2.792057e-06
… (64 more lines not shown)
```

🔧 **Skill** `skill=dataviz`

Result

```
Launching skill: dataviz
```

🔧 **update_plan** `done=[4, 5], start=6`

Result

```
Plan updated: step 6 of 6 is in progress.
```

🔧 **Bash** Read the reference palette

```bash
cd "C:/Users/macco/AppData/Local/Temp/claude/bundled-skills/2.1.309/b2ac63a0a6c135daefa49b77a8545b37/dataviz" && sed -n 1,80p references/palette.md
```

Result

### Reference palette

This is the **reference instance** of the data-viz method: every parameter the method needs, filled in with a validated default palette. The rest of the skill is system-agnostic - **to target your brand, substitute this file's values** and re-run the validator. Nothing else changes.

#### How to use these values

Everything below is plain hex. In an HTML chart, **define the slots you use as CSS custom properties in a local `<style>` block** at the top of the file, then reference them by role throughout - so the light/dark values swap in one place, and the chart body is written against roles rather than raw hex:

```css
.viz-root {
  color-scheme: light;
  --surface-1:      #fcfcfb;   /* chart surface */
  --text-primary:   #0b0b0b;
  --text-secondary: #52514e;
  --series-1:       #2a78d6;   /* categorical slot 1 */
  /* ...only the roles this chart uses */
}
@media (prefers-color-scheme: dark) {
  :root:where(:not([data-theme="light"])) .viz-root {
    color-scheme: dark;
    --surface-1:      #1a1a19;
    --text-primary:   #f0efec;
    --text-secondary: #c3c2b7;
    --series-1:       #3987e5;
  }
}
:root[data-theme="dark"] .viz-root {
  color-scheme: dark;
  --surface-1:      #1a1a19;
  --text-primary:   #f0efec;
  --text-secondary: #c3c2b7;
  --series-1:       #3987e5;
}
```

... (41 more lines not shown)

</details>

> 🔧 **Write** `W:\EV vs PAC Total Plasma-Multiple Beads-EncV2score_2023-04-23_17-28-52\differential_analysis\make_figure.py`

```python
"""Two-panel figure: volcano plot of EV-SAXN vs Total-SAXN (left) and Enrichr terms for
the EV-enriched proteins (right). Reads the CSVs written by ev_vs_total_analysis.py.

Run with:  venv\\Scripts\\python.exe differential_analysis\\make_figure.py
"""
```

```python
from pathlib import Path

import matplotlib as mpl
import matplotlib.pyplot as plt
import numpy as np
import pandas as pd
from adjustText import adjust_text

HERE = Path(__file__).resolve().parent
ADJ_P_CUTOFF = 0.05
LOG2FC_CUTOFF = 1.0

EV_COLOR = "#2a78d6"
TOTAL_COLOR = "#eb6834"
NS_COLOR = "#c3c2bd"
INK = "#0b0b0b"
INK_2 = "#52514e"

EV_MARKERS = ["CD9", "CD63", "TSG101", "PDCD6IP", "SDCBP", "FLOT1", "FLOT2", "ITGA2B", "ITGB3", "LGALS3BP"]
PLASMA_PROTEINS = ["ALB", "HP", "TF", "APOA1", "APOB", "SERPINA1", "IGHG1", "C3"]

ENRICHR_PANELS = [
    ("GO_Cellular_Component_2023", "GO Cellular Component"),
    ("GO_Biological_Process_2023", "GO Biological Process"),
    ("Reactome_2022", "Reactome"),
]
TERMS_PER_LIBRARY = 5

mpl.rcParams.update(
    {
        "font.family": "Arial",
        "font.size": 7,
        "axes.labelsize": 7.5,
        "axes.titlesize": 8,
        "xtick.labelsize": 6.5,
        "ytick.labelsize": 6.5,
        "axes.linewidth": 0.6,
        "xtick.major.width": 0.6,
        "ytick.major.width": 0.6,
        "xtick.major.size": 2.5,
        "ytick.major.size": 2.5,
        "axes.edgecolor": INK_2,
        "xtick.color": INK_2,
        "ytick.color": INK_2,
        "axes.labelcolor": INK,
        "pdf.fonttype": 42,
        "svg.fonttype": "none",
    }
)


def clean_term(term):
```

```
    return term.split(" (GO:")[0].split(" R-HSA-")[0]


def volcano(ax, results):
    x = results["logFC"]
    y = -np.log10(results["P.Value"])
    colors = results["Direction"].map(
        {"EV enriched": EV_COLOR, "Total plasma enriched": TOTAL_COLOR, "Not significant":
 NS_COLOR}
    )
    order = results["Direction"].map({"Not significant": 0}).fillna(1).argsort()
    ax.scatter(x.iloc[order], y.iloc[order], c=colors.iloc[order], s=3, lw=0, alpha=0.75,
 rasterized=True)

    sig_p = results.loc[results["adj.P.Val"] < ADJ_P_CUTOFF, "P.Value"].max()
    line_kw = dict(color=INK_2, lw=0.5, ls=(0, (3, 2)), zorder=0)
    ax.axhline(-np.log10(sig_p), **line_kw)
    ax.axvline(LOG2FC_CUTOFF, **line_kw)
    ax.axvline(-LOG2FC_CUTOFF, **line_kw)

    texts = []
    for genes, color in ((EV_MARKERS, EV_COLOR), (PLASMA_PROTEINS, TOTAL_COLOR)):
        hits = results[results["Protein Gene"].isin(genes)]
        ax.scatter(hits["logFC"], -np.log10(hits["P.Value"]), s=10, c=color, edgecolors=I
NK, lw=0.5, zorder=3)
        for _, row in hits.iterrows():
            label = "ALIX" if row["Protein Gene"] == "PDCD6IP" else row["Protein Gene"]
            texts.append(
                ax.text(row["logFC"], -np.log10(row["P.Value"]), label, fontsize=6, color
=INK, style="italic")
            )
    adjust_text(
        texts,
        ax=ax,
        expand=(1.3, 1.6),
        arrowprops=dict(arrowstyle="-", color=INK_2, lw=0.4),
    )

    n_ev = (results["Direction"] == "EV enriched").sum()
    n_tot = (results["Direction"] == "Total plasma enriched").sum()
    ax.text(0.98, 0.98, f"Higher in EV\nn = {n_ev:,}", transform=ax.transAxes, ha="right",
 va="top",
            color=INK, fontsize=6.5, fontweight="bold")
    ax.text(0.02, 0.98, f"Higher in total plasma\nn = {n_tot:,}", transform=ax.transAxes,
 ha="left", va="top",
            color=INK, fontsize=6.5, fontweight="bold")
    for xpos, color in ((0.98, EV_COLOR), (0.02, TOTAL_COLOR)):
        ax.scatter([xpos + (-0.005 if xpos > 0.5 else 0.005)], [0.86], transform=ax.trans
Axes, s=14, c=color,
                   clip_on=False)

    ax.set_xlabel("log$_2$ fold change (EV-SAXN / Total-SAXN)")
    ax.set_ylabel("$-$log$_{10}$ P (moderated t-test)")
    ax.set_title(f"EV-SAXN vs Total-SAXN  ({len(results):,} proteins)", loc="left", color
=INK)
```

```python
    ax.set_ylim(0, y.max() * 1.18)
    lim = np.ceil(np.abs(x).max())
    ax.set_xlim(-lim, lim)
    ax.spines[["top", "right"]].set_visible(False)


def enrichr_bars(ax, enrichment, n_genes):
    rows = []
    for library, label in ENRICHR_PANELS:
        top = enrichment[enrichment["Library"] == library].nsmallest(TERMS_PER_LIBRARY, "Adj_P_Value")
        rows.append(("header", label, None, None))
        rows += [("term", clean_term(t), p, n) for t, p, n in zip(top["Term"], top["Adj_P_Value"], top["N_Genes"])]

    ypos, y = [], 0
    for kind, *_ in rows:
        y += 1.25 if kind == "header" and y else 1
        ypos.append(y)
    ypos = np.array(ypos)

    max_val = max(-np.log10(p) for kind, _, p, _ in rows if kind == "term")
    for (kind, text, p, n), yy in zip(rows, ypos):
        if kind == "header":
            ax.text(0, yy, text, ha="left", va="center", fontsize=6.5, fontweight="bold", color=INK)
            continue
        val = -np.log10(p)
        ax.barh(yy, val, height=0.72, color=EV_COLOR, edgecolor="none")
        ax.text(val + max_val * 0.015, yy, f"{n}", va="center", ha="left", fontsize=5.5, color=INK_2)
        ax.text(-max_val * 0.02, yy, text, va="center", ha="right", fontsize=6.3, color=INK)

    ax.set_ylim(ypos.max() + 0.8, 0.3)
    ax.set_yticks([])
    ax.set_xlim(0, max_val * 1.12)
    ax.set_xlabel("$-$log$_{10}$ adjusted P (Enrichr)")
    ax.spines[["top", "right", "left"]].set_visible(False)
    ax.set_title(f"Enrichr: EV-enriched proteins (n = {n_genes:,})", loc="right", color=INK)
    ax.text(1.0, -0.13, "Numbers at bar ends: overlapping genes", transform=ax.transAxes, ha="right",
            va="top", fontsize=5.5, color=INK_2)


def main():
    results = pd.read_csv(HERE / "moderated_ttest_EV_vs_Total.csv")
    enrichment = pd.read_csv(HERE / "enrichr_EV_enriched.csv")
    n_genes = len((HERE / "ev_enriched_genes.txt").read_text().split())

    fig = plt.figure(figsize=(7.2, 3.6))
    ax_v = fig.add_axes([0.07, 0.13, 0.36, 0.78])
    ax_e = fig.add_axes([0.745, 0.13, 0.235, 0.78])
```

```
    volcano(ax_v, results)
    enrichr_bars(ax_e, enrichment, n_genes)
    fig.text(0.005, 0.975, "a", fontsize=10, fontweight="bold", va="top")
    fig.text(0.47, 0.975, "b", fontsize=10, fontweight="bold", va="top")

    for ext in ("png", "pdf", "svg"):
        fig.savefig(HERE / f"EV_vs_Total_volcano_enrichr.{ext}", dpi=600)
    print("Saved EV_vs_Total_volcano_enrichr.png/.pdf/.svg")


if __name__ == "__main__":
    main()
```

Result

```
File created successfully at: W:\EV vs PAC Total Plasma-Multiple Beads-EncV2score_2023-04-23_17-28-52\differential_analysis\make_figure.py (file state is current in your context — no need to Read it back)
```

🔧 **PowerShell** Render the volcano and Enrichr figure

```
..\venv\Scripts\python.exe make_figure.py 2>&1 | Select-Object -Last 15
```

Result

```
Saved EV_vs_Total_volcano_enrichr.png/.pdf/.svg
```

🔧 **Read** `W:\EV vs PAC Total Plasma-Multiple Beads-EncV2score_2023-04-23_17-28-52\differential_analysis\EV_vs_Total_volcano_enrichr.png`

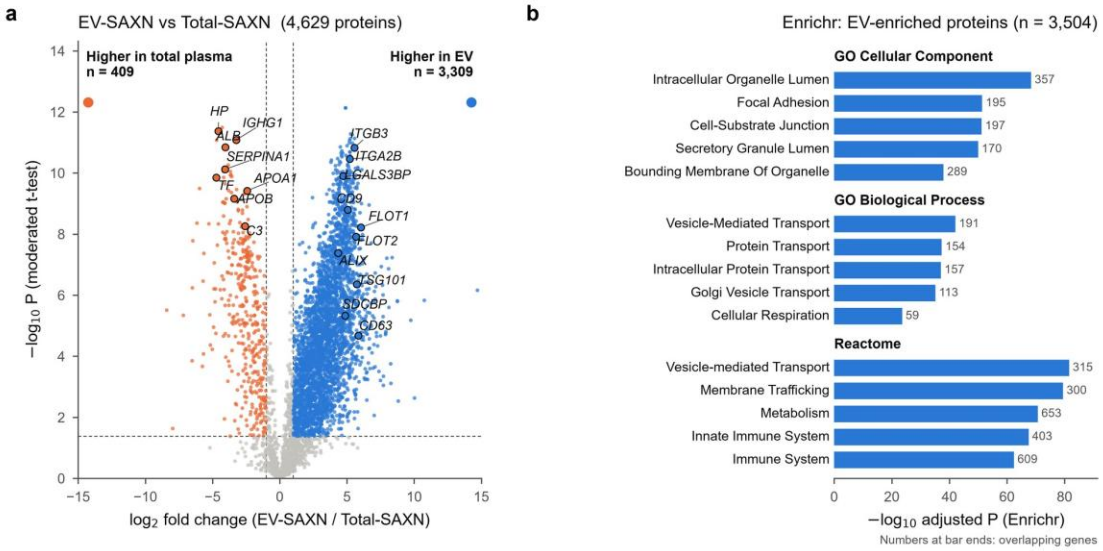


*fig01.jpeg*

🔧 **Edit** `W:\EV vs PAC Total Plasma-Multiple Beads-EncV2score_2023-04-23_17-28-52\differential_analysis\make_figure.py`

```
-     n_ev = (results["Direction"] == "EV enriched").sum()
-     n_tot = (results["Direction"] == "Total plasma enriched").sum()
-     ax.text(0.98, 0.98, f"Higher in EV\nn = {n_ev:,}", transform=ax.transAxes, ha="right", va="top",
-             color=INK, fontsize=6.5, fontweight="bold")
-     ax.text(0.02, 0.98, f"Higher in total plasma\nn = {n_tot:,}", transform=ax.transAxe
```

```
s, ha="left", va="top",
-             color=INK, fontsize=6.5, fontweight="bold")
-     for xpos, color in ((0.98, EV_COLOR), (0.02, TOTAL_COLOR)):
-         ax.scatter([xpos + (-0.005 if xpos > 0.5 else 0.005)], [0.86], transform=ax.tra
nsAxes, s=14, c=color,
-                    clip_on=False)
-
-     ax.set_xlabel("log$_2$ fold change (EV-SAXN / Total-SAXN)")
-     ax.set_ylabel("$-$log$_{10}$ P (moderated t-test)")
-     ax.set_title(f"EV-SAXN vs Total-SAXN  ({len(results):,} proteins)", loc="left", col
or=INK)
-     ax.set_ylim(0, y.max() * 1.18)
-     lim = np.ceil(np.abs(x).max())
-     ax.set_xlim(-lim, lim)
-     ax.spines[["top", "right"]].set_visible(False)
+     n_ev = (results["Direction"] == "EV enriched").sum()
+     n_tot = (results["Direction"] == "Total plasma enriched").sum()
+     n_ns = (results["Direction"] == "Not significant").sum()
+     handles = [
+         Line2D([], [], ls="", marker="o", ms=4, mew=0, color=EV_COLOR, label=f"Higher i
n EV ({n_ev:,})"),
+         Line2D([], [], ls="", marker="o", ms=4, mew=0, color=TOTAL_COLOR, label=f"Highe
r in total plasma ({n_tot:,})"),
+         Line2D([], [], ls="", marker="o", ms=4, mew=0, color=NS_COLOR, label=f"Not sign
ificant ({n_ns:,})"),
+         Line2D([], [], ls="", marker="o", ms=4, mfc="none", mec=INK, mew=0.6, label="EV
 markers / plasma proteins"),
+     ]
+     ax.legend(handles=handles, loc="upper left", frameon=False, fontsize=6, handletextp
ad=0.2,
+               borderaxespad=0.2, labelcolor=INK)
+     ax.text(0.99, 0.01, f"FDR < {ADJ_P_CUTOFF}, |log$_2$FC| $\\geq$ {LOG2FC_CUTOFF:g}",
 transform=ax.transAxes,
+             ha="right", va="bottom", fontsize=5.5, color=INK_2)
+
+     ax.set_xlabel("log$_2$ fold change (EV-SAXN / Total-SAXN)")
+     ax.set_ylabel("$-$log$_{10}$ P (moderated t-test)")
+     ax.set_title(f"EV-SAXN vs Total-SAXN  ({len(results):,} proteins)", loc="left", col
or=INK)
+     ax.set_ylim(0, y.max() * 1.3)
+     ax.set_xlim(np.floor(x.min()) - 1.5, np.ceil(x.max()) + 0.5)
+     ax.spines[["top", "right"]].set_visible(False)
```

Result

```
The file W:\EV vs PAC Total Plasma-Multiple Beads-EncV2score_2023-04-23_17-28-52\differen
tial_analysis\make_figure.py has been updated successfully. (file state is current in you
r context — no need to Read it back)
```

> 🔧 **Edit** `W:\EV vs PAC Total Plasma-Multiple Beads-EncV2score_2023-04-23_17-28-52\differential_analysis\make_figure.py`

```
-             texts.append(
-                 ax.text(row["logFC"], -np.log10(row["P.Value"]), label, fontsize=6, col
or=INK, style="italic")
-             )
```

```diff
+             text = ax.text(row["logFC"], -np.log10(row["P.Value"]), label, fontsize=6, color=INK, style="italic",
+                            zorder=4)
+             text.set_path_effects([pe.withStroke(linewidth=1.6, foreground="white")])
+             texts.append(text)
```

Result

```
The file W:\EV vs PAC Total Plasma-Multiple Beads-EncV2score_2023-04-23_17-28-52\differential_analysis\make_figure.py has been updated successfully. (file state is current in your context — no need to Read it back)
```

> 🔧 **Edit** `W:\EV vs PAC Total Plasma-Multiple Beads-EncV2score_2023-04-23_17-28-52\differential_analysis\make_figure.py`

```diff
- import matplotlib.pyplot as plt
- import numpy as np
+ import matplotlib.patheffects as pe
+ import matplotlib.pyplot as plt
+ import numpy as np
+ from matplotlib.lines import Line2D
```

Result

```
The file W:\EV vs PAC Total Plasma-Multiple Beads-EncV2score_2023-04-23_17-28-52\differential_analysis\make_figure.py has been updated successfully. (file state is current in your context — no need to Read it back)
```

> 🔧 **Edit** `W:\EV vs PAC Total Plasma-Multiple Beads-EncV2score_2023-04-23_17-28-52\differential_analysis\make_figure.py`

```diff
-     n_genes = len((HERE / "ev_enriched_genes.txt").read_text().split())
+     n_genes = len((HERE / "ev_enriched_genes.txt").read_text().splitlines())
```

Result

```
The file W:\EV vs PAC Total Plasma-Multiple Beads-EncV2score_2023-04-23_17-28-52\differential_analysis\make_figure.py has been updated successfully. (file state is current in your context — no need to Read it back)
```

> 🔧 **PowerShell** Re-render the figure

```powershell
..\venv\Scripts\python.exe make_figure.py 2>&1 | Select-Object -Last 15
```

Result

```
Saved EV_vs_Total_volcano_enrichr.png/.pdf/.svg
```

> 🔧 **Read** `W:\EV vs PAC Total Plasma-Multiple Beads-EncV2score_2023-04-23_17-28-52\differential_analysis\EV_vs_Total_volcano_enrichr.png`

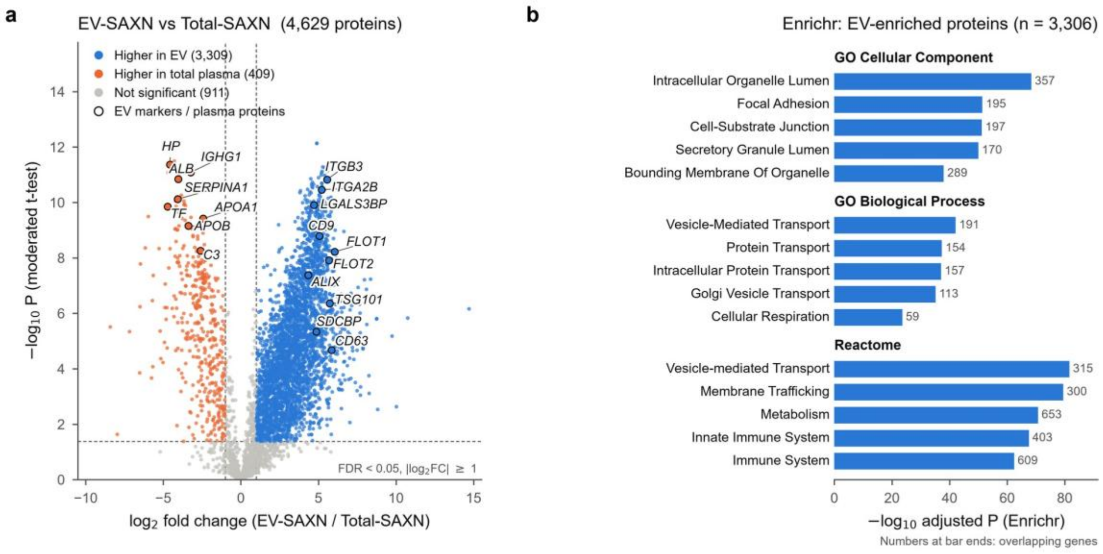


*fig02.jpeg*

**Claude:** The legend still crosses the dashed threshold lines; one more small fix.

> 🔧 **Edit** `W:\EV vs PAC Total Plasma-Multiple Beads-EncV2score_2023-04-23_17-28-52\differential_analysis\make_figure.py`

```diff
-     ax.legend(handles=handles, loc="upper left", frameon=False, fontsize=6, handletextpad=0.2,
-               borderaxespad=0.2, labelcolor=INK)
+     legend = ax.legend(handles=handles, loc="upper left", frameon=True, fontsize=6, handletextpad=0.2,
+                        borderaxespad=0.2, labelcolor=INK, fancybox=False, framealpha=1, edgecolor="none")
+     legend.set_zorder(5)
```

Result

```
The file W:\EV vs PAC Total Plasma-Multiple Beads-EncV2score_2023-04-23_17-28-52\differential_analysis\make_figure.py has been updated successfully. (file state is current in your context — no need to Read it back)
```

> 🔧 **PowerShell** Re-render figure and list outputs

```powershell
..\venv\Scripts\python.exe make_figure.py 2>&1 | Select-Object -Last 5; Get-ChildItem | Select-Object Name,Length | Format-Table -AutoSize
```

Result

```
Saved EV_vs_Total_volcano_enrichr.png/.pdf/.svg

Name                                  Length
----                                  ------
enrichr_EV_enriched.csv               288865
ev_enriched_genes.txt                  24648
ev_only_proteins.csv                    2375
ev_vs_total_analysis.py                 6384
EV_vs_Total_volcano_enrichr.pdf       374392
EV_vs_Total_volcano_enrichr.png       987656
EV_vs_Total_volcano_enrichr.svg       644389
```

```
make_figure.py                          6985
moderated_ttest_EV_vs_Total.csv      1966602
protein_abundance_tic_normalized.csv 2660815
protein_peptides.csv                 1600807
```

🔧 **Read** `W:\EV vs PAC Total Plasma-Multiple Beads-EncV2score_2023-04-23_17-28-52\differential_analysis\EV_vs_Total_volcano_enrichr.png`

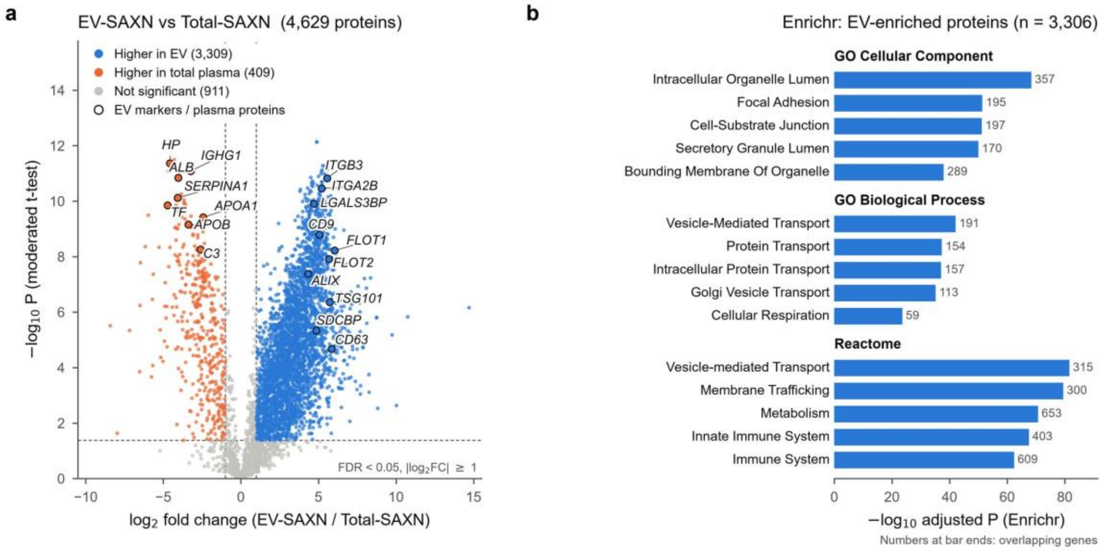


*fig03.jpeg*

**Claude:** Clean now. Sending the figure.

🔧 **SendUserFile**

```json
{
 "files": [
  "W:\\EV vs PAC Total Plasma-Multiple Beads-EncV2score_2023-04-23_17-28-52\\differential_analysis\\EV_vs_Total_volcano_enrichr.png"
 ],
 "caption": "EV-SAXN vs Total-SAXN: volcano (moderated t-test) and Enrichr terms for EV-enriched proteins. PDF/SVG versions are in the same folder.",
 "status": "normal",
 "display": "render"
}
```

Result

```
1 file delivered to user.
  W:\EV vs PAC Total Plasma-Multiple Beads-EncV2score_2023-04-23_17-28-52\differential_analysis\EV_vs_Total_volcano_enrichr.png → file_uuid: 775082e7-2cb8-4065-aaf5-b453c8cbb962
```

🔧 **wrap_up**

```
Skyline now has a "Protein Abundance TIC Normalized" report. A new venv holds proteomics-toolkit 26.9.0. The moderated t-test, Enrichr results and the two-panel figure are in differential_analysis. The Skyline document is unchanged on disk, since the report lives in your Skyline settings.
```

Result

```
Shown in the next-step box. Your closing message is your answer to the user: write it now, in full, as the last thing you say this turn. The box asks your question, so do not ask it again.
```

**Claude:**

The analysis is finished: the Skyline report, the moderated t-test, the Enrichr results and the two-panel figure are all done. Everything is in differential_analysis.

**Skyline report.** The document was already set to normalize by TIC (Peptide Settings › Quantification). I added a report called **Protein Abundance TIC Normalized** to your Skyline report list. It has protein name, accession, gene and description, plus `ProteinAbundance` for each replicate as columns. The export is protein_abundance_tic_normalized.csv.

**Python environment.** I created a new venv at `venv\` with proteomics-toolkit 26.9.0 installed from GitHub. There was already a `.venv` here, but it doesn’t work: it has no `pyvenv.cfg` and seems to be left over from a PRISM install. I didn’t touch it.

**Moderated t-test** (script: ev_vs_total_analysis.py) - **Samples:** 3 EV-SAXN replicates vs 3 Total-SAXN replicates. - **Method:** log2 values and the toolkit’s default empirical-Bayes test for protein-level data with peptide counts. That is limma-trend with intensity and peptide count as covariates. Multiple-testing correction is Benjamini–Hochberg. - **Proteins tested:** 4,629, each measured in at least 2 of 3 replicates in both groups. - **Seen only in EV:** 23 proteins, which can’t be t-tested. They are listed in ev_only_proteins.csv. - **Results** (FDR < 0.05 and |log2FC| ≥ 1): 3,309 proteins higher in EV, 409 higher in total plasma, 911 not significant. The full table is moderated_ttest_EV_vs_Total.csv. - **Skyline flags:** Skyline put a * on 3 values in the Total samples, meaning missing peptides affect comparisons between replicates. I removed the flag and kept the values. - **Sanity check:** - The standard EV markers are strongly higher in EV, at log2FC 4–6: CD9, CD63, TSG101, ALIX, FLOT1/2 and SDCBP. - Common plasma proteins are higher in total plasma: ALB, HP, TF, APOA1, APOB and SERPINA1.

**Figure** (PNG / PDF / SVG, 180 mm wide, Arial, editable text). The script is make_figure.py. - **Left (a):** the volcano plot, with the EV markers and plasma proteins above labelled. - **Right (b):** the top 5 Enrichr terms by adjusted p from GO Cellular Component, GO Biological Process and Reactome. They are dominated by vesicle-mediated transport, membrane trafficking, focal adhesion and secretory granule terms. Results from GO Molecular Function and KEGG are also in enrichr_EV_enriched.csv.

**Things to keep in mind when you interpret this:** - **The fold changes lean toward EV (median log2FC ≈ 2.7).** TIC normalization assumes the two sample types have similar overall composition, which EV and total plasma don’t. In total plasma, a few very abundant proteins take up most of the TIC, so most other proteins look higher in EV. The ranking is meaningful, but the absolute fold changes and the 3,309 count are inflated by this. - **The Enrichr list is very long.** At 3,306 genes, compared against the whole genome with no custom background, the top terms are broad ones such as “Metabolism” and “Immune System”. A stricter cutoff would give more specific EV terms. That’s the choice in the box below.

---

#### User (2026-10-31 22:02)

Keep as is

**Claude:** Okay, the analysis and figure stay as they are. The figure is in differential_analysis as PNG, PDF and SVG. To regenerate everything, run ev_vs_total_analysis.py and then make_figure.py with `venv\Scripts\python.exe`.

### Final figure

The saved figure file, as delivered at the end of the session.

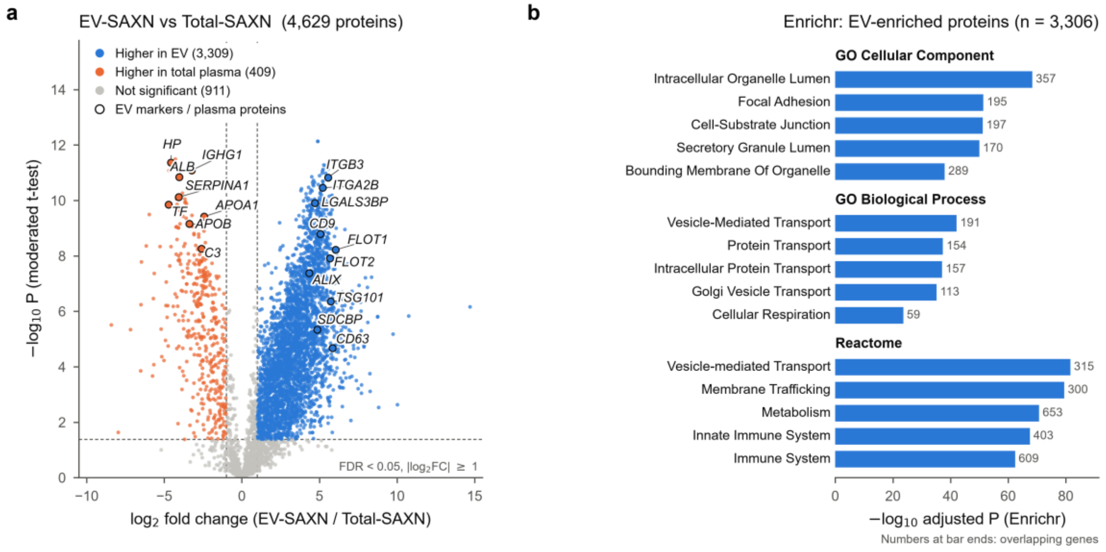


*Final figure*
