## Supporting Note S1: Use Case 1 slide deck for "An AI Connector for Skyline Using the Model Context Protocol"

### Slide 1
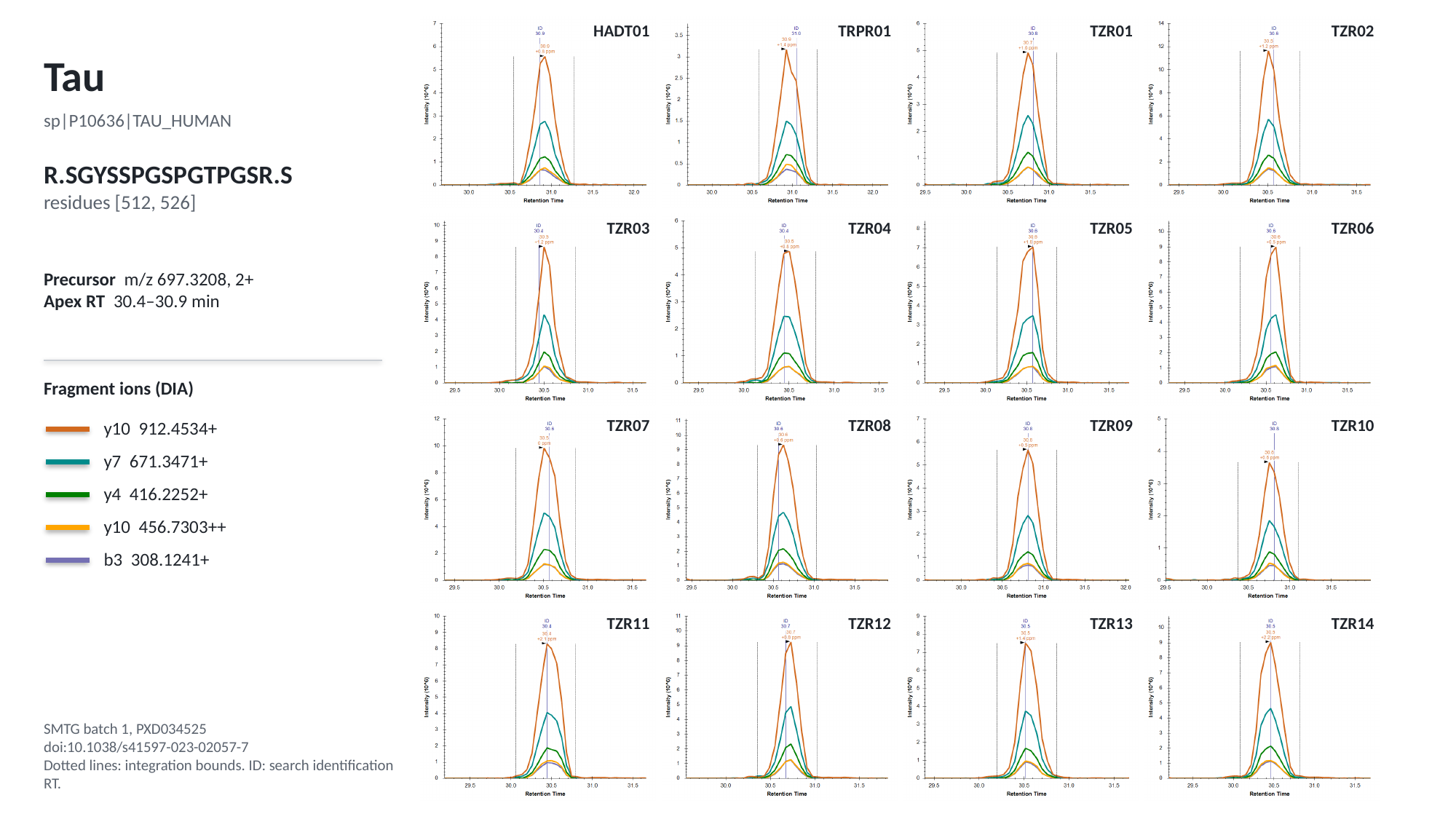

HADT01
TRPR01
TZR01
TZR02
Tau
sp|P10636|TAU_HUMAN
R.SGYSSPGSPGTPGSR.S
residues [512, 526]
TZR03
TZR04
TZR05
TZR06
Precursor m/z 697.3208, 2+
Apex RT 30.4–30.9 min
Fragment ions (DIA)
TZR07
TZR08
TZR09
TZR10
y10 912.4534+
y7 671.3471+
y4 416.2252+
y10 456.7303++
b3 308.1241+
TZR11
TZR12
TZR13
TZR14
SMTG batch 1, PXD034525
doi:10.1038/s41597-023-02057-7
Dotted lines: integration bounds. ID: search identification RT.

### Slide 2
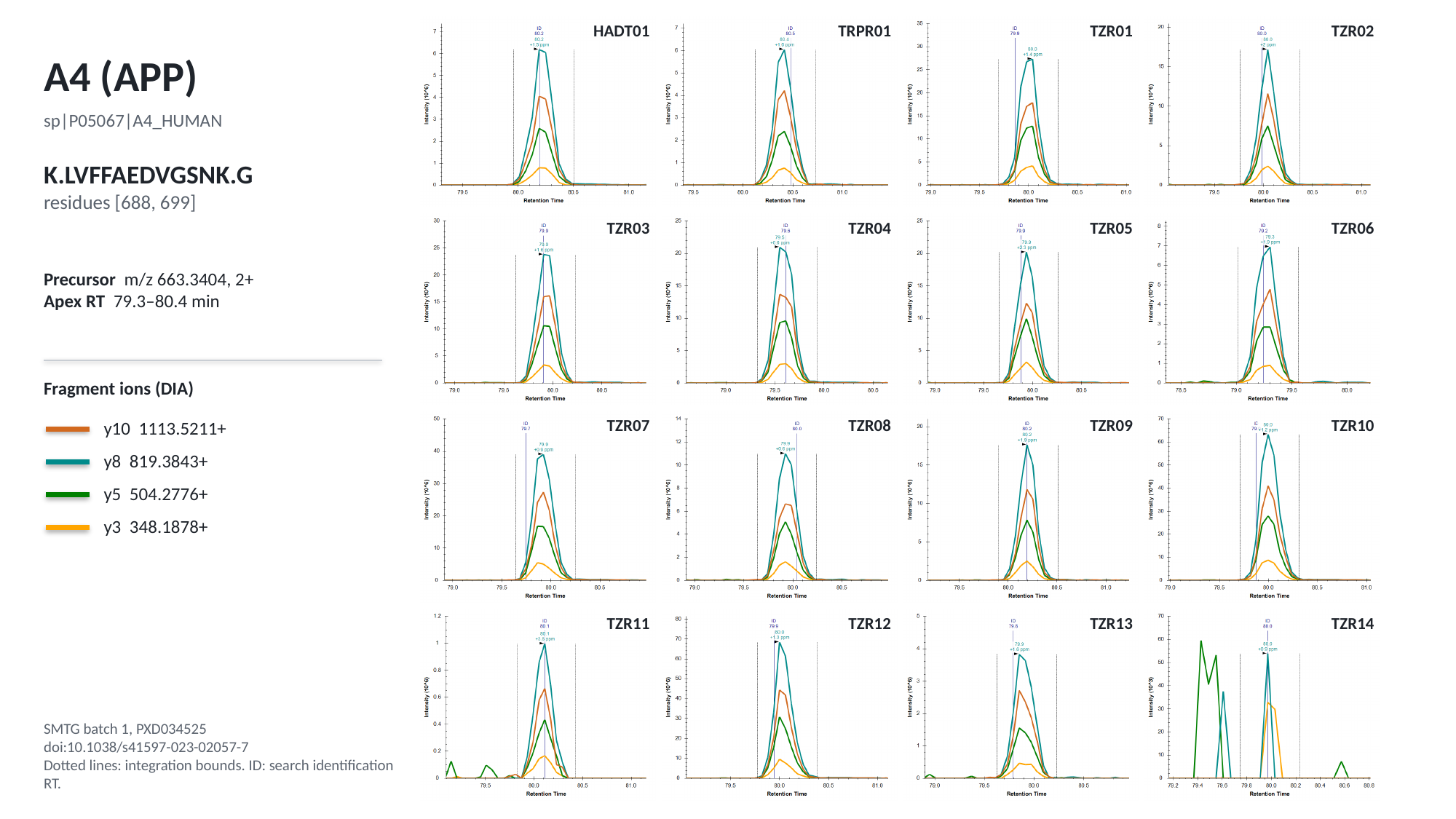

HADT01
TRPR01
TZR01
TZR02
A4 (APP)
sp|P05067|A4_HUMAN
K.LVFFAEDVGSNK.G
residues [688, 699]
TZR03
TZR04
TZR05
TZR06
Precursor m/z 663.3404, 2+
Apex RT 79.3–80.4 min
Fragment ions (DIA)
TZR07
TZR08
TZR09
TZR10
y10 1113.5211+
y8 819.3843+
y5 504.2776+
y3 348.1878+
TZR11
TZR12
TZR13
TZR14
SMTG batch 1, PXD034525
doi:10.1038/s41597-023-02057-7
Dotted lines: integration bounds. ID: search identification RT.
