## Supporting Note S2: Use Case 2 reports, scripts, and results for "An AI Connector for Skyline Using the Model Context Protocol": chat_transcript.pdf

🔧 **PowerShell** Inspect existing venv and prism_output folders

```
Get-ChildItem .venv, prism_output -Force | Select-Object FullName,Length,LastWriteTime | Format-Table -AutoSize; & .\.venv\Scripts\python.exe -m pip list 2>&1 | Select-Object -First 60; git --version
```

```
FullName                                                                                                           Leng

                                                                                                                   th

--------                                                                                                           ----

W:\EV vs PAC Total Plasma-Multiple Beads-EncV2score_2023-04-23_17-28-52\.venv\Lib

W:\EV vs PAC Total Plasma-Multiple Beads-EncV2score_2023-04-23_17-28-52\.venv\Scripts

W:\EV vs PAC Total Plasma-Multiple Beads-EncV2score_2023-04-23_17-28-52\prism_output\prism_run_20261031_131540.log 129…



ResourceUnavailable: Program 'python.exe' failed to run: An error occurred trying to start process 'W:\EV vs PAC Total Plasma-Multiple Beads-EncV2score_2023-04-23_17-28-52\.venv\Scripts\python.exe' with working directory 'W:\EV vs PAC Total Plasma-Multiple Beads-EncV2score_2023-04-23_17-28-52'. The system cannot find the file specified.At line:1 char:415

+ … able -AutoSize; & .\.venv\Scripts\python.exe -m pip list 2>&1 | Selec …

+                   ~~~~~~~~~~~~~~~~~~~~~~~~~~~~~~~~~~~~~~~~~~~~~.

git version 2.55.0.windows.1
```

🔧 **PowerShell** **(error)** Look inside venv and prism log

```
Get-ChildItem .venv -Recurse -Force | Select-Object -First 30 FullName,Length | Format-Table -AutoSize; Get-Content prism_output\prism_run_20261031_131540.log -TotalCount 40
```

```
Exit code 1
FullName

--------

W:\EV vs PAC Total Plasma-Multiple Beads-EncV2score_2023-04-23_17-28-52\.venv\Lib

W:\EV vs PAC Total Plasma-Multiple Beads-EncV2score_2023-04-23_17-28-52\.venv\Scripts

W:\EV vs PAC Total Plasma-Multiple Beads-EncV2score_2023-04-23_17-28-52\.venv\Lib\site-packages

W:\EV vs PAC Total Plasma-Multiple Beads-EncV2score_2023-04-23_17-28-52\.venv\Lib\site-packages\__pycache__

W:\EV vs PAC Total Plasma-Multiple Beads-EncV2score_2023-04-23_17-28-52\.venv\Lib\site-packages\_duckdb-stubs

W:\EV vs PAC Total Plasma-Multiple Beads-EncV2score_2023-04-23_17-28-52\.venv\Lib\site-packages\sklearn

W:\EV vs PAC Total Plasma-Multiple Beads-EncV2score_2023-04-23_17-28-52\.venv\Lib\site-packages\skyline_prism
```

```
W:\EV vs PAC Total Plasma-Multiple Beads-EncV2score_2023-04-23_17-28-52\.venv\Lib\site-packages\skyline_prism-26.4.4.d…

W:\EV vs PAC Total Plasma-Multiple Beads-EncV2score_2023-04-23_17-28-52\.venv\Lib\site-packages\statsmodels

W:\EV vs PAC Total Plasma-Multiple Beads-EncV2score_2023-04-23_17-28-52\.venv\Lib\site-packages\tzdata

W:\EV vs PAC Total Plasma-Multiple Beads-EncV2score_2023-04-23_17-28-52\.venv\Lib\site-packages\tzdata-2026.6.dist-info

W:\EV vs PAC Total Plasma-Multiple Beads-EncV2score_2023-04-23_17-28-52\.venv\Lib\site-packages\urllib3

W:\EV vs PAC Total Plasma-Multiple Beads-EncV2score_2023-04-23_17-28-52\.venv\Lib\site-packages\urllib3-2.8.0.dist-info

W:\EV vs PAC Total Plasma-Multiple Beads-EncV2score_2023-04-23_17-28-52\.venv\Lib\site-packages\wrapt

W:\EV vs PAC Total Plasma-Multiple Beads-EncV2score_2023-04-23_17-28-52\.venv\Lib\site-packages\xgboost

W:\EV vs PAC Total Plasma-Multiple Beads-EncV2score_2023-04-23_17-28-52\.venv\Lib\site-packages\yaml

W:\EV vs PAC Total Plasma-Multiple Beads-EncV2score_2023-04-23_17-28-52\.venv\Lib\site-packages\sklearn\__pycache__

W:\EV vs PAC Total Plasma-Multiple Beads-EncV2score_2023-04-23_17-28-52\.venv\Lib\site-packages\sklearn\_build_utils

W:\EV vs PAC Total Plasma-Multiple Beads-EncV2score_2023-04-23_17-28-52\.venv\Lib\site-packages\sklearn\_loss

W:\EV vs PAC Total Plasma-Multiple Beads-EncV2score_2023-04-23_17-28-52\.venv\Lib\site-packages\sklearn\covariance

W:\EV vs PAC Total Plasma-Multiple Beads-EncV2score_2023-04-23_17-28-52\.venv\Lib\site-packages\sklearn\cross_decompos…

W:\EV vs PAC Total Plasma-Multiple Beads-EncV2score_2023-04-23_17-28-52\.venv\Lib\site-packages\sklearn\datasets

W:\EV vs PAC Total Plasma-Multiple Beads-EncV2score_2023-04-23_17-28-52\.venv\Lib\site-packages\sklearn\decomposition

W:\EV vs PAC Total Plasma-Multiple Beads-EncV2score_2023-04-23_17-28-52\.venv\Lib\site-packages\sklearn\ensemble

W:\EV vs PAC Total Plasma-Multiple Beads-EncV2score_2023-04-23_17-28-52\.venv\Lib\site-packages\sklearn\experimental

W:\EV vs PAC Total Plasma-Multiple Beads-EncV2score_2023-04-23_17-28-52\.venv\Lib\site-packages\sklearn\externals

W:\EV vs PAC Total Plasma-Multiple Beads-EncV2score_2023-04-23_17-28-52\.venv\Lib\site-packages\sklearn\feature_extrac…

W:\EV vs PAC Total Plasma-Multiple Beads-EncV2score_2023-04-23_17-28-52\.venv\Lib\site-packages\sklearn\feature_select…

W:\EV vs PAC Total Plasma-Multiple Beads-EncV2score_2023-04-23_17-28-52\.venv\Lib\site-packages\sklearn\frozen

W:\EV vs PAC Total Plasma-Multiple Beads-EncV2score_2023-04-23_17-28-52\.venv\Lib\site-packages\sklearn\gaussian_proce…



Get-Content: Access to the path 'W:\EV vs PAC Total Plasma-Multiple Beads-EncV2score_2023-04-23_17-28-52\prism_output\prism_run_20261031_131540.log' is denied.
```

```
cd "<scratchpad>" && git clone --depth 1 https://github.com/uw-maccosslab/proteomics-toolkit.git 2>&1 | tail -2 && ls proteomics-toolkit && cat proteomics-toolkit/README.md | head -150
```

```
Cloning into 'proteomics-toolkit'...
CLAUDE.md
LICENSE
README.md
```

For small sample sizes, prefer empirical Bayes variance shrinkage: set
`config.statistical_test_method = 'moderated_linear_model'` and choose a
`config.moderation` prior, by the names Skyline-PRISM uses. Left unset it is
… (106 more lines not shown)
````

🔧 **skyline_get_report_doc_topics**

```
Name    ColumnCount

Protein 12

ProteinResults  8

Peptides        38

PeptideResults  34

Precursors      46

PrecursorResults        72

PrecursorResultsSummary 25

Transitions     29

TransitionResults       120

TransitionResultsSummary        19

Replicate       21

AuditLog        12
```

🔧 **Bash** Check quant settings and toolkit Skyline import docs

```
S="<scratchpad>"; grep -o '<peptide_quantification[^>]*' "$S/doc_settings.xml"; grep -n -i 'abundance\|ProteinAbundance\|Protein Result' "$S/proteomics-toolkit/docs/02-data-import.md" | head -30
```

```
(Bash completed with no output)
```

🔧 **skyline_get_report_doc_topic** `topic=ProteinResults`

```
ProteinResults
```
```

```
Name    Description     Type

ProteinResults  Protein Results KeyValuePair`2

ReplicateIndex  Replicate Index Number

ReplicateName   The replicate name assigned to the data during import.  Text

FileIndex       File Index      Number

ProteinAbundance        A number representing the abundance of the molecule list. Usually the sum of the transition peak areas, but may be different depending on the normalization method specified in the Molecule Quantification settings.        Number

ProteinAbundanceRaw     A number representing the abundance of the molecule list. Usually the sum of the transition peak areas, but may be different depending on the normalization method specified in the Molecule Quantification settings. Available even when missing data impacts comparisons between replicates.        Number

ProteinAbundanceStrict  A number representing the abundance of the molecule list. Usually the sum of the transition peak areas, but may be different depending on the normalization method specified in the Molecule Quantification settings. Unavailable when missing data impacts comparisons between replicates.   Number

ProteinAbundanceMessage Warning if missing data impacts comparisons of "Protein Abundance" between replicates   Text
```

🔧 **Bash** Show TIC setting lines and toolkit import docs

```
S="<scratchpad>"; grep -n 'tic' "$S/doc_settings.xml" | head; sed -n 1,200p "$S/proteomics-toolkit/docs/02-data-import.md"
```

````
14:      <static_modifications>
15:        <static_modification name="Carbamidomethyl (C)" aminoacid="C" formula="H3C2NO" unimod_id="4" short_name="CAM" />
16:      </static_modifications>
19:    <quantification weighting="none" fit="none" normalization="tic" ms_level="2" />
142:    <group_comparison name="Bead Comparison" control_annotation="Group" control_value="PAC Total Plasma-Hydroxyl" case_value="Particle-SAX" avg_tech_replicates="false" normalization_method="tic" summarization_method="averaging" confidence_level="95" per_protein="true">
# Data Import

[← Back to overview](01-overview.md)

Three input formats are supported out of the box:

- [Skyline CSV](#skyline-csv) - legacy v1-style workflow
- [PRISM parquet](#prism-parquet) - recommended for batch-corrected data
- [DIA-NN pg_matrix.tsv](#dia-nn-pg_matrixtsv) - DIA-NN protein-group matrix

## Skyline CSV

```python
protein_data, metadata, peptide_data = ptk.load_skyline_data(
    protein_file  = 'proteins.csv',
    metadata_file = 'metadata.csv',
    peptide_file  = 'peptides.csv',   # optional
)

```
py -3.12 -m venv venv 2>&1; if (-not $?) { python -m venv venv }; .\venv\Scripts\python.exe -m pip install -q --upgrade pip 2>&1 | Select-Object -Last 2; .\venv\Scripts\python.exe -m pip install -q "git+https://github.com/uw-maccosslab/proteomics-toolkit.git" adjustText 2>&1 | Select-Object -Last 5; .\venv\Scripts\python.exe -c "import proteomics_toolkit as p; print(p.__version__)"
```

```
x = d[cols].apply(pd.to_numeric, errors='coerce')
ev=cols[:3]; tot=cols[3:]
print(pd.crosstab(x[ev].gt(0).sum(axis=1), x[tot].gt(0).sum(axis=1)))
print(d[d.ProteinGene.isna()].ProteinName.tolist())
pep = pd.read_csv("differential_analysis/protein_peptides.csv"); print(pep.groupby('ProteinName').size().describe())
EOF
```

```
EV13_SAXN_12mz_10 ProteinAbundance float64 non-numeric: 0 []

EV14_SAXN_12mz_17 ProteinAbundance float64 non-numeric: 0 []

EV15_SAXN_12mz_31 ProteinAbundance float64 non-numeric: 0 []

Total01_SAXN_12mz_41 ProteinAbundance float64 non-numeric: 0 []

Total02_SAXN_12mz_39 ProteinAbundance str non-numeric: 1 <ArrowStringArray>

['*6.9156E+7']

Length: 1, dtype: str

Total03_SAXN_12mz_37 ProteinAbundance str non-numeric: 2 <ArrowStringArray>

['*3.5203E+6', '*1.6178E+7']

Length: 2, dtype: str

col_0   0   1   2     3

row_0

1       0   1   0     1

2       1   3   1     6

3      22  28  75  4547

['sp|A6NNC1|P12LL_HUMAN', 'tr|A0A1B0GUL7|A0A1B0GUL7_HUMAN', 'sp|Q6ZSR9|YJ005_HUMAN', 'tr|A0A0J9YY99|A0A0J9YY99_HUMAN',
'tr|A0A0G2JRQ6|A0A0G2JRQ6_HUMAN', 'sp|Q8N6K4|YP021_HUMAN', 'sp|A6NIZ1|RP1BL_HUMAN']

count    4685.000000

mean        8.912487

std        12.946007

min         1.000000

25%         2.000000

50%         5.000000

75%        11.000000

max       260.000000

dtype: float64
```

🔧 **Bash** Read enrichment function signature and logFC handling

```
S="<scratchpad>/proteomics-toolkit/proteomics_toolkit"; sed -n 283,330p $S/enrichment.py; grep -n 'fold_change_threshol
d' $S/statistical_analysis.py | head -8; grep -n '"logFC"\] = \|logFC.*=.*mean' $S/statistical_analysis.py | head
```

```python
MIN_VALID_PER_GROUP = 2  # quantified (>0) in at least 2 of 3 replicates in each group
ADJ_P_CUTOFF = 0.05
LOG2FC_CUTOFF = 1.0

ENRICHR_LIBRARIES = [
    "GO_Cellular_Component_2023",
    "GO_Biological_Process_2023",
    "GO_Molecular_Function_2023",
    "Reactome_2022",
    "KEGG_2021_Human",
]


def load_abundances():
    report = pd.read_csv(PROTEIN_REPORT, dtype=str)
    samples = EV_REPS + TOTAL_REPS
    values = pd.DataFrame(index=report.index)
    for rep in samples:
        col = report[f"{rep} ProteinAbundance"]
        # Skyline prefixes "*" when missing peptides affect between-replicate comparison
        flagged = col.str.startswith("*", na=False)
        if flagged.any():
            print(f"  {rep}: {flagged.sum()} value(s) flagged '*' by Skyline, kept")
        values[rep] = pd.to_numeric(col.str.lstrip("*"), errors="coerce")
    values = values.where(values > 0)  # zeros are missing, not zero abundance

    peptides = pd.read_csv(PEPTIDE_REPORT)
    n_peptides = peptides.groupby("ProteinName")["PeptideModifiedSequence"].nunique()

    data = pd.DataFrame(
        {
            "Protein": report["ProteinName"],
            "Description": report["ProteinDescription"].str.replace(r" OS=.*$", "", regex=True),
            "Protein Gene": report["ProteinGene"],
            "UniProt_Accession": report["ProteinAccession"],
            "UniProt_Entry_Name": report["ProteinPreferredName"],
        }
    )
    data = pd.concat([data, values], axis=1)
    data["n_peptides"] = data["Protein"].map(n_peptides).astype(float)
    data.index = data["Protein"]
    data.index.name = None
    return data


def main():
    print("Loading Skyline TIC-normalized protein abundances...")
    data = load_abundances()
    n_ev = data[EV_REPS].notna().sum(axis=1)
    n_tot = data[TOTAL_REPS].notna().sum(axis=1)

    ev_only = data[(n_ev >= MIN_VALID_PER_GROUP) & (n_tot == 0)]
    ev_only[["Protein", "Protein Gene", "Description", "n_peptides"] + EV_REPS].to_csv(
        HERE / "ev_only_proteins.csv", index=False
    )

    keep = (n_ev >= MIN_VALID_PER_GROUP) & (n_tot >= MIN_VALID_PER_GROUP)
    tested = data[keep]
    print(
        f"  {len(data)} proteins in report; {keep.sum()} quantified in >= {MIN_VALID_PER_GROUP}/3 "
        f"replicates of both groups; {len(ev_only)} seen only in EV"
    )

    sample_metadata = {rep: {"Group": STUDY, "Replicate": rep} for rep in EV_REPS}
    sample_metadata.update({rep: {"Group": REFERENCE, "Replicate": rep} for rep in TOTAL_REPS})

    config = ptk.StatisticalConfig()
```

```
    config.analysis_type = "unpaired"
    config.statistical_test_method = "moderated_linear_model"
    config.group_column = "Group"
    config.group_labels = [REFERENCE, STUDY]  # [reference, study] -> logFC = log2(EV / Total)
    config.correction_method = "fdr_bh"
    config.p_value_threshold = ADJ_P_CUTOFF
    config.fold_change_threshold = LOG2FC_CUTOFF
    config.log_transform_before_stats = True
    config.log_base = "log2"
    config.validate()

    annotations = tested.iloc[:, :5].copy()
    results = ptk.run_comprehensive_statistical_analysis(
        tested, sample_metadata, config, protein_annotations=annotations
    )

    # Confirm the sign convention directly from the data rather than trusting labels
    log_ev = np.log2(tested[EV_REPS]).mean(axis=1)
    log_tot = np.log2(tested[TOTAL_REPS]).mean(axis=1)
    observed = (log_ev - log_tot).reindex(results["Protein"]).to_numpy()
    sign_agreement = np.nanmean(np.sign(observed) == np.sign(results["logFC"].to_numpy()))
    print(f"  logFC sign agrees with log2(mean EV) - log2(mean Total) for {sign_agreement:.1%}")
    if sign_agreement < 0.5:
        results["logFC"] = -results["logFC"]
        if "t" in results:
            results["t"] = -results["t"]
        print("  flipped logFC so that positive = higher in EV")

    results["n_peptides"] = results["Protein"].map(tested["n_peptides"])
    results["Direction"] = np.select(
        [
            (results["adj.P.Val"] < ADJ_P_CUTOFF) & (results["logFC"] >= LOG2FC_CUTOFF),
            (results["adj.P.Val"] < ADJ_P_CUTOFF) & (results["logFC"] <= -LOG2FC_CUTOFF),
        ],
        ["EV enriched", "Total plasma enriched"],
        default="Not significant",
    )
    results = results.sort_values("P.Value")
    results.to_csv(HERE / "moderated_ttest_EV_vs_Total.csv", index=False)
    print(results["Direction"].value_counts().to_string())
    print(f"  test_method: {results['test_method'].iloc[0] if 'test_method' in results else 'n/a'}")

    ev_genes = (
        results.loc[results["Direction"] == "EV enriched", "Protein Gene"].dropna().str.split(";").str[0]
    )
    ev_genes = sorted(set(g.strip() for g in ev_genes if g.strip()))
    (HERE / "ev_enriched_genes.txt").write_text("\n".join(ev_genes) + "\n")
    print(f"Running Enrichr on {len(ev_genes)} EV-enriched genes...")

    enrich_config = ptk.EnrichmentConfig(enrichr_libraries=ENRICHR_LIBRARIES, pvalue_cutoff=1.0, top_n=100)
    enrichment = ptk.run_enrichment_analysis(ev_genes, config=enrich_config, description="EV-SAXN enriched")
    enrichment = enrichment.sort_values("Adj_P_Value")
    enrichment.to_csv(HERE / "enrichr_EV_enriched.csv", index=False)
    print(enrichment[["Library", "Term", "Adj_P_Value", "N_Genes"]].head(25).to_string(index=False))


if __name__ == "__main__":
    main()
```

🔧 **Skill** `skill=dataviz`

```
Launching skill: dataviz
```

🔧 **update_plan** `done=[4, 5], start=6`

```
Plan updated: step 6 of 6 is in progress.
```

🔧 **Bash** Read the reference palette

```
cd "C:/Users/macco/AppData/Local/Temp/claude/bundled-skills/2.1.309/b2ac63a0a6c135daefa49b77a8545b37/dataviz" && sed -n 1,80p references/palette.md
```

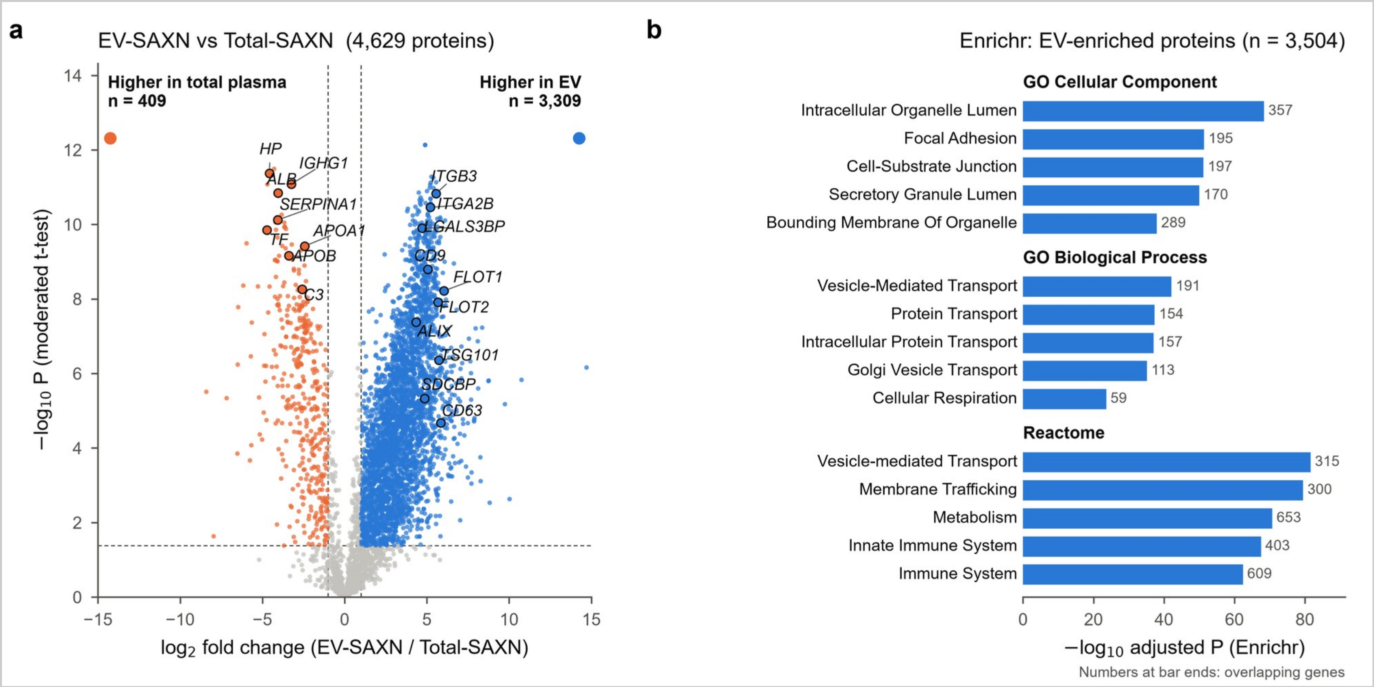


🔧 **Edit** `W:\EV vs PAC Total Plasma-Multiple Beads-EncV2score_2023-04-23_17-28-52\differential_analysis\make_figure.py`

```
-     n_ev = (results["Direction"] == "EV enriched").sum()
-     n_tot = (results["Direction"] == "Total plasma enriched").sum()
-     ax.text(0.98, 0.98, f"Higher in EV\nn = {n_ev:,}", transform=ax.transAxes, ha="right", va="top",
-             color=INK, fontsize=6.5, fontweight="bold")
-     ax.text(0.02, 0.98, f"Higher in total plasma\nn = {n_tot:,}", transform=ax.transAxes, ha="left", va="top",
-             color=INK, fontsize=6.5, fontweight="bold")
-     for xpos, color in ((0.98, EV_COLOR), (0.02, TOTAL_COLOR)):
-         ax.scatter([xpos + (-0.005 if xpos > 0.5 else 0.005)], [0.86], transform=ax.transAxes, s=14, c=color,
-                    clip_on=False)
-
-     ax.set_xlabel("log$_2$ fold change (EV-SAXN / Total-SAXN)")
-     ax.set_ylabel("$-$log$_{10}$ P (moderated t-test)")
-     ax.set_title(f"EV-SAXN vs Total-SAXN  ({len(results):,} proteins)", loc="left", color=INK)
-     ax.set_ylim(0, y.max() * 1.18)
-     lim = np.ceil(np.abs(x).max())
-     ax.set_xlim(-lim, lim)
-     ax.spines[["top", "right"]].set_visible(False)
+     n_ev = (results["Direction"] == "EV enriched").sum()
+     n_tot = (results["Direction"] == "Total plasma enriched").sum()
+     n_ns = (results["Direction"] == "Not significant").sum()
+     handles = [
+         Line2D([], [], ls="", marker="o", ms=4, mew=0, color=EV_COLOR, label=f"Higher in EV ({n_ev:,})"),
+         Line2D([], [], ls="", marker="o", ms=4, mew=0, color=TOTAL_COLOR, label=f"Higher in total plasma ({n_tot:,})"),
+         Line2D([], [], ls="", marker="o", ms=4, mew=0, color=NS_COLOR, label=f"Not significant ({n_ns:,})"),
+         Line2D([], [], ls="", marker="o", ms=4, mfc="none", mec=INK, mew=0.6, label="EV markers / plasma proteins"),
+     ]
+     ax.legend(handles=handles, loc="upper left", frameon=False, fontsize=6, handletextpad=0.2,
+               borderaxespad=0.2, labelcolor=INK)
+     ax.text(0.99, 0.01, f"FDR < {ADJ_P_CUTOFF}, |log$_2$FC| $\\geq$ {LOG2FC_CUTOFF:g}", transform=ax.transAxes,
+             ha="right", va="bottom", fontsize=5.5, color=INK_2)
+
+     ax.set_xlabel("log$_2$ fold change (EV-SAXN / Total-SAXN)")
+     ax.set_ylabel("$-$log$_{10}$ P (moderated t-test)")
```

🔧 **PowerShell** Re-render the figure

```
..\venv\Scripts\python.exe make_figure.py 2>&1 | Select-Object -Last 15
```

```
Saved EV_vs_Total_volcano_enrichr.png/.pdf/.svg
```

🔧 **Read** `W:\EV vs PAC Total Plasma-Multiple Beads-EncV2score_2023-04-23_17-28-52\differential_analysis\EV_vs_Total_volcano_enrichr.png`

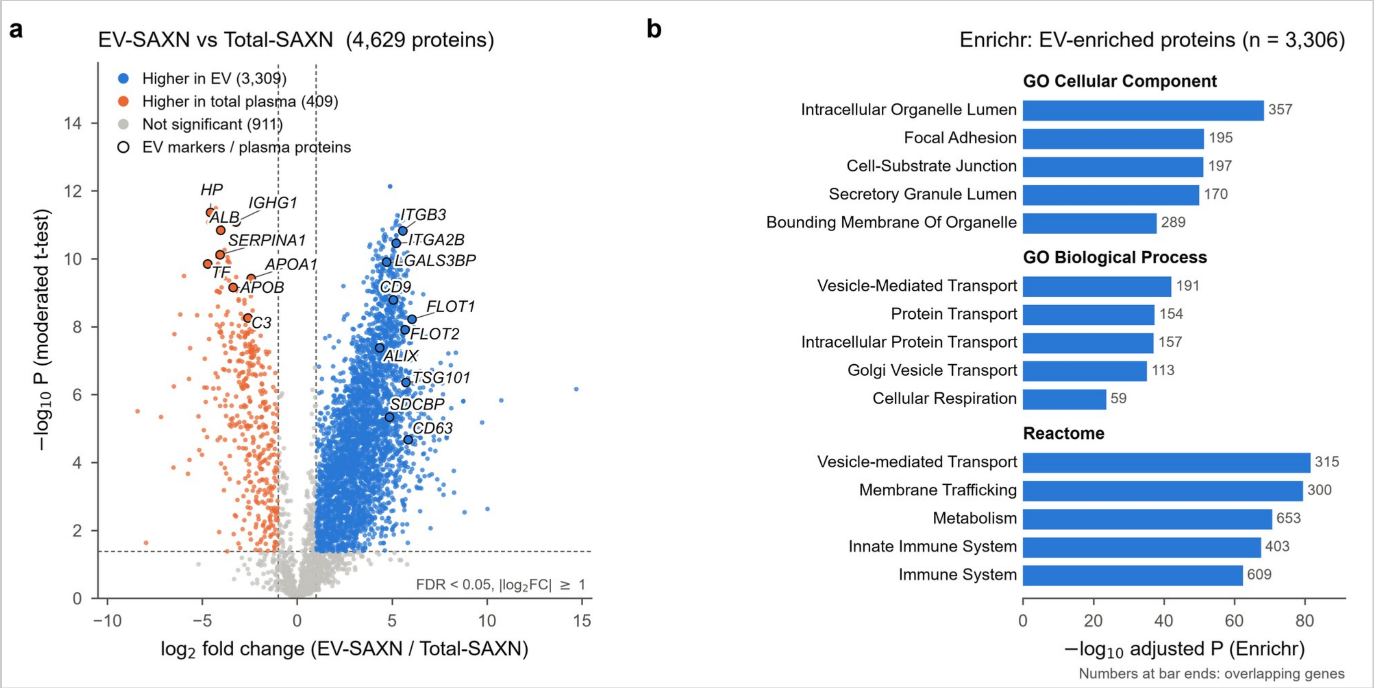


**Claude:**

The legend still crosses the dashed threshold lines; one more small fix.

🔧 **Edit** `W:\EV vs PAC Total Plasma-Multiple Beads-EncV2score_2023-04-23_17-28-52\differential_analysis\make_figure.py`

```
-     ax.legend(handles=handles, loc="upper left", frameon=False, fontsize=6, handletextpad=0.2,
-               borderaxespad=0.2, labelcolor=INK)
+     legend = ax.legend(handles=handles, loc="upper left", frameon=True, fontsize=6, handletextpad=0.2,
+                        borderaxespad=0.2, labelcolor=INK, fancybox=False, framealpha=1, edgecolor="none")
+     legend.set_zorder(5)
```

```
The file W:\EV vs PAC Total Plasma-Multiple Beads-EncV2score_2023-04-23_17-28-52\differential_analysis\make_figure.py has been updated successfully. (file state is current in your context — no need to Read it back)
```

🔧 **PowerShell** Re-render figure and list outputs

```
..\venv\Scripts\python.exe make_figure.py 2>&1 | Select-Object -Last 5; Get-ChildItem | Select-Object Name,Length | Format-Table -AutoSize
```

```
Saved EV_vs_Total_volcano_enrichr.png/.pdf/.svg



Name                                  Length

----                                  ------

enrichr_EV_enriched.csv               288865

ev_enriched_genes.txt                  24648

ev_only_proteins.csv                    2375

ev_vs_total_analysis.py                 6384

EV_vs_Total_volcano_enrichr.pdf       374392

EV_vs_Total_volcano_enrichr.png       987656
```

```
EV_vs_Total_volcano_enrichr.svg       644389

make_figure.py                          6985

moderated_ttest_EV_vs_Total.csv      1966602

protein_abundance_tic_normalized.csv 2660815

protein_peptides.csv                 1600807
```

🔧 **Read** `W:\EV vs PAC Total Plasma-Multiple Beads-EncV2score_2023-04-23_17-28-52\differential_analysis\EV_vs_Total_volcano_enrichr.png`

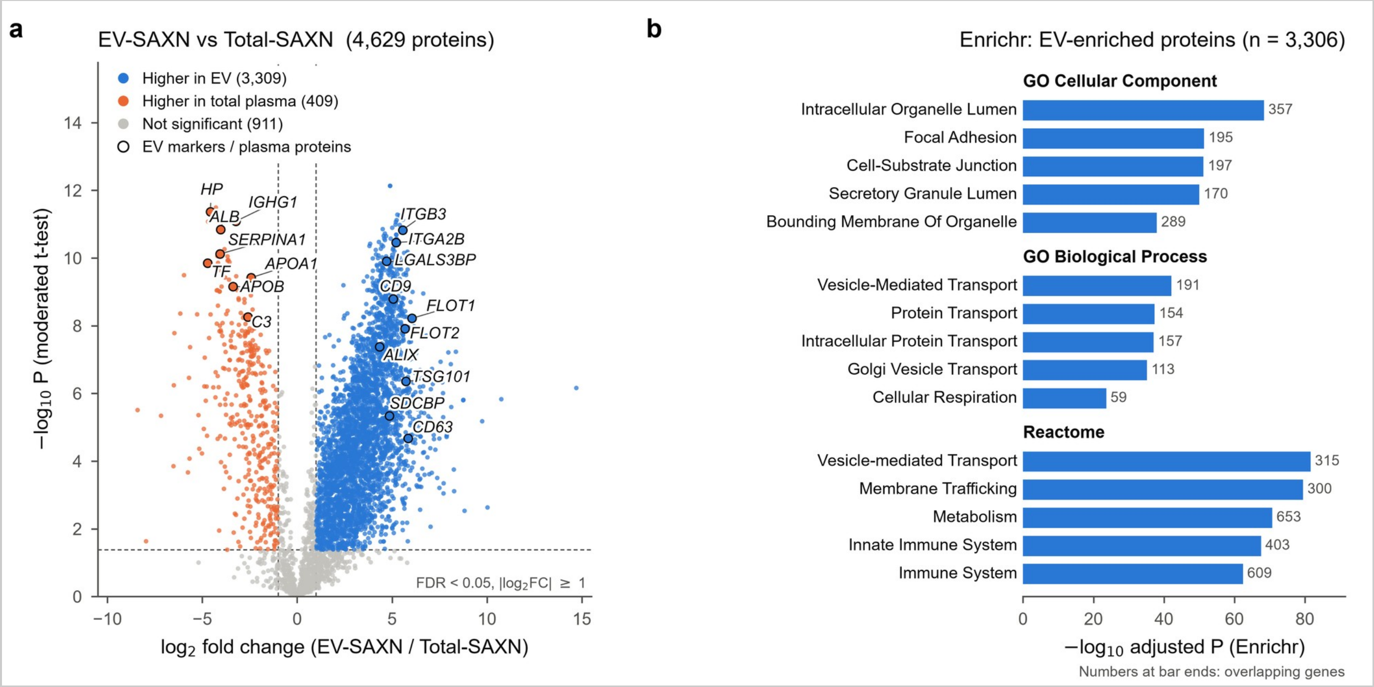



**Claude:**

Clean now. Sending the figure.

🔧 **SendUserFile**

```
{
 "files": [
  "W:\\EV vs PAC Total Plasma-Multiple Beads-EncV2score_2023-04-23_17-28-52\\differential_analysis\\EV_vs_Total_volcano_enrichr.png"
 ],
 "caption": "EV-SAXN vs Total-SAXN: volcano (moderated t-test) and Enrichr terms for EV-enriched proteins. PDF/SVG versions are in the same folder.",
 "status": "normal",
 "display": "render"
}
```

### Final figure

The saved figure file, as delivered at the end of the session.

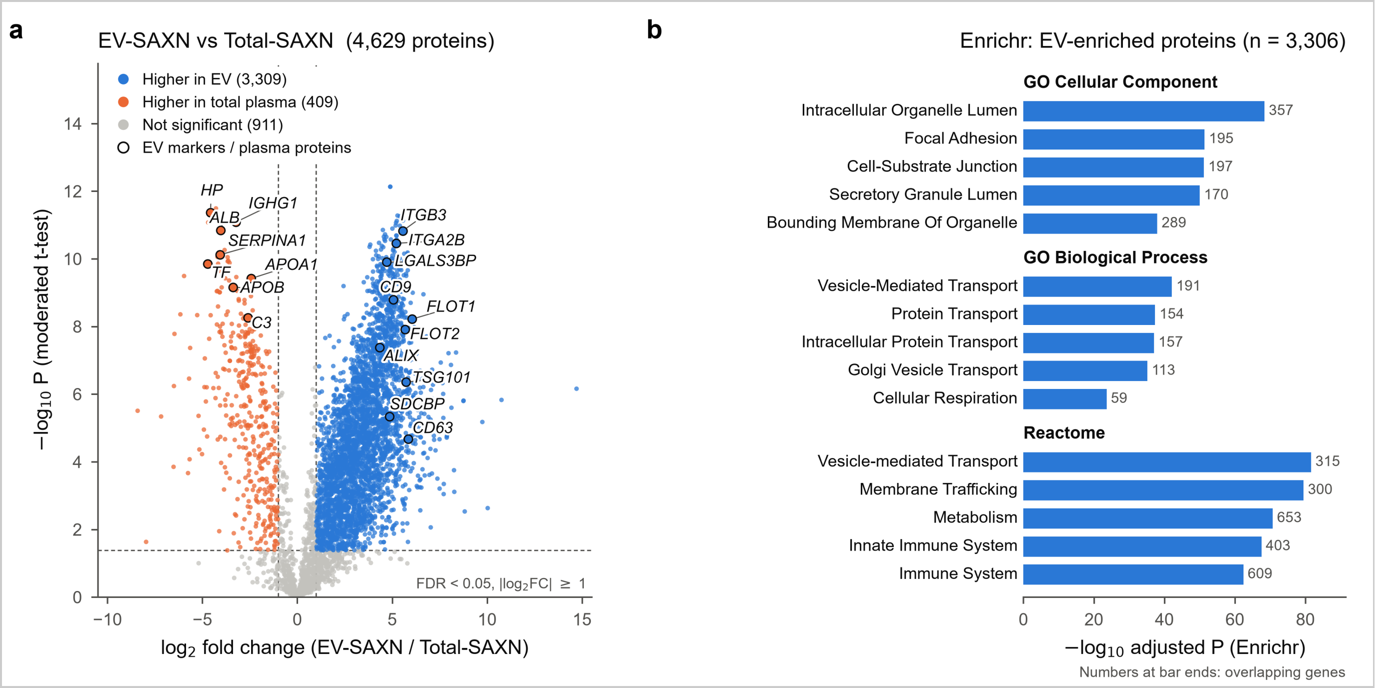
