## Supporting Note S2: Use Case 2 reports, scripts, and results for "An AI Connector for Skyline Using the Model Context Protocol": session_summary.pdf

### Differential analysis: EV-SAXN vs Total-SAXN plasma

Chat transcript with Claude Code, 2026-10-31

### Request

> I would like to perform a differential analysis of the data in the active skyline document. Please generate a report in Skyline that contains each of the protein quantities normalized by the TIC. Using python with a virtual environment installed in this folder. Perform a moderated t-test between the protein abundance of the EV-SAXN replicates (EV Enriched Particles) and the Total-SAXN (total Plasma) quantities using https://github.com/uw-maccosslab/proteomics-toolkit. Make a publication quality figure that has a volcano plot of these differences on the left and on the right shows an Enrichr analysis of proteins enriched in the EV SAXN samples.

### What Claude did

#### 1. Inspected the Skyline document and folder

- Document: `EV vs PAC Total Plasma-Multiple Beads-EncV2score.sky` with 4,685 proteins, 41,755 peptides and 15 replicates.
- Replicates used: EV-SAXN = `EV13_SAXN_12mz_10`, `EV14_SAXN_12mz_17`, `EV15_SAXN_12mz_31`. Total-SAXN = `Total01_SAXN_12mz_41`, `Total02_SAXN_12mz_39`, `Total03_SAXN_12mz_37`.
- The existing `.venv` in the folder was broken (no `pyvenv.cfg`, apparently left over from a PRISM install), so it was left untouched and a new `venv\` was created.
- The document’s Peptide Settings › Quantification was already set to normalize by TIC, so Skyline’s `ProteinAbundance` column is the TIC-normalized protein quantity.

#### 2. Created the TIC-normalized protein report in Skyline

A report named **Protein Abundance TIC Normalized** was added to Skyline’s report list. Columns: ProteinName, ProteinAccession, ProteinPreferredName, ProteinGene, ProteinDescription, and ReplicateName / ProteinAbundance pivoted by replicate. It was exported to `protein_abundance_tic_normalized.csv`. A second export, ProteinName / PeptideModifiedSequence (`protein_peptides.csv`), gave per-protein peptide counts.

#### 3. Set up Python

`py -3.12 -m venv venv`, then `pip install git+https://github.com/uw-maccosslab/proteomics-toolkit.git adjustText`. The installed proteomics-toolkit version is 26.9.0. Note: the folder is on the network share `\\maccoss-nas\home`.

#### 4. Data checks

- No duplicate proteins and no decoys. 7 proteins have no gene name.

- Skyline flagged 3 Total-SAXN values with `*` (missing peptides affect comparison between replicates). The flag was removed and the values kept.
- Zeros were treated as missing. 4,547 proteins were quantified in all 6 samples.

#### 5. Moderated t-test (`ev_vs_total_analysis.py`)

- Filter: quantified in at least 2 of 3 replicates in both groups, giving **4,629 proteins tested**. **23 proteins seen only in EV** are listed in `ev_only_proteins.csv`.
- Method: `StatisticalConfig` with `statistical_test_method = 'moderated_linear_model'`, unpaired, log2, BH FDR. The toolkit chose its default prior for protein-level data with peptide counts: **limma-trend with intensity and peptide count as covariates** (d0 = 1.95).
- logFC = log2(EV / Total). The sign was checked against the raw group means and agreed for 100% of proteins.
- Results at FDR < 0.05 and |log2FC| ≥ 1:

| Direction | Proteins |
| --- | --- |
| Higher in EV | 3,309 |
| Higher in total plasma | 409 |
| Not significant | 911 |

**Sanity check.** Canonical EV markers were strongly higher in EV and classic plasma proteins were higher in total plasma:

| Gene | log2FC | adj. P | Direction |
| --- | --- | --- | --- |
| FLOT1 | 6.05 | 9.0e-08 | EV |
| CD63 | 5.84 | 5.3e-05 | EV |
| TSG101 | 5.73 | 2.2e-06 | EV |
| FLOT2 | 5.67 | 1.5e-07 | EV |
| ITGB3 | 5.55 | 3.6e-09 | EV |
| CD9 | 5.06 | 3.6e-08 | EV |
| SDCBP | 4.86 | 1.5e-05 | EV |
| PDCD6IP (ALIX) | 4.34 | 3.6e-07 | EV |
| TF | −4.72 | 8.4e-09 | Total |
| HP | −4.58 | 3.4e-09 | Total |
| SERPINA1 | −4.07 | 7.1e-09 | Total |
| ALB | −4.04 | 3.6e-09 | Total |
| APOB | −3.39 | 2.1e-08 | Total |
| APOA1 | −2.43 | 1.4e-08 | Total |

#### 6. Enrichr analysis

There were 3,306 unique gene symbols for the EV-enriched proteins (`ev_enriched_genes.txt`). They were run through `ptk.run_enrichment_analysis` against GO Cellular Component 2023, GO Biological Process 2023, GO

Molecular Function 2023, Reactome 2022 and KEGG 2021 Human. All results are in `enrichr_EV_enriched.csv`. Top terms by adjusted P:

| Library | Term | Adj. P | Genes |
|---|---|---|---|
| Reactome | Vesicle-mediated Transport | 2.5e-82 | 315 |
| Reactome | Membrane Trafficking | 3.3e-80 | 300 |
| GO CC | Intracellular Organelle Lumen | 4.0e-69 | 357 |
| Reactome | Neutrophil Degranulation | 8.5e-58 | 228 |
| Reactome | Platelet Activation, Signaling And Aggregation | 6.1e-55 | 154 |
| GO CC | Focal Adhesion | 4.0e-52 | 195 |
| GO CC | Secretory Granule Lumen | 9.9e-51 | 170 |
| GO MF | Cadherin Binding | 8.6e-50 | 171 |
| GO BP | Vesicle-Mediated Transport | 7.3e-43 | 191 |
| KEGG | Endocytosis | 2.5e-41 | 137 |

#### 7. Publication figure (`make_figure.py`)

The figure is 180 mm wide, in Arial, saved as PNG (600 dpi), PDF and SVG with editable text.

- **(a)** Volcano plot of −log10 P against log2FC. Dashed lines mark FDR 0.05 and |log2FC| = 1. EV markers and plasma proteins are labelled.
- **(b)** The top 5 Enrichr terms by adjusted P from GO CC, GO BP and Reactome. Numbers at the bar ends are overlapping gene counts.

The figure went through three renders in the chat. The first draft had a wrong gene count in panel b (3,504, because gene names containing spaces were split) and stray legend dots. The second added a real legend, white label halos and a tighter x-range. The third gave the legend a white background so it no longer crossed the threshold lines. The final version is shown below. The earlier drafts were overwritten and no longer exist.

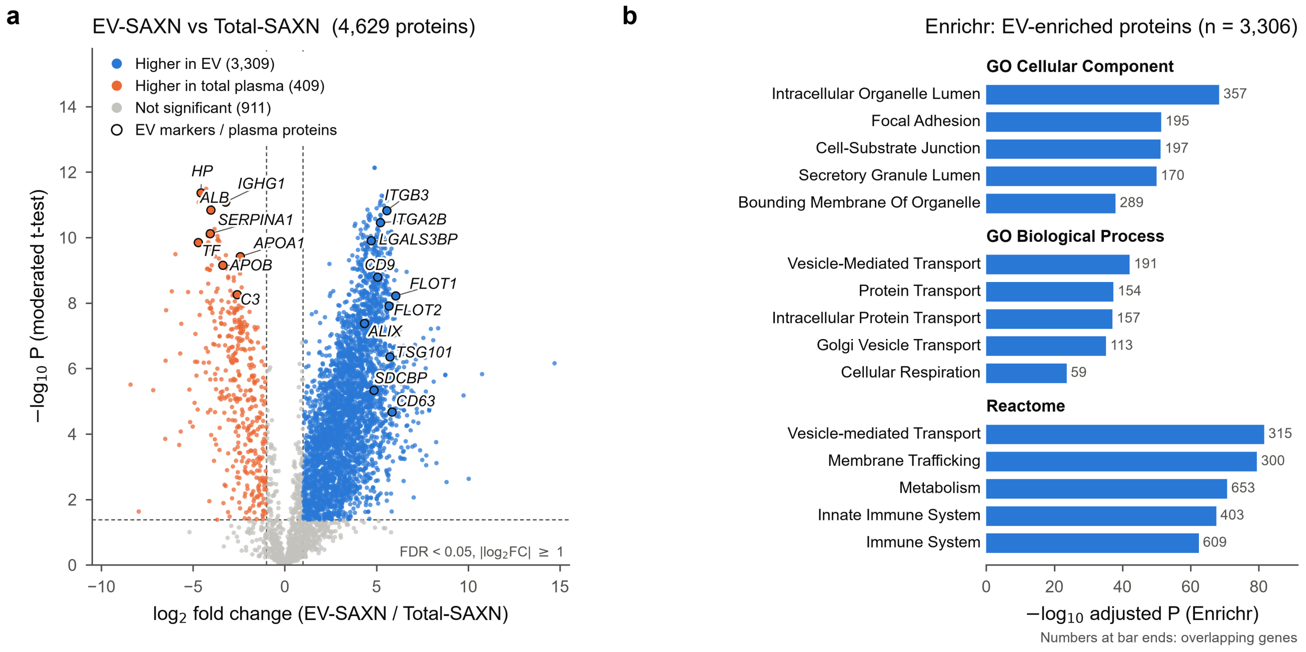

EV-SAXN vs Total-SAXN volcano plot (a) and Enrichr analysis of EV-enriched proteins (b).

#### 8. Caveats raised

- **The fold changes lean toward EV (median log2FC ≈ 2.7).** TIC normalization assumes the two sample types have similar overall composition, and EV and total plasma don’t. In total plasma a few very abundant proteins take up most of the TIC. The ranking is meaningful, but the absolute fold changes and the 3,309 count are inflated by this.
- **The Enrichr input list is very long.** At 3,306 genes, compared against the whole genome with no custom background, the top terms are broad ones such as “Metabolism” and “Immune System”.

Claude asked whether to restrict Enrichr to a stricter list (log2FC ≥ 3). **The user chose to keep it as is.**

### Output files (`differential_analysis/`)

| File | Contents |
| --- | --- |
| `protein_abundance_tic_normalized.csv` | Skyline report export |
| `protein_peptides.csv` | Protein → peptide list, used for peptide counts |
| `ev_vs_total_analysis.py` | Moderated t-test and Enrichr |
| `moderated_ttest_EV_vs_Total.csv` | Full statistical results |
| `ev_only_proteins.csv` | 23 proteins seen only in EV |
| `ev_enriched_genes.txt` | Enrichr input gene list |
| `enrichr_EV_enriched.csv` | All Enrichr results |
| `make_figure.py` | Figure script |
| `EV_vs_Total_volcano_enrichr.png/.pdf/.svg` | Final figure |

To regenerate everything:

```
venv\Scripts\python.exe differential_analysis\ev_vs_total_analysis.py
venv\Scripts\python.exe differential_analysis\make_figure.py
```
