## Supplementary figures and images for "An AI Connector for Skyline Using the Model Context Protocol"

### EV_vs_Total_volcano_enrichr.pdf

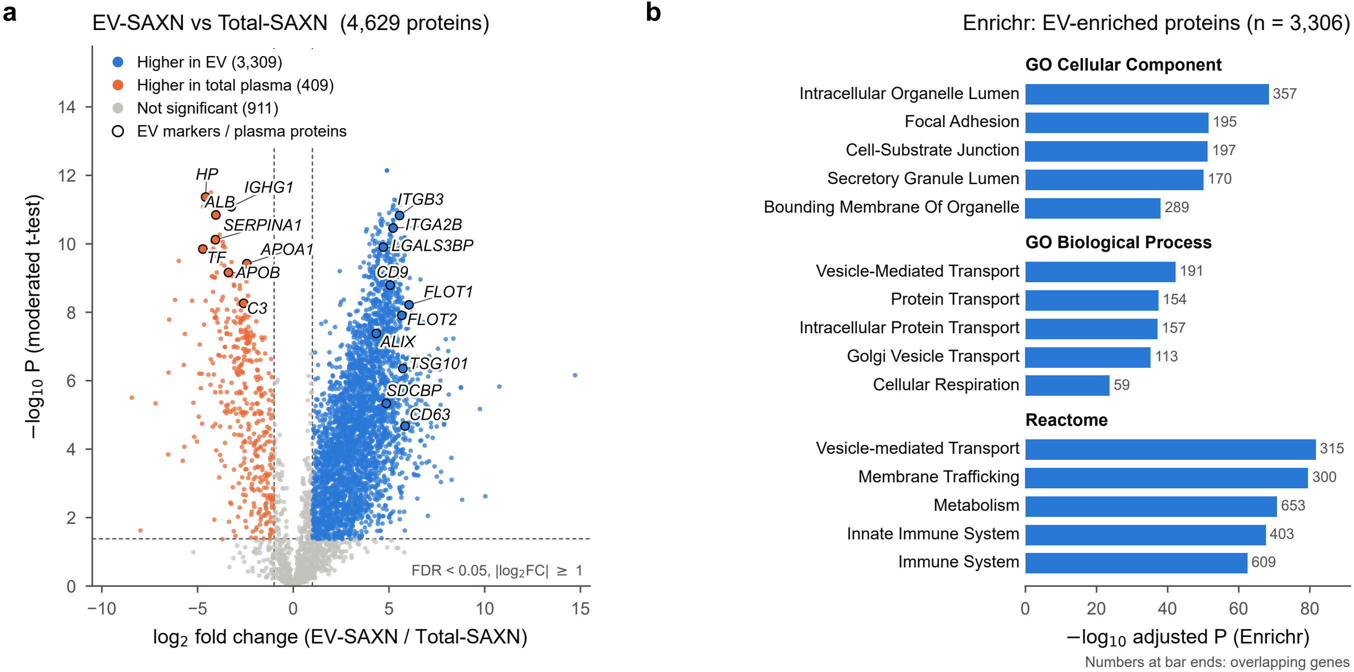

a
EV-SAXN vs Total-SAXN (4,629 proteins)
Higher in EV (3,309)
Higher in total plasma (409)
Not significant (911)
EV markers / plasma proteins
HP
IGHG1
ALB
SERPINA1
TF
APOA1
APOB
C3
ITGB3
ITGA2B
LGALS3BP
CD9
FLOT1
FLOT2
ALIX
TSG101
SDCBP
CD63
FDR < 0.05, $|\log_2 FC| \geq 1$
$-\log_{10}$ P (moderated t-test)
0 2 4 6 8 10 12 14
−10 −5 0 5 10 15
$\log_2$ fold change (EV-SAXN / Total-SAXN)
b
Enrichr: EV-enriched proteins (n = 3,306)
GO Cellular Component
Intracellular Organelle Lumen 357
Focal Adhesion 195
Cell-Substrate Junction 197
Secretory Granule Lumen 170
Bounding Membrane Of Organelle 289
GO Biological Process
Vesicle-Mediated Transport 191
Protein Transport 154
Intracellular Protein Transport 157
Golgi Vesicle Transport 113
Cellular Respiration 59
Reactome
Vesicle-mediated Transport 315
Membrane Trafficking 300
Metabolism 653
Innate Immune System 403
Immune System 609
0 20 40 60 80
$-\log_{10}$ adjusted P (Enrichr)
Numbers at bar ends: overlapping genes

### EV_vs_Total_volcano_enrichr.png

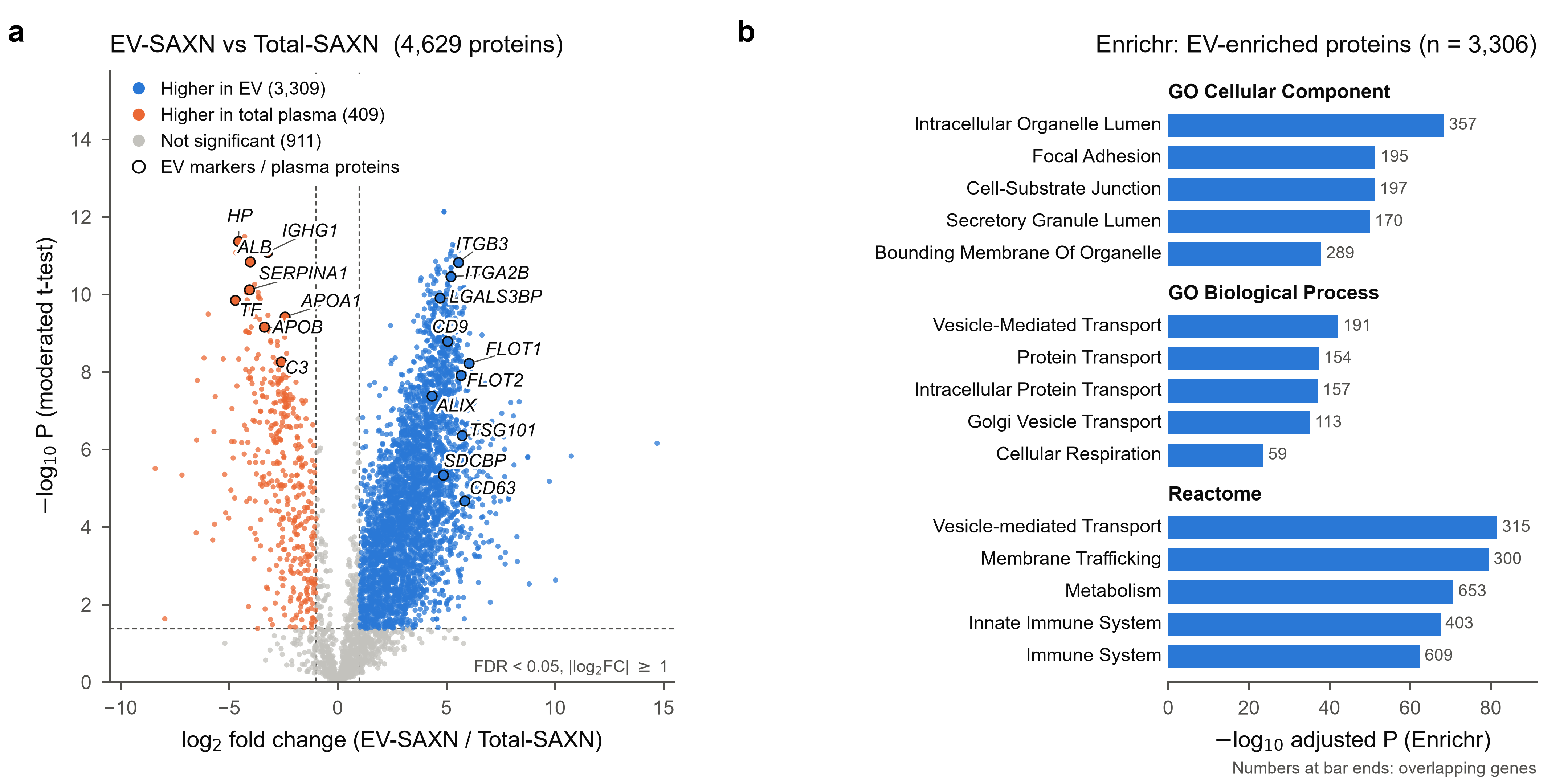
